# Can EEG artifact-rejection thresholds be derived from the data? Identification limits and a forward-model test

**DOI:** 10.64898/2026.12.16.774465

**Authors:** Andreas Savva, George Spanoudis, Andreas Demetriou

**Affiliations:** Department of Psychology, University of Cyprus, Nicosia, Cyprus; American University of Beirut – Mediterraneo, Paphos, Cyprus; Cyprus Academy of Sciences, Letters, and Arts, Nicosia, Cyprus; University of Nicosia, Nicosia, Cyprus

**Keywords:** EEG, ERP, artifact rejection, partial identification, head model, data quality

## Abstract

Almost every EEG analysis discards contaminated data with a cutoff, such as ±100 µV or three standard deviations, and most cutoffs are conventions. We ask whether a cutoff can instead be derived from the recording. Treating a recording as an unlabelled mixture of clean and contaminated segments, we apply the partial-identification bound for contaminated data to rejection rules: a rule’s false-rejection rate is not determined by the recording alone, and a claimed rate can be refuted but, when contamination is common, not confirmed. Three consequences make this usable. Each recording yields a diagnostic, the minimum contaminated share *π*_min_ that a claim requires; the largest artifact recall compatible with a rate certified for every decomposition whose contaminated share *π* is at most an assumed bound *λ* is exactly min{1*, α*(1 − *λ*)*/π*}, so certification and effective cleaning are incompatible when artifacts are common; and an external label such as the EOG turns excess rejection of label-quiet data into a refutation, for the clean data of that stratum, with one premise: the share of artifacts the label cannot see. Identifying the false-rejection rate therefore requires an import: a model of clean EEG, the biophysics of the head, or external information. We tested the biophysical import with a forward-model rule that rejects data no physiologically admissible cortical patch can explain, thresholded for a nominal rate *α* on pure background under a fitted Gaussian model. In about 31,000 simulated datasets it was modestly anti-conservative for background-only data (median 0.063 at nominal 0.05, an approximation error that a bootstrap threshold removed). On real data it failed its pre-specified evaluations. In ERP CORE (120 recordings) it rejected on average 0.116 of the EOG-quiet segments of the 97 recordings that had any, a claim of 0.05 for those segments that survives only if at least 0.069 of them (0.084 pooled over segments) carry artifacts the EOG cannot see; on ERP CORE’s own ICA-corrected epochs it rejected 0.301 [95% CI 0.246, 0.356] of epochs that were EOG-quiet and kept by ERP CORE’s pipeline, an excess not carried by any channel or region, and raised the standardized measurement error of the ERP measures by a factor of 1.28; and at a matched rejection rate it showed no advantage in retaining seizure-onset segments (47 seizures, 14 patients) over amplitude or typicality rankings. These are proxy-based failures of one implementation, not measurements of its false-rejection rate among all clean EEG. A single admissible patch (at most 20 cm^2^ at 1 nAm/mm^2^) can produce at least 305 µV at the scalp, so 75–150 µV thresholds can reject genuine signals from large, synchronously active cortex. We derive reporting practices that follow.

## 1 Introduction

Artifact rejection is among the most consequential and least justified steps of EEG analysis. A typical event-related potential (ERP) study discards every epoch in which any channel exceeds ±100 µV, or 75, or 150 (Luck, 2014); automated pipelines discard epochs whose amplitude, variance or covariance lies more than three standard deviations from the recording’s centre (Barachant et al., 2013; Junghöfer et al., 2000; Nolan et al., 2010), or reconstruct segments whose principal components exceed a multiple of a calibration standard deviation (Chang et al., 2020; Mullen et al., 2015); a data-driven method chooses a peak-to-peak threshold by cross-validation (Jas et al., 2017). Each choice changes which data enter the analysis, and with them the results (Clayson et al., 2021; Kessler et al., 2025; Robbins et al., 2020), the analytic flexibility that motivates EEGManyPipelines (Trübutschek et al., 2024) and multiverse analysis (Steegen et al., 2016). Reporting guidelines ask authors to state their criteria (Keil et al., 2014; Pernet et al., 2020), audits find that criteria vary widely and often go unreported (Šoškić et al., 2022), and recent work argues for minimal preprocessing (Delorme, 2023), finds that correction and rejection rarely improve decoding (Zhang & Luck, 2025), or chooses settings by the standardized measurement error (SME) of the averaged ERP (Luck et al., 2021; Zhang et al., 2024). This paper shows why, under an unrestricted mixture model, no rule can justify its cutoff from the recording alone: the share of clean data a rule rejects is not identified without an import from outside the data, and the most physical import available, a forward model of the head, did not make a data-calibrated rule pass its pre-specified real-data evaluations, before or after ICA correction. It also gives each rule two diagnostics, computable from its own output, that say what a stated false-rejection rate requires.

Related approaches fall into five families, each with its own cutoff. Statistical rejection and automated pipelines threshold a score at a multiple of a robust scale (Barthélemy et al., 2019; Bigdely-Shamlo et al., 2015; Debnath et al., 2020; Delorme et al., 2007; Gabard-Durnam et al., 2018; Hajhassani, Barthélemy et al., 2026; Junghöfer et al., 2000; Nolan et al., 2010; Pedroni et al., 2019), and recent methods select the threshold adaptively from the data (Hajhassani, Aristimunha et al., 2026). Correction by independent component analysis (Jung et al., 2000) moves the cutoff to component classification (Chaumon et al., 2015; Dimigen, 2020; Mognon et al., 2011; Pion-Tonachini et al., 2019; Winkler et al., 2011). Physics-based methods use the leadfield to separate brain from non-brain signals, most directly in MEG (Taulu & Simola, 2006; Uusitalo & Ilmoniemi, 1997) and, for EEG channel noise, in SOUND (Mutanen et al., 2018). Loss-based methods choose the setting that optimises a downstream quantity (Luck et al., 2021; Zhang et al., 2024). And robust statistical models avoid a rejection threshold by downweighting extreme trials in the downstream analysis (Alday & van Paridon, 2021), which moves the import into the weights and the breakdown point, that is, into an assumption about how much of the data is clean (Section 2.3). Each states how its cutoff is chosen (by convention, by a nominal rate, by cross-validation or by a downstream loss), but none of these criteria, without further assumptions, identifies the share of clean data that the rule discards, and not every one of them claims to.

We start from a simple criterion, stated in the vocabulary of the forward problem (Hämäläinen et al., 1993; Mosher et al., 1999): a sample of EEG may be rejected only when no physiologically admissible cortical activity could have produced it. The criterion is attractive because it uses quantities fixed by physics and physiology (head conductivities, cortical geometry, the maximal current dipole moment density of cortex (Murakami & Okada, 2015)) rather than by the data or by habit. If such a rule could be made operational and shown to work on real recordings, it would replace a convention by a derivation.

This paper reports what happened when we tried. We first apply established results on identification in contaminated mixtures (Horowitz & Manski, 1995; Manski, 2003; Tamer, 2010) to artifact rejection, and ask what the data alone can establish about any rule (Section 2, Figure 1). The false-rejection rate of a rule is not identified from an unlabelled recording: a stated rate can be refuted by the data but, once contamination exceeds about twice the stated rate, not confirmed for a rule that removes most artifacts, and a rule whose rate is certified over all decompositions consistent with the data and an assumed bound on contamination cannot remove most artifacts when artifacts are common. Identification requires importing something the recording does not contain: a model of the clean background, the physics of the head, structural restrictions justified from outside the data, or labels from outside the EEG.

**Figure 1:**
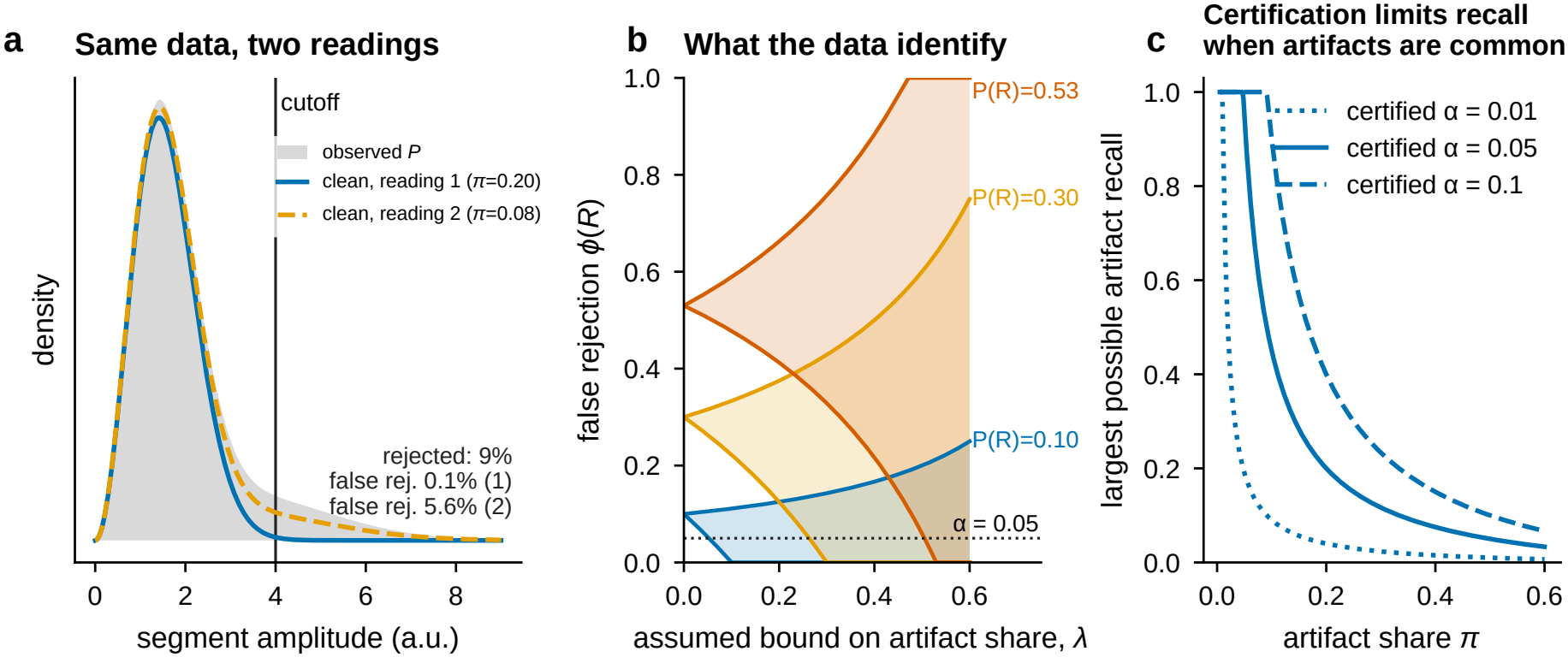
What the data identify. (a) One observed amplitude distribution (grey) is consistent with two readings: narrow clean activity with 20% artifacts (blue), or broader clean activity with 8% artifacts (orange, dashed); the curves show the clean component (1 − *π*)*B*. The same cutoff discards the same share of the recording in both, but its false-rejection rate is 0.1% under one reading and 5.6% under the other. (b) Identified set of the false-rejection rate *B*(*R*) (Theorem 1) for rules that discard 10, 30 and 53% of a recording, against an assumed bound *λ* on the artifact share; the dotted line is a claimed *α* = 0.05. A claim is refuted where the whole band lies above the line. (c) Largest recall a rule can have if its false-rejection rate is certified at *α* (Proposition 1).

We then tested the import that relies least on the recording: a forward model of the head. We built a rejection rule, the event-manifold test, whose score is the distance of a sample from the fields of a discretised set of admissible cortical events and whose threshold is set for a nominal rate *α* on pure background under a fitted Gaussian background model (Section 3). We evaluated it in simulation, about 31,000 datasets across head models, montages and artifact types (E0–E3, E5, E6, E8), and in three real-data tests with external labels: ocular segments labelled by EOG channels in 120 ERP CORE recordings (E4) (Kappenman et al., 2021); the same recordings after ERP CORE’s own ICA correction, with ERP CORE’s own trial rejections as a second reference (E9); and clinician-marked seizure onsets in 47 seizures from 14 patients of the Siena Scalp EEG Database (E7) (Detti, 2020; Detti et al., 2020). E4 and E7, with their outcomes and the results that would count against them, were specified in an internal design document before the analyses were run, after a pilot on the P3 recordings without EOG labels (Supplementary Section S1.1); the document was not externally registered, so readers should treat this as the authors’ statement rather than a verifiable preregistration. E9 was added after E4 and E7 were known, to test whether their outcome was a consequence of analysing uncorrected data; its outcome and decision criterion were written down before its data were downloaded (Supplementary Section S1.9). The identification framing came afterwards, prompted by the real-data results, and E8 is a post hoc demonstration; we say so because it changes how the evidence should be read.

This paper makes four contributions. (1) Theorem 1 is the contaminated-sampling bound of Horowitz and Manski (1995); what is new is what follows from it for rejection rules: a per-recording diagnostic, *π*_min_, that any rule with a nominal false-rejection rate can report (Corollary 2); the exact frontier between certifying a false-rejection rate and removing artifacts (Proposition 1); and a stratum bound (Proposition 4) that turns external labels into refutations with one explicit premise. (2) It states what each possible import does and does not identify (Table 1). (3) It constructs a forward-model rule and reports its failure of proxy-based evaluation criteria on two open datasets, in tests specified in advance and on ICA-corrected epochs against an established pipeline’s own rejections, with an interpretation of why the head model changed almost no decisions (Lemma 1). (4) It gives a constructive lower bound on single-patch scalp amplitudes (at least 305 µV for an individual head and 341 µV for the fsaverage template at default constants) that conventional thresholds fall below. We close with reporting practices for each kind of user (Section 5).

**Table 1:**
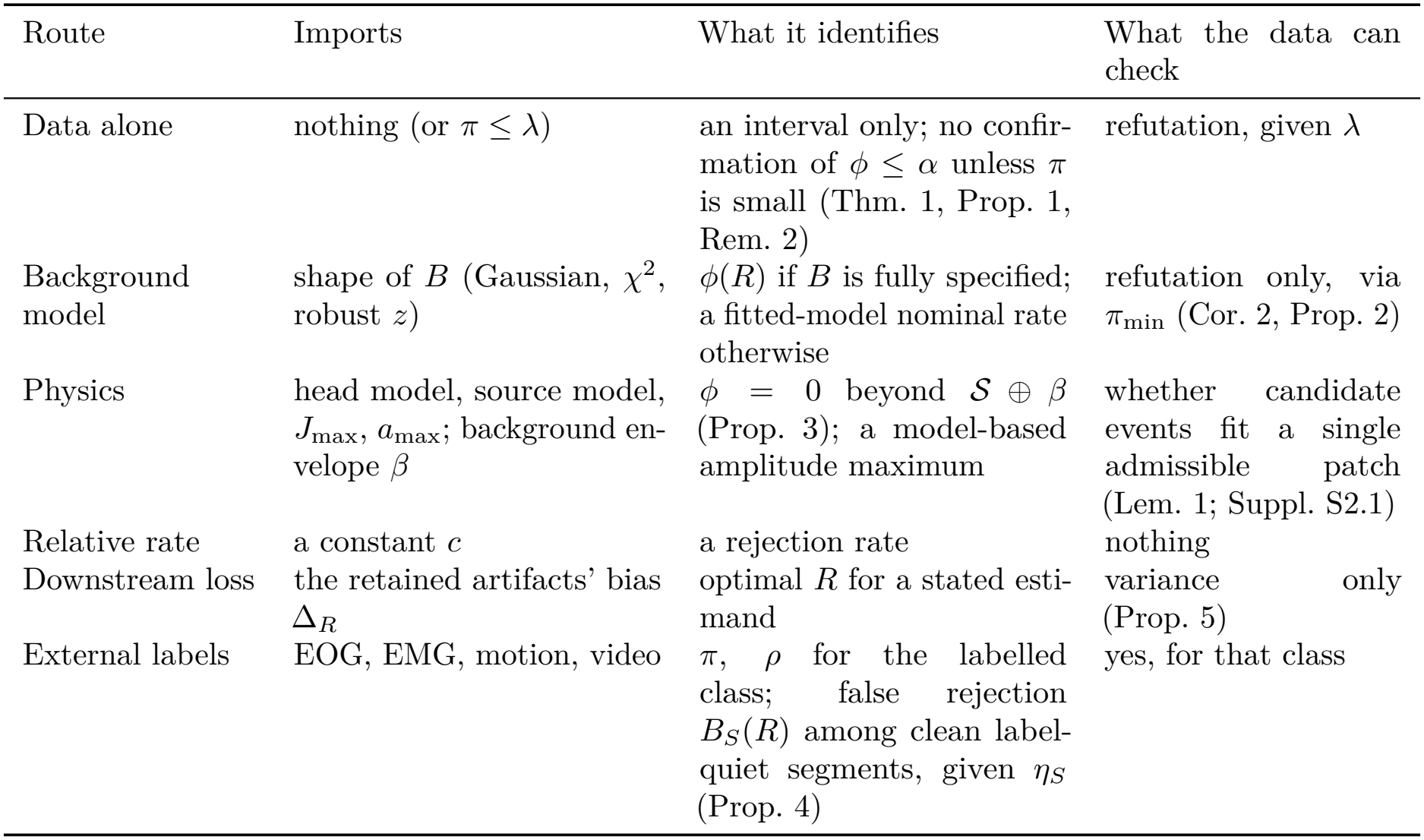
Routes to a cutoff, what each must import, and what the recording can check. *π*_min_ is defined in (4).

## 2 Theory

### 2.1 Set-up

A recording is cut into segments *x* ∈ X = R*^C^*^×^*^T^* (*C* channels, *T* samples). We treat the segments as draws from a distribution *P* on X and write

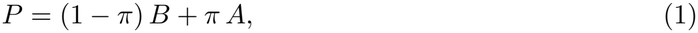

where *B* is the distribution of artifact-free (“clean”) segments, *A* that of contaminated segments and *π* ∈ [0, 1) the share of contaminated segments. A *rejection rule* is a measurable set *R* ⊆ X; segments in *R* are discarded. For a rule that is itself computed from the recording we condition on its realised value, so that *R* is fixed in what follows. The two quantities that every claim about a rule concerns are its false-rejection rate and its recall,

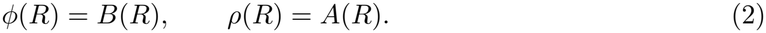

The observed quantity is *P* (*R*), the share of the recording that *R* discards. Throughout, a *segment* is the unit a rule accepts or rejects (a 1-s piece of continuous data or a stimulus-locked epoch) and a *sample* is one time point; the theory applies to any choice of unit. Supplementary Table S12 lists the notation.

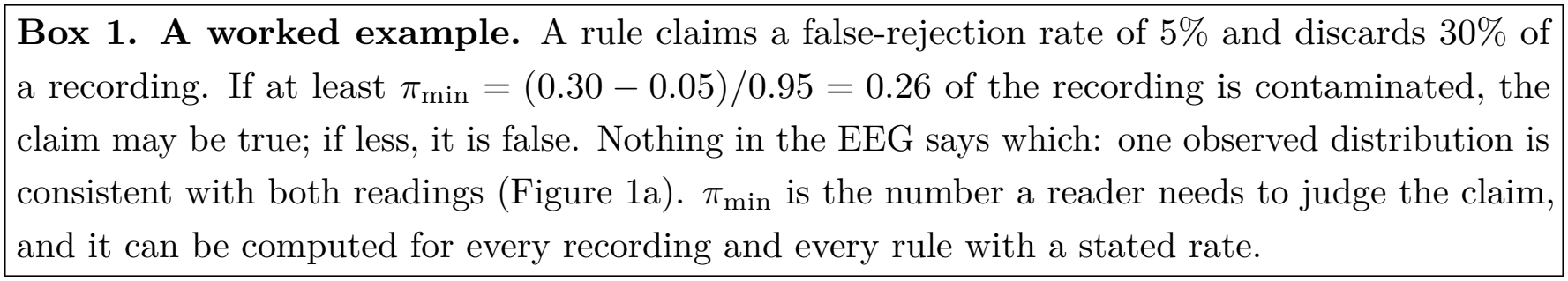

|  |
|---|
| **Box 1. A worked example.** A rule claims a false-rejection rate of 5% and discards 30% of a recording. If at least *π*<sub>min</sub> = (0.30 − 0.05)/0.95 = 0.26 of the recording is contaminated, the claim may be true; if less, it is false. Nothing in the EEG says which: one observed distribution is consistent with both readings (Figure 1a). *π*<sub>min</sub> is the number a reader needs to judge the claim, and it can be computed for every recording and every rule with a stated rate. |

**Definition 1** (Consistent decomposition; identification). A triple (*π, B, A*) of a number *π* ∈ [0, 1) and two probability distributions is *consistent* with *P* if (1) holds. Given a set 𝔐 of admissible triples (the assumptions), the *identified set* of *ϕ*(*R*) is Φ_𝔐_(*R*) = {*B*(*R*) : (*π, B, A*) ∈ 𝔐 consistent with *P* }. A statement about *R*, such as *ϕ*(*R*) ≤ *α*, is *identified* under 𝔐 if it holds for every consistent triple in 𝔐.

We call a cutoff *justified by the data alone* if its defining property (a false-rejection rate, a recall, an optimality claim) is identified under assumptions that *P* itself can verify. The theory below shows that, in the unrestricted mixture class used here, no such assumptions exist for the false-rejection rate of a rule that removes most artifacts when artifacts are common; it then makes precise what each possible import buys. This is an identification limit, not a claim that data-adaptive preprocessing cannot be useful.

### 2.2 The false-rejection rate of a rule is not identified

The weakest assumption one might hope to verify is an upper bound *λ* on the share of contaminated segments, 𝔐_λ_ = {*π* ≤ *λ*}. Even this does not identify *ϕ*(*R*). The following result is the contaminated-sampling bound of Horowitz and Manski (1995), specialised to rejection rules.

### **Theorem 1** (Identified set of the false-rejection rate). *Let p* = *P* (*R*) ∈ (0, 1) *and* 0 *< λ <* 1*. Under 𝔐_λ_ the identified set of ϕ*(*R*) *is*

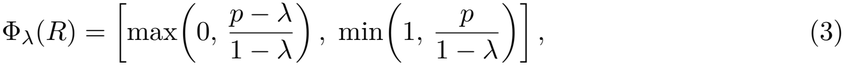

*and the identified set of the recall ρ*(*R*) *is the whole interval* [0, 1]*. Both are sharp: every value is attained by a consistent triple*.

The proof is in Appendix A. The identified set of *ϕ*(*R*) has width min(1*, p/*(1 − *λ*)) − max(0, (*p* − *λ*)*/*(1 − *λ*)), which is positive whenever 0 *< p <* 1 and *λ >* 0. Figure 1b draws it for three values of *p*.

Recall is thus entirely unidentified: without a lower bound on the share of artifacts, the data cannot exclude that a rule rejects none of them, or all.

**Corollary 1** (No assumption-free claim). For a rule that rejects anything at all (0 *< p <* 1*), ϕ*(*R*) *is identified only under λ* = 0*, that is, only by assuming that the recording contains no artifacts, in which case no rule is needed*.

### **Corollary 2** (Refutation without confirmation). *A claim ϕ*(*R*) ≤ *α is refuted by P under 𝔐_λ_ if and only if*

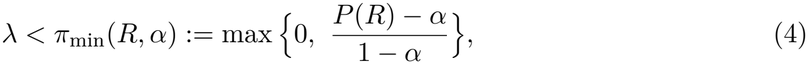

*and it is confirmed (identified) if and only if P* (*R*) ≤ *α*(1 − *λ*).

Corollary 2 turns a familiar observation into a diagnostic (*π*_min_ = 0 when *P* (*R*) ≤ *α*: the data then do not refute the claim for any *λ*). A rule that claims *α* = 0.05 but discards 50% of a recording is consistent with its claim only if at least *π*_min_ = 0.47 of that recording is contaminated. Whether that is plausible is a question about the recording that the EEG alone cannot answer; but *π*_min_ is computable for every recording and every rule, and it states exactly what must be believed for the claim to stand.

*Remark* 1 (Finite recordings and dependence)

None of this requires segments to be independent or identically distributed. Take a recording of *n* segments of which *m* are contaminated, let *P* , *B* and *A* be the empirical distributions of all, clean and contaminated segments, and let *π* = *m/n*. Then (1) holds exactly, *P* (*R*) is the realised share of segments rejected and *ϕ*(*R*) the realised share of clean segments rejected. A rule that rejects *r* segments rejects at least max(0*, r* − *m*) and at most min(*r, n* − *m*) clean ones, and every count in between is produced by some labelling of the segments; divided by *n* − *m*, these are the limits max(0, (*p* − *π*)*/*(1 − *π*)) and min(1*, p/*(1 − *π*)) from which (3) follows by taking *m* ≤ *λn*. Theorem 1, its corollaries and Proposition 1 can therefore be read as statements about the recording at hand, exact up to the granularity 1*/*(*n* − *m*) and free of any sampling model. A sampling model is needed only to carry *P* (*R*) over to other recordings, or to attach a standard error to it.

*Remark* 2 (Shape restrictions)

Restrictions on the shape of *A* narrow the identified set but do not close it. If artifacts score higher than clean segments in the sense of first-order stochastic dominance, then for a threshold rule *R* = {score *> c*} we have *A*(*R*) ≥ *B*(*R*), hence *P* (*R*) ≥ *B*(*R*) and *ϕ*(*R*) ≤ *P* (*R*): the upper end of (3) tightens to *P* (*R*) without any bound on *π*, so a rule that discards no more than *α* of a recording is certified. The lower end is unchanged, so refuting a claim, and confirming one for a rule that discards more than *α*, still requires an assumption on *π*. Mixture-proportion estimators identify *π* under an irreducibility condition (Blanchard et al., 2010; Scott, 2015), which is itself an assumption about the tail of *B*, the ambiguity of Proposition 2 below; positive-unlabelled learning (Elkan & Noto, 2008) and conformal outlier tests (Bates et al., 2023) control error rates given clean labelled data, which is the route of external labels.

**Proposition 1** (Certification limits cleaning). If a rule’s false-rejection rate is certified, ϕ(*R*) ≤ *α for every decomposition in 𝔐_λ_, then in the true decomposition, with* 0 *< π* ≤ *λ,*

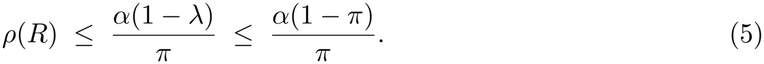

*Proof.* Certification requires *P* (*R*) ≤ *α*(1 − *λ*) (Corollary 2), and *πρ*(*R*) ≤ (1 − *π*)*ϕ*(*R*) + *πρ*(*R*) = *P* (*R*).

The bound is attained, so (5) is the exact frontier between certification and recall: if *α*(1 − *λ*) ≤ *π* and *A* places mass where *B* places none, a rule that rejects a set of *P* -mass *α*(1 − *λ*) lying there is certified, rejects no clean segment and has recall *α*(1 − *λ*)*/π*; if *α*(1 − *λ*) *> π*, the same construction reaches recall 1. The largest certifiable recall is therefore min{1*, α*(1 − *λ*)*/π*}. Certification here means that *ϕ*(*R*) ≤ *α* holds for every decomposition consistent with the data and *π* ≤ *λ*, not merely in the unknown true decomposition. A certified rule must therefore leave most artifacts in the data whenever *π >* 2*α/*(1 + 2*α*) (about 0.09 at *α* = 0.05; Figure 1c), and the claim of a rule that removes more than half of the artifacts cannot be confirmed whenever *π >* 2*α*(1 − *λ*). When artifacts are rare, certification and cleaning can coexist (with *α* = 0.05, *λ* = 0.10 and *P* (*R*) = 0.04 the claim is certified, and a decomposition with *π* = 0.02 and *ρ*(*R*) = 1 is consistent with the data), but only under the assumed bound *λ*, which the recording cannot verify. This is the formal sense in which the false-rejection rate of an effective cutoff cannot be justified by the data alone. Informative external labels, or valid structural restrictions on *B* and *A* (Remark 2), are outside this class.

### 2.3 What a model of the clean background buys

The standard way out is to assume a model 𝔅 for *B*: a Gaussian with a robustly estimated covariance, a *χ*^2^ distribution of whitened energy, a symmetric distribution of robust *z*-scores. A fully specified model of *B* identifies *ϕ*(*R*) by computing it. In practice the model is a family whose parameters are estimated from the contaminated recording, usually by a robust estimator; the estimate selects one member of the family, and the rate it yields is a fitted-model nominal rate, which equals *ϕ*(*R*) only under further assumptions (for example, that the estimator recovers the parameters of *B* at the actual contamination). Statistical cutoffs with a nominal rate work this way (Barachant et al., 2013; Efron, 2004; Nolan et al., 2010). The model is not testable against the alternative that matters.

### **Proposition 2** (Relabelling). If (*π, B, A*) *is consistent with P and* 0 *< η* ≤ *π, then so is* (*π* − *η, B_η_, A*) *with*

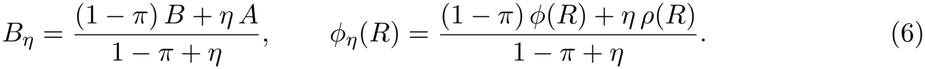

The proof is one line: (1 − *π* + *η*)*B_η_* + (*π* − *η*)*A* = (1 − *π*)*B* + *πA*. Whether a class of rare, large segments is rare clean activity or contamination is therefore never decided by *P* ; a background model decides it by assumption, through the shape of its tails. The data can refute a model (Corollary 2) but cannot single it out among the relabelled family. This is the same obstacle that forces the “zero assumption” in empirical-null estimation (Efron, 2004, 2008) and the conservative bias of prevalence estimators (Storey, 2002); robust covariance estimation (Huber, 1964; Rousseeuw & Van Driessen, 1999), used by most automated rules including ours, assumes in addition that clean segments are the majority.

### 2.4 What physics buys

Physics constrains *B* differently: not through its shape but through its support. Let *L* ∈ R*^C^*^×^*^N^* be the leadfield of a head model with *N* cortical locations and normal orientation, and let the *admissible set* be

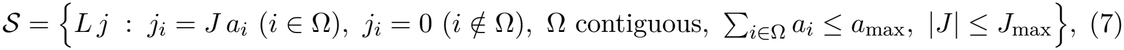

the scalp fields of one patch of cortex of area at most *a*_max_ with uniform normal current density at most *J*_max_ (*a_i_* is the cortical area represented by source *i*). A clean sample is *x_t_* = *s_t_* + *n_t_* with *s_t_* ∈ S and a background *n_t_* (the sum of many small, distributed sources and sensor noise). With a whitening matrix *W* for the background, write *d_W_* (*x_t_,* S) = min*_s_*_∈S_ ∥*W* (*x_t_* − *s*)∥.

**Proposition 3** (Physical rejection region). If every clean segment satisfies max*_t_* ∥*Wn_t_*∥ ≤ *β, then the rule R*_phys_ = {*x* : max*_t_ d_W_* (*x_t_,* S) *> β*} *has ϕ*(*R*_phys_) = 0 *for every B obeying the physics, whatever its shape*.

The proposition is immediate; its value lies in what it leaves. A Gaussian background has no finite envelope *β*, so in practice *β* is a quantile of the background, and the background model returns in a single scalar. The event-manifold test below is a calibrated approximation to *R*_phys_, not *R*_phys_ itself: its null is the distribution of *d_W_* (*n_t_,* S) for pure background, and its dictionary discretises S (trimming the atoms that exceed *a*_max_ changed 0.11% of decisions; Supplementary Table S10), so the guarantee *ϕ* = 0 does not transfer. Its nominal *α* is therefore a background-only rate under the fitted Gaussian model: calibrating *d_W_* (*n_t_,* S) does not control *d_W_* (*s_t_* + *n_t_,* S) for clean samples that contain an admissible event *s_t_*, uniformly over S, and finite dictionaries, active amplitude caps and head-model mismatch separate the two further. A valid conservative threshold exists under stronger assumptions: with known whitening and a clean event exactly in S, *d_W_* (*s_t_* + *n_t_,* S) ≤ ∥*Wn_t_*∥, so a *χ*^2^*_k_* quantile with a union bound over time controls false rejection. The ablation thresholded at *χ*^2^*_k_*_-1_ is not such a bound, and we report it only as an empirically conservative reference variant.

S depends on *J*_max_, *a*_max_ and the head model, which are known as ranges rather than values: measured current dipole moment densities in human neocortex span roughly 0.16–0.77 nAm/mm^2^, with an apparent ceiling of 1–2 nAm/mm^2^ across structures and species (Murakami & Okada, 2015), and scalp-visible discharges involve on the order of 10–20 cm^2^ of cortex (Tao et al., 2005), with scalp amplitude depending on generator area and location (von Ellenrieder et al., 2014). In the noise-free limit, admissibility implies a necessary amplitude condition: a segment whose peak exceeds *M*_phys_ = sup*_s_*_∈S_ ∥*s*∥_∞_ cannot be produced by the model’s admissible events. The converse fails: a segment of smaller amplitude can still lie outside S, so exceeding *M*_phys_ is sufficient for exclusion, not equivalent to it. Only the supremum is a bound, not a median over locations. Failure to fit does not show that a signal is non-cortical, since distributed or simultaneous generators lie outside S; and the bound assumes one patch with uniform normal current, a particular head and reference, and no background on top, so bilateral or widespread synchronous activity (vertex waves, K-complexes, generalised discharges, high-amplitude delta in children) can exceed it. Table 2 gives constructive lower bounds on *M*_phys_.

**Table 2:** Admissible amplitudes under the single-patch model: largest scalp amplitude (µV, average reference, 64 channels) found for a geodesic-disc patch with summed area at most *a*_max_ and uniform normal current density *J* (nAm/mm^2^), over all 7928 source locations of the individual head as disc centres and every disc size up to *a*_max_ (strict area budget). “Max found” is the largest value over this search. The last rows give the same search for the sphere (2700 locations) and the fsaverage template (5124 locations; 64 channels, and 32 channels as used in the Siena comparison). Patches are geodesic discs grown along the cortical surface, so each value is a constructive lower bound on the supremum over all contiguous patches of Proposition 3: the model permits fields at least this large, but no exclusion threshold follows. For contrast, the 95th percentile of the per-location maxima and the median over locations at the full area budget are shown; they are not bounds. Amplitude scales linearly with *J*.

| Statistic | 5 cm<sup>2</sup> | 10 cm<sup>2</sup> | 20 cm<sup>2</sup> | 40 cm<sup>2</sup> |
|---|---|---|---|---|
| max found, J = 0.16 | 17 | 29 | 49 | 76 |
| max found, J = 0.5 | 52 | 91 | 153 | 239 |
| max found, J = 1 | 104 | 182 | 305 | 478 |
| max found, J = 2 | 208 | 364 | 611 | 956 |
| 95th pct. of per-location max., J = 1 | 65 | 112 | 192 | 333 |
| median at full budget, J = 1 | 32 | 56 | 95 | 165 |
| sphere: max found, J = 1 | 129 | 252 | 477 | 851 |
| template: max found, J = 1 | 138 | 235 | 341 | 531 |
| template, 32 ch: max found, J = 1 | 126 | 232 | 339 | 527 |

### 2.5 When physics changes decisions

Consider one whitened sample *z* ∈ R*^k^* (*k* = *C* −1 after average referencing) with energy *E* = ∥*z*∥^2^, and let *f* (*z*) = 1 − *d*(*z,* S*_W_* )^2^*/*∥*z*∥^2^ ∈ [0, 1] be its *explained share*, the fraction of its energy that the best admissible event removes. A typicality rule scores *E*; the corresponding physical rule scores *E* (1 − *f* ).

### **Lemma 1** (Rank equivalence)

*Two rules with scores s*_1_ *and s*_2_ = *g* ◦ *s*_1_ *for a strictly increasing g make identical decisions at every matched rejection rate*.

Physics can therefore change which segments are rejected, at a matched rate, only through variation of 1−*f* among segments of similar energy: admissible events must explain systematically more of the segments one wishes to keep than of those one wishes to reject (epoch scores are maxima over samples, so this is a heuristic, not an exact consequence). How much an admissible set explains of an arbitrary vector is a geometric property of the set. A dense set of smooth cortical topographies explains a substantial part of any vector, including pure noise and artifacts, and the separation that physics can provide shrinks accordingly; Supplementary Section S2.1 gives the chance level of the explained share and measures it (E8).

### 2.6 What external labels buy

External channels (EOG, EMG, accelerometry) and expert annotations act differently from a background model or a head model: they select segments by information the rule does not use. Let *S* be a set of segments chosen by such information alone, for example the segments in which the EOG stays quiet, and let *P_S_*, *B_S_* and *A_S_* be *P* , *B* and *A* restricted to *S*, with *η_S_* the share of contaminated segments in *S*.

**Proposition 4** (Stratum bound). *P_S_* = (1 − *η_S_*) *B_S_* + *η_S_ A_S_*. *If the rule rejects p_S_* = *P_S_*(*R*) *of the segments in S, its false-rejection rate among the clean segments of S satisfies*

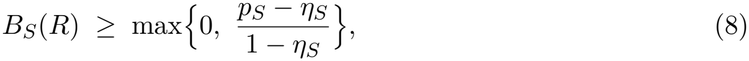

*and the bound is sharp. A claim that the rule rejects at most a share α of the clean segments in S therefore holds only if*

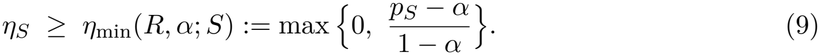

*Proof.* Restricting (1) to *S* gives the decomposition; (8) is the lower end of Theorem 1 applied within *S* with the artifact share known to be *η_S_*. If *η_S_* ≤ *p_S_*, it is attained by placing all contaminated segments of *S* inside *R*; if *η_S_ > p_S_*, by placing all rejected segments of *S* among the contaminated ones and the remaining contaminated mass outside *R*, which gives *B_S_*(*R*) = 0. Solving (*p_S_* − *η_S_*)*/*(1 − *η_S_*) ≤ *α* for *η_S_* gives (9).

The proposition is Theorem 1 again, but it changes what a reader has to believe. On the whole recording, a claim needs *π* ≥ *π*_min_, and *π* is large and unknown. Within *S*, it needs *η_S_* ≥ *η*_min_, a statement about how often artifacts the label cannot see (muscle, movement, electrode events) occur in label-quiet data, which a reader can judge from experience and which further labels can narrow. An excess rejection observed in *S* thereby becomes a refutation, for the clean segments of *S*, with one explicit premise. Three limits remain. First, *B_S_*(*R*) is the false-rejection rate among clean segments in *S*, not *ϕ*(*R*); the two coincide only if, among clean segments, membership of *S* is unrelated to the rule’s decision. Nominal calibration over all clean segments therefore does not imply nominal calibration within *S*: membership of *S* can select a different distribution of neural activity even where no artifact is present, and a label that shares a channel with the rule (FP2 here; Section 5.4) or a stratum defined partly by a decision made on the EEG itself (as in E9, where retention by ERP CORE’s pipeline enters *S*) is exposed to this. Second, the label must be specific for its class: segments it wrongly marks only shrink *S*, but contaminated segments it misses enter *η_S_*. Third, when *S* pools several recordings, *p_S_* and *η_S_* refer to a stated weighting of them (all segments pooled, or each recording weighted equally), and *η*_min_ must be computed and read under the same weighting; because of the truncation at zero, the mean of per-recording values of *η*_min_ is not *η*_min_ of the mean rejection share.

### 2.7 Relative cutoffs and loss-based cutoffs

Two further routes are common. A *relative* cutoff rejects segments whose score exceeds a robust location by *c* robust scales. Standardisation removes changes of location and scale, not of shape, so its rate depends on the contamination share and on how far artifacts lie in the tail: for a binary score with prevalence *p*, standardised by its mean and standard deviation, *z >* 3 rejects all high values when *p <* 0.1 and none when *p >* 0.1. Only a quantile cutoff fixes a fraction, and neither defines a clean-data false-rejection rate without a background model.

A *loss-based* cutoff chooses *R* to minimise the error of a downstream estimate, for instance the mean squared error of an ERP average *θ̂_R_*, the mean of a per-segment measure *Y* over the *n_R_* retained segments, as an estimate of *θ_B_* = E*_B_*[*Y* ]. Let the retained segments contain a share *π*_ret_ = *π*(1 − *ρ*)*/*(1 − *p*) of artifacts, and write *δ_R_* = E*_B_*[*Y* | *R^c^*] − *θ_B_* for the selection bias that rejecting clean segments introduces and Δ*_R_* = E*_A_*[*Y* | *R^c^*] − *θ_B_* for the bias of the retained artifacts. For a fixed rule and retained segments drawn independently given *n_R_*,

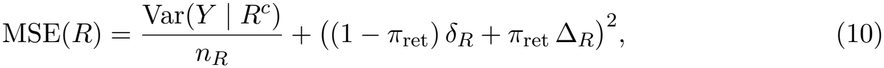

and *δ_R_* = 0 when rejection is independent of the clean signal of interest. With temporally dependent segments the first term is replaced by Var(*θ̂_R_* | *n_R_*), which includes their covariances; for a rule fitted on the same recording, (10) is the identity for the realised rule held fixed (Section 2.2). The argument below concerns only the bias term and does not depend on these choices.

### **Proposition 5** (Loss-based cutoffs)

*The variance term of* (10) *is estimable from the retained segments; the bias term depends on A restricted to the retained set, and on the split of rejected segments into clean and artifact, neither of which is identified (Theorem 1). The MSE-optimal cutoff is therefore not identified from P. A cutoff chosen to minimise the variance term alone, such as one minimising the SME (Luck et al., 2021), ignores the bias term, and so can keep artifacts whose contribution to the squared bias exceeds the variance their removal would add*.

### 2.8 Synthesis

Table 1 collects the routes. Within the unrestricted mixture class, the false-rejection rate of a cutoff that removes most artifacts is identified only relative to an import from outside the recording; the data can refute an import but cannot certify it. The routes are not equivalent, however. A background model fixes a rate whose truth the data can only refute. Physics fixes a bound whose uncertainty is that of physiology and of the source model, and whose usefulness depends on the geometry of admissible fields. External labels (EOG, EMG, accelerometry, video, independently adjudicated annotations) act on the mixture itself, by providing evidence about the latent label for selected classes of artifacts; they provide evidence about contamination only for those classes and only as far as the labels are accurate.

## 3 Methods

### 3.1 Ethics and data

No new data were collected; this is a secondary analysis of two public, de-identified datasets. ERP CORE (Kappenman et al., 2021) is a dataset of 40 healthy young adults recorded with informed consent under the approval of the original investigators’ institutional review board, shared under a Creative Commons Attribution-ShareAlike 4.0 licence; we used the P3, N170 and MMN paradigms. The Siena Scalp EEG Database, version 1.0.0 (Detti, 2020; Detti et al., 2020; Pollard et al., 2026), contains recordings of 14 adults with focal epilepsy; the University of Siena’s ethics committee approved the data in accordance with the Declaration of Helsinki, each patient gave written informed consent covering scientific use, and the data are shared under a

### 3.2 Rules compared

Table 3 lists the rules. Fixed thresholds were applied to maximal absolute amplitude (±75, ±100 µV) and to peak-to-peak amplitude (150 µV). A FASTER-type epoch criterion, a relative cutoff in the tradition of statistical artifact control (Junghöfer et al., 2000), rejects epochs with |*z*| *>* 3 (mean and standard deviation over epochs) on amplitude range, variance or deviation from the channel mean, averaged over channels; this is a simplified score-based comparator modelled on the epoch stage of FASTER (Nolan et al., 2010), not the full published procedure; the Riemannian potato rejects epochs whose covariance lies more than *z* = 3 from the Riemannian mean (Barachant et al., 2013); global autoreject chooses a peak-to-peak threshold by cross-validation (Jas et al., 2017); we called its global function (get_rejection_threshold, version 0.5.2) with default settings. Its threshold search starts from the 0th, 20th, 40th, 60th and 80th percentiles of the segments’ peak-to-peak values and makes at most ten further evaluations, so its rejection shares cluster at multiples of 0.2 (68% of ERP CORE recordings within 0.004 of 0.2, 0.4, 0.6 or 0.8), whether the segments are in temporal or in random order (post hoc; Supplementary Section S1.7). We list it for completeness; the channel-wise form was not tested, and at a matched rate the global form is identical to 150 µV peak-to-peak, which shares its score. Data typicality (“typicality”) is the event-manifold test without the physics: the same whitening, background scale, time-maximum and Euler-characteristic threshold applied to the whitened energy. It is the strongest statistical comparator because it shares every step of the proposed rule except the admissible set; the physics-versus-typicality comparison is therefore the best-controlled comparison in the paper, while the other rules serve as score-based comparators representing common practice.

**Table 3:** Rejection rules. “Route” refers to Table 1.

| Rule | Score | Cutoff (route) |
|---|---|---|
| ±100 µV, ±75 µV | max \|*x*\| over channels and samples | fixed (convention) |
| 150 µV p-p | max peak-to-peak over channels | fixed (convention) |
| Autoreject (global) | max peak-to-peak | cross-validated (data) |
| FASTER-type (sim-plified) | *z* of range, variance, deviation | \|*z*\| > 3 (relative) |
| Riemannian potato | Riemannian distance of covariance | *z* > 3 (relative) |
| Data typicality | max<sub>*t*</sub> whitened energy | *α* under *χ*<sup>2</sup> process (background model) |
| Event-manifold | max<sub>*t*</sub> residual after best admissible event | background-only *α* under calibrated null (physics + background) |

### 3.3 The event-manifold test

Figure 2 summarises the test. Segments are band-passed (0.5–45 Hz, fourth-order Butterworth, zero phase), average-referenced, centred by subtracting the median over segments of each condition (the two stimulus conditions for P3 epochs; a single condition otherwise), and projected onto a *k* = *C* − 1 dimensional basis. A robust background covariance, the Riemannian median of the per-epoch covariances, gives an initial whitening; the scatter is then re-estimated from the 75% of epochs with the smallest median whitened energy, and each component of its eigenbasis is rescaled by its median absolute deviation over all samples, which gives the whitening *W* . The dictionary contains the scalp fields of contiguous cortical patches, grown along the cortical surface graph (shortest-path distance) to target areas of 2, 5, 10 and 20 cm^2^ around every source location, with unit current density, normal orientation and the head model’s source areas; whitened atoms are *w_a_* = *WL***1**_Ω_*_a_ a*. Sources are added until the target area is reached, so each atom exceeds its target by at most one source, and the dictionary is an approximate discretisation of S (the largest 20 cm^2^ atoms of the individual head reach 20.95 cm^2^; Supplementary Methods and Table S10). At each sample the residual

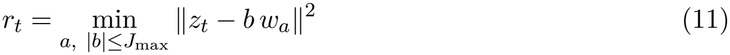

is computed exactly (the inner minimisation is a clipped projection), and the epoch score is max*_t_ r_t_*. Under a Gaussian background, *r_t_* is approximately *cχ_ν_*^2^; *c* and *ν* are obtained by matching the mean and variance of *r_t_* for 3000 simulated whitened noise vectors (Satterthwaite, 1946). The epoch threshold *u* solves

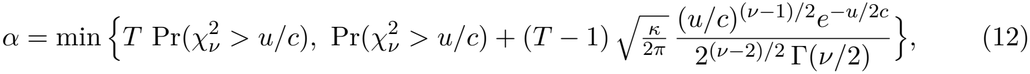

the expected Euler characteristic of the excursion set of a *χ*^2^ process over the epoch (Worsley, 1994; Worsley et al., 1996), the random-field correction familiar from statistical parametric mapping, here applied over the samples of one segment, with the roughness *κ* (variance of the per-sample derivative of the unit-variance whitened components) estimated from the data. A variant with two simultaneous events (*K* = 2), an epoch-adaptive background scale, and a reference variant that uses *χ_k_*_-1_^2^ in place of the fitted null are reported as ablations. The *χ_k_*_-1_^2^ variant is not a proven bound: with capped coefficients the residual can exceed its unrestricted-projection value (as the cap tends to zero it tends to *χ_k_*^2^), and the temporal threshold is approximate; we call it the empirically conservative reference variant because it stayed at or below nominal in the conditions evaluated here (Supplementary Section S1.4). *J*_max_ = 1 nAm/mm^2^ and *a*_max_ = 20 cm^2^ by default (Murakami & Okada, 2015; Tao et al., 2005); both are swept.

**Figure 2:**
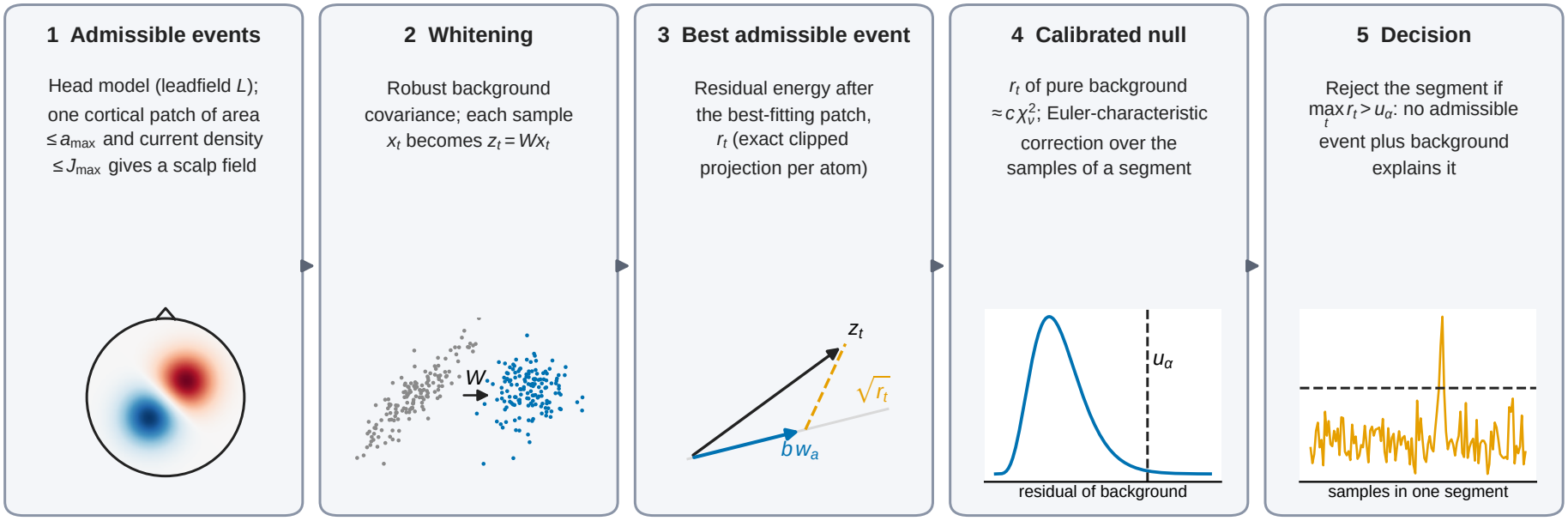
The event-manifold test. (1) A head model and the physiological constants define the admissible events: scalp fields of one cortical patch of area at most *a*_max_ and current density at most *J*_max_, discretised as a dictionary of patches. (2) Each sample is whitened with a robust estimate of the background covariance. (3) The residual energy *r_t_* after the best admissible event is computed exactly for every sample. (4) The null distribution of *r_t_* for pure background is matched by *c χ*_ν_^2^, and an Euler-characteristic correction over the samples of a segment gives the threshold *u_α_* for a stated false-rejection rate *α*. (5) A segment is rejected when its largest residual exceeds *u_α_*. Data typicality is the same procedure without step 3 (it thresholds the whitened energy). Drawings are illustrative.

### 3.4 Head models and simulations

Leadfields were computed for a four-shell spherical head, a sphere with different conductivities, the FreeSurfer fsaverage template (Fischl et al., 1999) and an individual MRI head (MNE “sample”), using MNE-Python (Gramfort et al., 2013). Six simulate→analyse pairs were used, from matched heads to gross mismatch; the main pair is the individual head analysed with the template, the realistic case. Clean epochs contain spatially smooth cortical background (1*/f* spectrum with an alpha peak, 10 µV RMS per channel) plus 2 µV sensor noise; artifacts are blinks, saccades, muscle bursts, electrode pops and drifts; large cortical events are contiguous patches of 3–20 cm^2^ with current densities drawn log-uniformly between 0.1 and 4 nAm/mm^2^, so that events within (*J* ≤ 1) and above (*J >* 1.5) the selected model limit are both present, with a scalp peak of at least 40 µV. Each dataset has its own seed. Supplementary Table S13 lists every simulation and analysis parameter.

**E0** (analytic, noise-free) computes, for each artifact type and for admissible patches, the smallest amplitude at which each criterion rejects them. The physical maximum *M*_phys_ was computed over geodesic-disc patches: for every one of the 7928 source locations of the individual head (2700 for the sphere) as a centre, sources were added in order of surface distance under a strict area budget (summed area ≤ *a*_max_), the peak scalp amplitude (average reference) was evaluated for every admissible prefix, and the maximum over centres and sizes was taken; amplitude scales linearly with *J*. Because only disc-shaped patches are searched, this maximum is a lower bound on the supremum over all contiguous patches in S. **E1** (81 settings × 3 head pairs × 40 datasets) measures clean false rejection across 32/64/128 channels, 250/500/1000 Hz, 0.5/1/2 s epochs and 10/20/30 µV background; **E2** (360 cells × 40) artifact recall and retention of cortical events across the six head pairs, five artifact types, three amplitudes and two rates; **E3** (60 cells × 60) the error of the averaged ERP under random and stimulus-locked blinks; **E5** one setting at a time; **E6** slow amplitude drift and bursty bilateral alpha in the background; and **E8** (post hoc) the explained share *f* at 16–128 electrodes. Supplementary Table S13 lists every setting.

### 3.5 Real recordings

#### E4 (ERP CORE)

For each of 120 recordings (P3, N170, MMN; 40 participants each) data were resampled to 256 Hz, filtered as above, average-referenced over the 30 EEG channels and cut into consecutive 1-s segments covering the whole recording (including breaks between blocks, excluding the first and last 2 s, and without ocular correction), so that the rules see the data in which their cutoffs would have to work. Bipolar EOG derivations labelled segments as ocular (VEOG *>* 100 or HEOG *>* 50 µV peak-to-peak) or EOG-quiet (VEOG *<* 50 and HEOG *<* 25 µV); these values were fixed in the design document, with labels at 75 and 150 µV as a sensitivity analysis (Supplementary Table S21). HEOG is never seen by any rule; VEOG is FP2 minus the infraorbital electrode, so FP2, which every rule sees, enters the vertical label, and the labels are an external import only in part. The design document made the analysis without a bad-channel step primary, because the local-outlier-factor detector (Breunig et al., 2000) flagged a frontal-pole or frontal-lateral channel in 85% of recordings and interpolating such channels can hide ocular artifacts (with the step: Supplementary Table S20). For the P3 paradigm every rule was also applied to stimulus-locked epochs (Supplementary Section S2.2).

#### E9 (ERP CORE after ICA correction; added after E4, specified before analysis)

ERP CORE publishes, for every participant, the continuous data after its own ICA correction of blinks and eye movements, and its stimulus-locked epochs (−200 to 800 ms) with the trials its pipeline rejected, on uncorrected EOG at stimulus onset and on corrected EEG, with thresholds set per participant after visual inspection (Kappenman et al., 2021). We applied every rule, with E4’s settings, to (E9a) 1-s segments of the corrected continuous data, preprocessed as in E4, and (E9b) ERP CORE’s own epochs, cut from the same preprocessed data at the events ERP CORE epoched. Ocular labels used ERP CORE’s uncorrected bipolar EOG with E4’s thresholds (correlation with E4’s FP2 − VEOG_lower ≥ 0.9999 in every recording); the corrected files contain 28 scalp channels. The primary outcome, written down before the data were downloaded, was the event-manifold test’s rejection of epochs that were both EOG-quiet and kept by ERP CORE (mean over participants within each paradigm, averaged over paradigms), with the design’s criterion: at most 2*α* = 0.10 counts as compatible with the nominal rate, above it as a replication of the E4 failure, and an interval containing 0.10 as inconclusive. Secondary outcomes were the same quantity for every rule and for E9a, agreement with ERP CORE’s rejections, and the SME of ERP CORE’s component measures (P3 at Pz, N170 at PO8, MMN at FCz, in ERP CORE’s windows), computed on ERP CORE’s own epochs and reference. Supplementary Section S1.9 gives the pre-specification and the file-handling changes made after a structure check. *E9C (per-channel breakdown; added after E9, specified before analysis).* To ask whether the E9 outcome is carried by particular channels, each rejected epoch’s score (the residual energy at the sample where the residual after the best admissible event is largest) was split exactly into channel terms, ∥*r*∥^2^ = ∑*_c_*(*UW* ^−1^*r*)*_c_* (*UW* ^T^*r*)*_c_* with whitening map *W* and average-reference basis *U* , and the rule, still fitted on all epochs of the recording, was re-run without each channel, without each of four regions fixed in advance (frontopolar; anterior; temporal-lateral; inferior-posterior; channels in Supplementary Table S24) and without the one and three channels with the largest mean share (data-chosen, so not used for the decision). Removing channels changes only *U* and the corresponding columns of the forward model and event dictionary, so the template was sliced, not rebuilt. The pre-specified decision called the failure channel- or region-specific if some removal brought the primary outcome to ≤ 0.10, and a region a contributor if the 95% interval of its paired reduction lay above 0. Each recording’s full-montage run had to reproduce its E9 result exactly (Supplementary Section S1.9).

#### E7 (Siena seizures)

Each of the 47 seizures was analysed in a window from 30 min before onset to 15 min after its end (clipped to the file), resampled to 256 Hz, filtered, average-referenced and cut into 1-s segments, labelled as baseline (*>*2 min before onset or *>*10 min after the end), pre-ictal (60 s before onset), onset (first 10 s), ictal and post-ictal (5 min after the end).

The primary outcome, fixed before analysis, was the share of onset segments rejected when each rule is tuned, per recording, to reject exactly 10% of that recording’s baseline segments, with patients as the unit; the pre-specified hypothesis was that the event-manifold test rejects fewer onset segments than typicality, ±100 µV and autoreject. At a matched rate the “±100 µV” and “150 µV peak-to-peak” comparators are rankings by maximum absolute and by peak-to-peak amplitude, and autoreject coincides with the latter. Secondary analyses, also fixed in advance, restricted segments to those with low 30–45 Hz power, used the pre-ictal minute as a control and excluded patient PN10, whose files carry more EEG labels than its documented montage. Three deviations from the plan (corrected typographical errors in the seizure lists, a corrected pooling of seizures sharing a file, and the clinical rather than the electrical onset in one seizure) are described in Supplementary Methods.

### 3.6 Statistics

Simulation results are means with 95% confidence intervals over datasets. Real-data results use participants (E4, E9) or patients (E7) as the unit, with percentile intervals from 4000 bootstrap resamples; participants contribute up to three recordings each. In E7, paired Wilcoxon signed-rank tests compare each rule with the event-manifold test over patients, and the three comparisons named in the hypothesis are Holm-adjusted; an equivalence analysis (margin ±0.05, 90% interval) is exploratory. EOG-quiet rejection is reported conditional on eligibility (recordings with at least one EOG-quiet segment), with a sensitivity analysis over minimum counts (Supplementary Table S8). Its weighting is stated with every figure: in E4, the mean of recording shares (each eligible recording weighted equally), with the share pooled over segments alongside; in E9, as pre-specified, the mean over participants within each paradigm, averaged over paradigms, with a post hoc count sensitivity (Supplementary Table S23). For the per-recording rejection share, binomial intervals are compared with moving-block bootstrap intervals (Supplementary Table S9). In simulation, false rejection is reported as three estimands: background-only epochs, artifact-free epochs admitted by the model, and all artifact-free epochs (Supplementary Table S2; Supplementary Section S1.10 explains how the archived counts determine each). Agreement between rules is the Jaccard index of their rejected sets.

Several robustness analyses were added after the results were known and are labelled post hoc where they appear: a parametric-bootstrap threshold (Supplementary Tables S14, S17, S18), re-thresholding of the stored real-data scores (Table S15), a stricter definition of quiet segments, EOG-quiet rejection in recordings with few ocular segments, the E7 outcome at other matched rates (Table S16), global autoreject with the segments in random order (Table S18), the strict-dictionary check (Table S10), the E4 diagnostic under other weightings, the E9 outcome restricted by the number of eligible epochs (Table S23), and the per-channel breakdown E9C (Table S24; specified before it was run). Three analyses specified in the design document were added to the reported results late (Supplementary Section S1.1; Tables S19–S21). Every outcome is reported whatever it was, and all tables and figures are produced by scripts from the complete output.

### 3.7 Computation and code

Simulations and real-data analyses ran as single-core array jobs on the High Performance Computing facility of the University of Cyprus (University of Cyprus, 2026) (from the cluster’s accounting records: about 125 core-hours for E0–E7, 80 for rerunning the two-event variant after its correction, 60 for the follow-up runs added later, about 2 for E9 and 14 for E9C, of which 5 were spent on tasks that reached their time limit and were rerun); E8 and the other supplementary checks ran on a workstation. The software (Python 3.12, NumPy 2.5, SciPy 1.18, MNE-Python 1.13 (Gramfort et al., 2013), pyRiemann 0.12, autoreject 0.5.2; exact versions in the repository) implements every rule and experiment, with unit tests for the exactness of the event fits, the calibration of the thresholds, the stated patch areas, the false-rejection estimands and the real-data pipelines. The quantitative results quoted in the main text are inserted by script from the archived result tables; the few values typed by hand, there and in the Supplementary Material, were checked against the same tables.

## 4 Results

### 4.1 Where the imports hold, a principled cutoff is modestly anti-conservative and spares admissible events

Figure 3 shows the world in which the background is Gaussian and the head model is known up to the realistic template error. Across 81 combinations of montage, sampling rate, epoch length and background level, each with three head pairs (243 cells; Supplementary Table S1 and Figure S1), the event-manifold test’s false rejection of clean, background-only datasets had a median of 0.063 (range of cell means 0.042–0.084) at nominal 0.05, and typicality’s 0.049 (0.035–0.072). The event-manifold test is thus modestly anti-conservative in the evaluated simulations: 0.063 at nominal 0.05 is about a quarter above nominal, and individual cell means reached 0.084; this is a measured deviation, not sampling noise around exact calibration.

**Figure 3:**
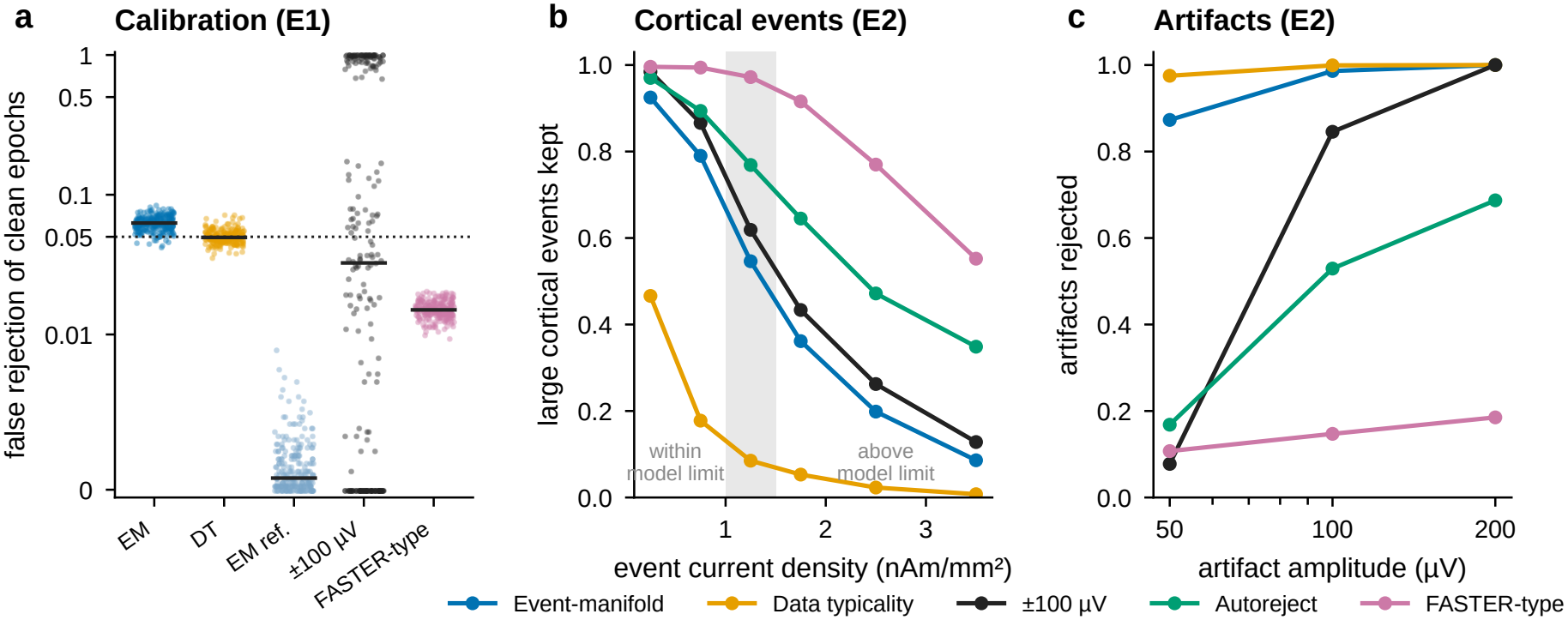
A world in which the assumptions hold. (a) Clean false rejection (E1), one point per simulation cell (81 settings × 3 head pairs, 40 datasets each); bars are medians; nominal 0.05 dotted; EM, event-manifold test; DT, data typicality; EM ref., the empirically conservative reference variant with a *χ_k_*_-1_^2^ threshold (not a proven bound; Methods). (b) Share of large cortical events kept against their current density (E2, individual head analysed with the template); the grey band marks 1 *< J* ≤ 1.5 nAm/mm^2^, events that are neither clearly within (*J* ≤ 1) nor clearly above (*J >* 1.5) the selected model limit. The y-axis of (a) is symmetric-logarithmic with a linear range around 0. Autoreject appears in the shared legend for (b) and (c) only. (c) Artifact recall against artifact amplitude, same rules and colours.

A direct check across nominal levels (60 and 40 independent clean datasets for the spherical and the individual head; Supplementary Figure S3) gave 0.011–0.014 at 0.01, 0.056–0.062 at 0.05 and 0.100–0.114 at 0.10 for the event-manifold test, while typicality, which shares the identical whitening, background scale and Euler-characteristic step, gave 0.049–0.050 at 0.05. The excess is therefore consistent with error in the residual null and its temporal approximation, beyond the pipeline shared with typicality; the comparison does not strictly isolate interactions between the estimated whitening and the residual null (Supplementary Section S1.6 discusses its source; a split-sample empirical threshold did not correct it).

A parametric bootstrap within each dataset, which takes the threshold from Gaussian surrogate recordings with the spectrum of the whitened data (post hoc; Supplementary Section S1.6), removed it: on the 2430 clean E1 datasets it gave a median cell mean of 0.044 (range 0.024–0.067) against 0.062 (range 0.037–0.090) for the analytic threshold, with 23% of cells above 0.05 against 90% (typicality 0.045 (range 0.026–0.071); Supplementary Tables S14 and S17). The excess is thus attributable to the analytic approximation of the threshold, worth one to two percent of it, rather than to the test’s score. Both thresholds keep the Gaussian background model and calibrate pure background only; neither controls the rejection of clean segments that contain admissible events uniformly over S (Section 2.4). The experiments below keep the analytic threshold, as specified.

When artifacts were present, its false rejection of background-only epochs (no artifact and no simulated large event) fell to 0.021 (E2), because the robust background estimate is inflated by contamination: the realised rate depends on the contamination that Theorem 1 says the data cannot pin down. Over all artifact-free epochs, which include large cortical events above the selected model limit that the rule is meant to reject, it rejected 0.105 (typicality 0.154; Supplementary Table S2 separates the estimands). None of these simulation figures is a false-rejection rate for real EEG, whose share of large cortical events is unknown. The ±100 µV rule rejected between 0 and 100% of clean epochs depending on the background level (Figure 3a): a fixed threshold has no fixed meaning even when nothing is wrong with the data.

The physics behaved as Section 2.4 leads one to expect. For the realistic pair (individual head analysed with the template), the event-manifold test kept 0.81 of large cortical events with *J* ≤ 1 nAm/mm^2^ and 0.20 of those with *J >* 1.5, while rejecting 0.95 of artifacts. Because these events were generated within the rule’s own admissibility constants, this retention measures robustness to the mismatch between the simulation and analysis heads, not validity on real large events, which E7 tests (Section 4.6). Typicality rejected artifacts slightly more often (0.99) but kept only 0.24 of possible cortical events: it cannot tell a large brain event from an artifact, and by design it should not. Fixed thresholds kept possible events at rates that depended on the head model (±100 µV: 0.53–0.89 across pairs; Supplementary Figure S2), and ±100 µV rejected 85% of 100 µV artifacts and 8% of 50 µV artifacts (Figure 3b,c). Retention of events above the selected model limit moved with the assumed current-density limit as the model predicts (from 0.165 at *J*_max_ = 0.5 to 0.325 at *J*_max_ = 2; Supplementary Table S3), while the robustness setting of the whitening changed no outcome by more than about 0.07. For the accuracy of the averaged ERP (E3), a fixed ±100 µV threshold was best in most regimes but reached 2.8 times the best attainable error with many stimulus-locked 75 µV blinks, whereas the calibrated rules stayed within 1.08 (event-manifold) and 1.09 (typicality) of the best, because in simulation the imports that calibrate them are approximately true (Supplementary Section S2.2).

### 4.2 Physics fixes a bound, and the bound moves with physiology

In the noise-free analysis (E0, Figure 4a), the event-manifold test could reject muscle bursts from 22 µV, electrode pops from 35, saccades from 60 and blinks from 74 µV (template analysis of an individual head, 64 channels), but slow drifts only from 174 µV, above the 139 µV at which it could reject an admissible 20 cm^2^ patch: drift is the artifact whose topography physics cannot tell from cortex. Typicality could reject a 20 cm^2^ patch at *J* = 1 nAm/mm^2^ from 61 µV, below the amplitude that the same patch produces at that current density at 77% of sampled locations (event-manifold test: 18%). The largest admissible amplitude found over all locations and geodesic-disc patches (a lower bound on the supremum of Proposition 3) was 305 µV at the default constants for the individual head (64 channels; 477 µV for the sphere and 341 µV for the fsaverage template), while the median location produced 95 µV (Figure 4b, Table 2); across current densities of 0.16–2 nAm/mm^2^ and areas of 5–40 cm^2^ the maximum ranged from 17 to 956 µV. These are constructive lower bounds: the model permits cortical fields of at least this size, so conventional thresholds of 75–150 µV can reject admissible cortical signals at favourable locations. The converse does not follow: because the supremum over S is not established, a segment above these values is not thereby shown to be non-cortical.

**Figure 4:**
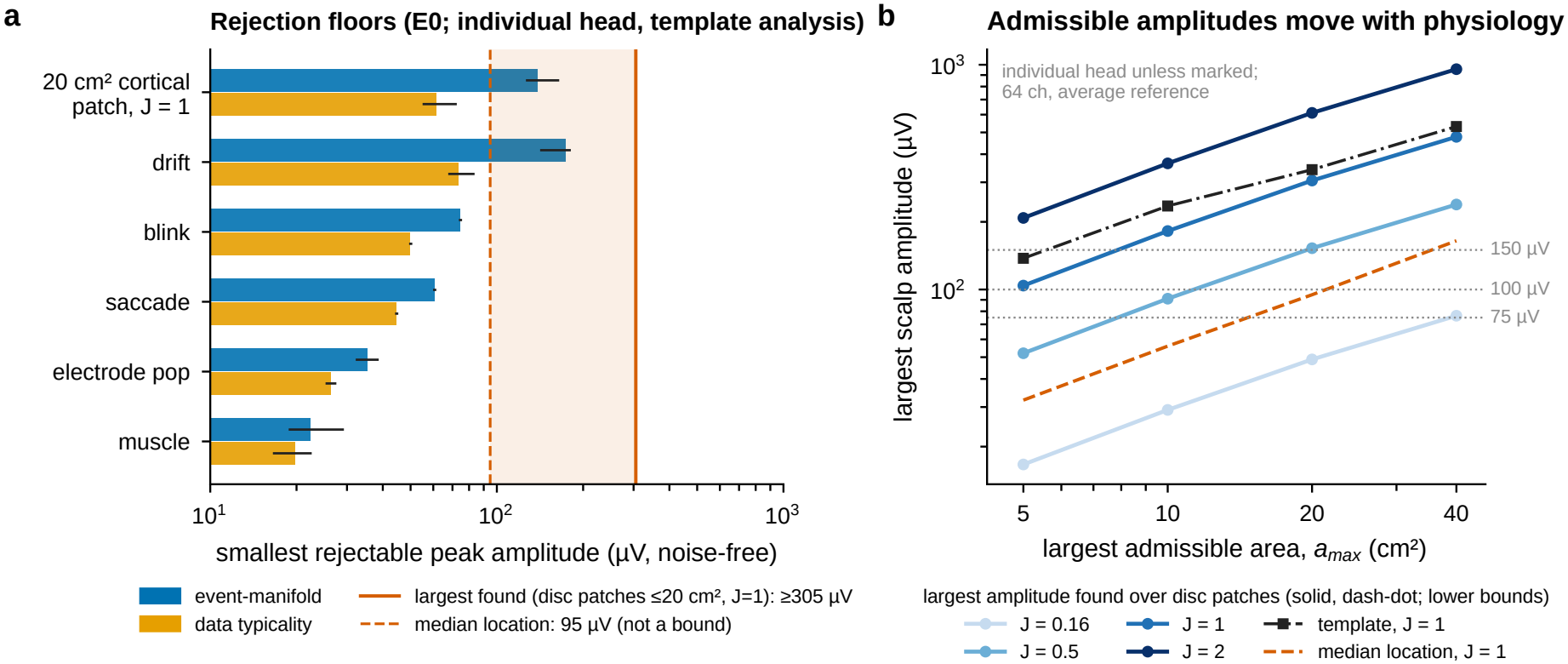
What physics fixes. (a) Smallest rejectable peak amplitude (noise-free; median and interquartile range over locations and topographies) for each artifact type and for a 20 cm^2^ cortical patch at *J* = 1 nAm/mm^2^, under typicality (orange) and the event-manifold test (blue), for the individual head analysed with the template. The red solid line is the largest amplitude found over all geodesic-disc patches of at most 20 cm^2^ at *J* = 1, a constructive lower bound on the largest admissible amplitude, for the individual head analysed with itself; the dashed line is the median location, and the shading between them spans the range of single-patch amplitudes across locations. (b) The largest amplitude found over all locations and geodesic-disc patches (a constructive lower bound on the supremum over all contiguous patches) against the largest admissible area for four current densities (individual head, 64 channels, strict area budget), the same search for the fsaverage template at *J* = 1 (dash-dot), and the median location at *J* = 1 for contrast (dashed); conventional thresholds dotted.

### 4.3 On real recordings the nominal rate is compatible with the data only under heavy contamination, and the data cannot say which

Misspecifying the background in simulation was enough to break the calibration: with slow amplitude drift the event-manifold test’s false rejection of background-only epochs rose from 0.008 to 0.174 at nominal 0.05, and typicality’s from 0.006 to 0.205 (E6, Figure 5a; Supplementary Table S4).

**Figure 5:**
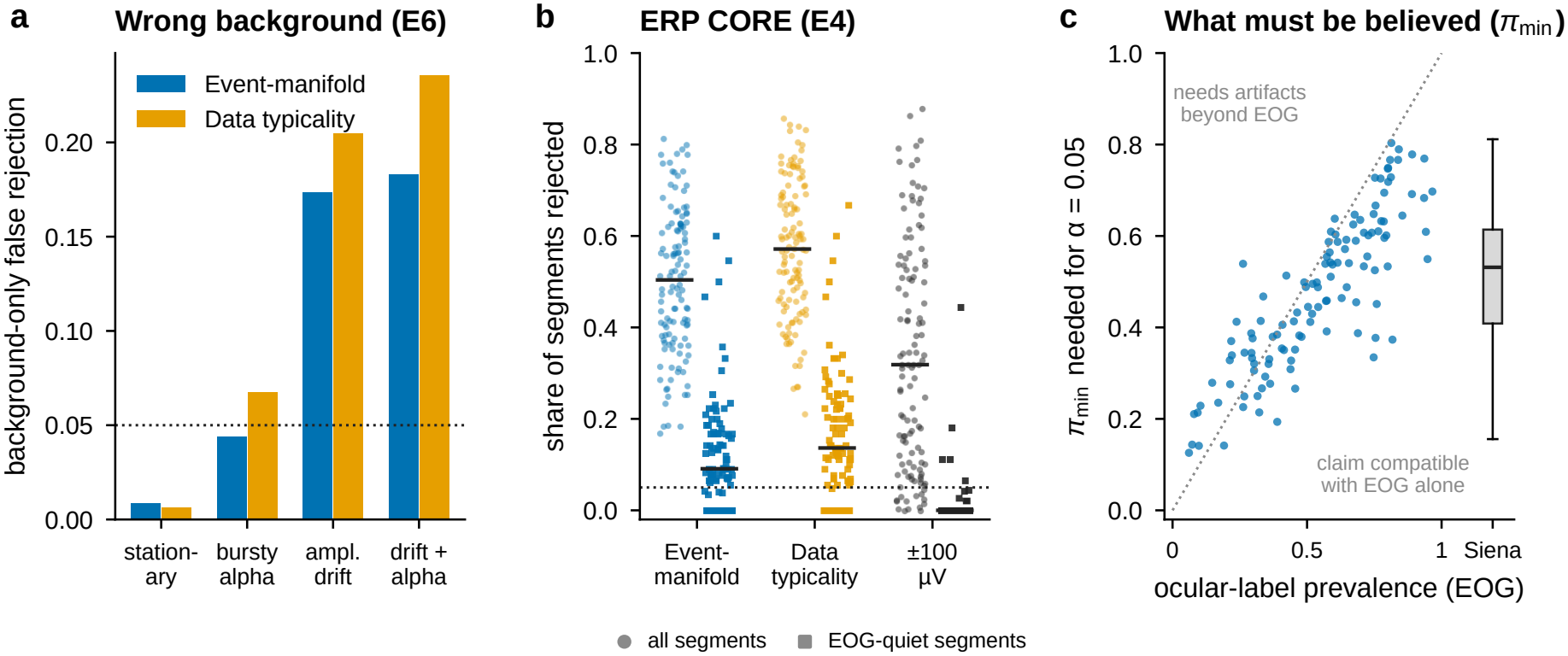
Calibration fails under a misspecified background and cannot be checked on real data without labels. (a) False rejection of background-only epochs (no artifact, no large cortical event) at nominal 0.05 when the simulated background is stationary, has bursty alpha, slow amplitude drift, or both (E6). (b) Share of 1-s segments rejected per ERP CORE recording at each rule’s own cutoff: all segments (circles; 120 recordings) and segments quiet in both EOG channels (squares; the 97 recordings with at least one such segment); bars are medians. (c) The artifact share *π*_min_ that must be assumed for the event-manifold test’s claim *α* = 0.05 to survive (Corollary 2), against the operational ocular-label prevalence (the share of EOG-ocular segments, a lower bound on the artifact share only if the labels are specific), for each ERP CORE recording; below the diagonal the claim is compatible with the EOG alone. The box at the right shows *π*_min_ for the 47 Siena seizure baselines, for which no labels exist (its horizontal position carries no value).

On real recordings the observed rejection was far higher; by Theorem 1 this is not itself a measured false-rejection rate. In ERP CORE the event-manifold test rejected a median 0.50 of all 1-s segments (range 0.17–0.81) and typicality 0.57 (Figure 5b, Table 4). The share of segments labelled ocular by the EOG thresholds had a median of 0.57; if the labels are specific, that share is a lower bound on *π*, and the claim *α* = 0.05 was then compatible with the EOG alone in most recordings: *π*_min_ exceeded the ocular share in 24% of recordings (Figure 5c).

**Table 4:** ERP CORE (E4): share of 1-s segments rejected, mean over 120 recordings (P3, N170, MMN; 40 participants each; no bad-channel step). Ocular: VEOG *>* 100 or HEOG *>* 50 µV peak-to-peak; EOG-quiet: VEOG *<* 50 and HEOG *<* 25 µV. VEOG is FP2 − VEOG_lower, so FP2, which the rules see, enters the vertical label; HEOG and VEOG_lower are never seen by any rule. Event-manifold (adaptive): background scale per epoch from its quietest samples; event-manifold (reference): the empirically conservative reference variant with a *χ_k_*_-1_^2^ threshold, not a proven bound (Methods); physical typicality: typicality under a physically shaped covariance (ablations). **^†^**Global autoreject; its threshold search makes its rejection shares cluster at multiples of 0.2 (Methods); shown for completeness only. All segments and ocular recall: means over the 120 recordings; EOG-quiet rejected: mean over the 97 recordings with at least one EOG-quiet segment (Supplementary Table S8).

| Rule | all segments | ocular recall | EOG-quiet rejected |
|---|---|---|---|
| Event-manifold | 0.501 | 0.763 | 0.116 |
| Event-manifold (adaptive) | 0.526 | 0.746 | 0.249 |
| Event-manifold (K=2) | 0.452 | 0.694 | 0.102 |
| Event-manifold (reference) | 0.354 | 0.592 | 0.048 |
| Data typicality | 0.571 | 0.844 | 0.158 |
| Physical typicality | 0.967 | 0.995 | 0.905 |
| ±100 µV | 0.335 | 0.541 | 0.011 |
| ±75 µV | 0.415 | 0.685 | 0.029 |
| 150 µV p-p | 0.312 | 0.487 | 0.014 |
| Autoreject<sup>†</sup> | 0.430 | 0.693 | 0.045 |
| FASTER-type | 0.027 | 0.063 | 0.004 |
| Riemannian potato | 0.042 | 0.101 | 0.012 |

The only near-clean segments, those quiet in both EOG derivations, were rare (a median of 12 per recording, 2.3% of segments); 97 of the 120 recordings contributed at least one. Conditional on this eligibility, the event-manifold test rejected 0.116 of EOG-quiet segments on average (pooled over segments 0.130) and typicality 0.158 (±100 µV: 0.011), against a nominal 0.05; restricted to recordings with at least 5, 10 and 20 EOG-quiet segments the event-manifold figure was 0.129, 0.132 and 0.117 (Supplementary Tables S7 and S8). EOG-quiet segments are a small, selected proxy for clean data, not artifact-free by construction, so this is proxy evidence against nominal calibration rather than a measurement of the population false-rejection rate. Proposition 4 states what the proxy evidence needs, and the answer depends on how the recordings are weighted. The mean of 0.116 describes the distribution that draws an eligible recording at random and then an EOG-quiet segment within it; for that distribution, the claim *α* = 0.05 for the clean EOG-quiet segments survives only if at least *η*_min_ = 0.069 of the segments carry artifacts the EOG does not register (typicality: 0.114). For the EOG-quiet segments pooled over recordings (rejection 0.130) the requirement is 0.084 (typicality 0.129), and the mean of the per-recording requirements, each truncated at zero, is 0.085; per recording, *η*_min_ had a median of 0.043 and exceeded 0.10 in 31% of the 97 recordings, and for the recording-weighted mean it was still 0.050 after segments with high 30–45 Hz power were also excluded (below). The proxy-based refutation therefore rests on one premise a reader can judge, how often EOG-quiet segments hide artifacts the EOG cannot see (fewer than about one in fifteen to one in twelve, depending on the weighting), and it concerns the clean EOG-quiet segments, not all clean segments (Section 2.6). *η*_min_ is a necessary compatibility condition, not an estimate of contamination, and these values are point-estimate thresholds, not confidence-qualified refutations.

Excess rejection of EOG-quiet segments was not confined to heavily contaminated recordings, where the robust background estimate’s assumption that clean segments are the majority is least plausible: in the 48 recordings in which fewer than half of the segments were labelled ocular, the event-manifold test rejected 0.123 [0.096, 0.151] of EOG-quiet segments, and in the 14 recordings below one quarter 0.149 [0.092, 0.210] (post hoc; mean [95% CI over participants]); its rank correlation with the ocular share was negative (Spearman *ρ* = −0.31; Supplementary Figure S4). Three checks bear on this proxy. First, the approximation error of the analytic threshold cannot account for it: the threshold had to be raised by a quarter before EOG-quiet rejection reached nominal (0.052 at 1.25 times the threshold), at which point the test still rejected 0.37 of all segments (Supplementary Table S15), and the bootstrap threshold, applied to the recordings themselves, was a median 1.012 times the analytic one and left EOG-quiet rejection at 0.109 [0.086, 0.133] (post hoc; Supplementary Table S18). Second, EOG-quiet segments can contain muscle activity; requiring in addition that 30–45 Hz power be at or below the recording’s median left a rejection of 0.097 [0.073, 0.124] (typicality 0.134 [0.103, 0.166]), still about twice nominal. Third, the result did not depend on the two analysis choices fixed in advance: with the bad-channel step the event-manifold test rejected 0.133 of EOG-quiet segments (Supplementary Table S20), and with the EOG labels at 75 or 150 µV between 0.116 and 0.157 (Supplementary Table S21).

The decision rule fixed in advance named a variant calibrated only if it rejected at most 2*α* of EOG-quiet segments, averaged over the three paradigms, and at most 2*α* of background-only epochs under the stationary and the drifting backgrounds of E6 for the main head pair. No variant met both conditions (Supplementary Table S19): the reported variant rejected 0.116 [0.092, 0.140] of EOG-quiet segments (mean [95% CI], an interval that includes the 2*α* line) and 0.181 under drift; the epoch-adaptive variant rejected 0.249 of EOG-quiet segments; the two-event variant 0.102 (0.098 with the bad-channel step) and 0.154 under drift. By the design’s fallback, *α* is read as the nominal rate under a Gaussian background. Only the empirically conservative reference variant stayed near nominal (0.03–0.06 across paradigms), at an ocular recall of 0.57–0.62 (Table 4).

In the Siena recordings the rule rejected a median 0.55 of baseline segments (range 0.20–0.82). By Corollary 2, the claim *α* = 0.05 survives only if at least a median 0.53 of baseline segments in these clinical recordings are contaminated; the recording itself cannot tell, and no EOG labels were available to break the mixture. These shares carry sampling uncertainty that a binomial interval understates: moving-block bootstrap intervals were 1.3–1.5 times the binomial width in ERP CORE and 2.2–3.2 times in the Siena baselines, yet every recording’s lower limit still exceeded 0.05 (Supplementary Table S9). As Theorem 1 implies, the data refute the conjunction “Gaussian background and few artifacts” but cannot say which half is false.

### 4.4 After ICA correction, and on ERP epochs, the excess rejection of EOG-quiet data persists

E4 used uncorrected continuous data, which is not how ERP studies reject. In E9 the same rules were applied to ERP CORE’s own ICA-corrected data, and on its stimulus-locked epochs the reference was ERP CORE’s own artifact rejection, which removed 0.076 of epochs on average (Table 5, Figure 6). The pre-specified outcome was negative for the rule. On epochs that were EOG-quiet and kept by ERP CORE, the event-manifold test rejected 0.301 [95% CI 0.246, 0.356] (P3 0.274, N170 0.324, MMN 0.305; 2,437 epochs from 89 recordings of 37 participants), above the 2*α* criterion: the E4 failure replicates on corrected epochs, at a higher rate than on uncorrected segments. Pooled over epochs the rejection was 0.323. Under the pre-specified weighting, a claim of 0.05 for the clean epochs of this stratum survives only if at least 0.264 of them carry artifacts that neither the EOG nor ERP CORE’s pipeline flagged; because ERP CORE’s retention decision used the corrected EEG, the clean epochs of this stratum need not represent clean epochs in general (Section 2.6). The primary estimate rests on 89 of the 120 recordings, and P3 recordings contributed few such epochs. Restricting it, post hoc, to recordings with at least 5, 10 or 20 eligible epochs gave 0.336 [0.288, 0.385], 0.336 [0.288, 0.379] and 0.319 [0.274, 0.366] (70, 50 and 35 recordings, of which 18, 9 and 5 P3; Supplementary Table S23): every interval lay above 0.10, so the result is not driven by recordings with very few eligible epochs, although the restricted samples are increasingly selected. On 1-s segments of the corrected continuous data it rejected 0.125 [0.100, 0.152] of EOG-quiet segments, about as in E4, while its median rejection of all segments fell from 0.50 to 0.26: ICA correction removed much of what the rule rejected, but not its excess rejection of quiet data. Typicality behaved the same way (0.333 of quiet, kept epochs). The rules applied to ERP CORE’s published epoch data, with their own filter and reference, rejected more still (Supplementary Table S22).

**Figure 6:**
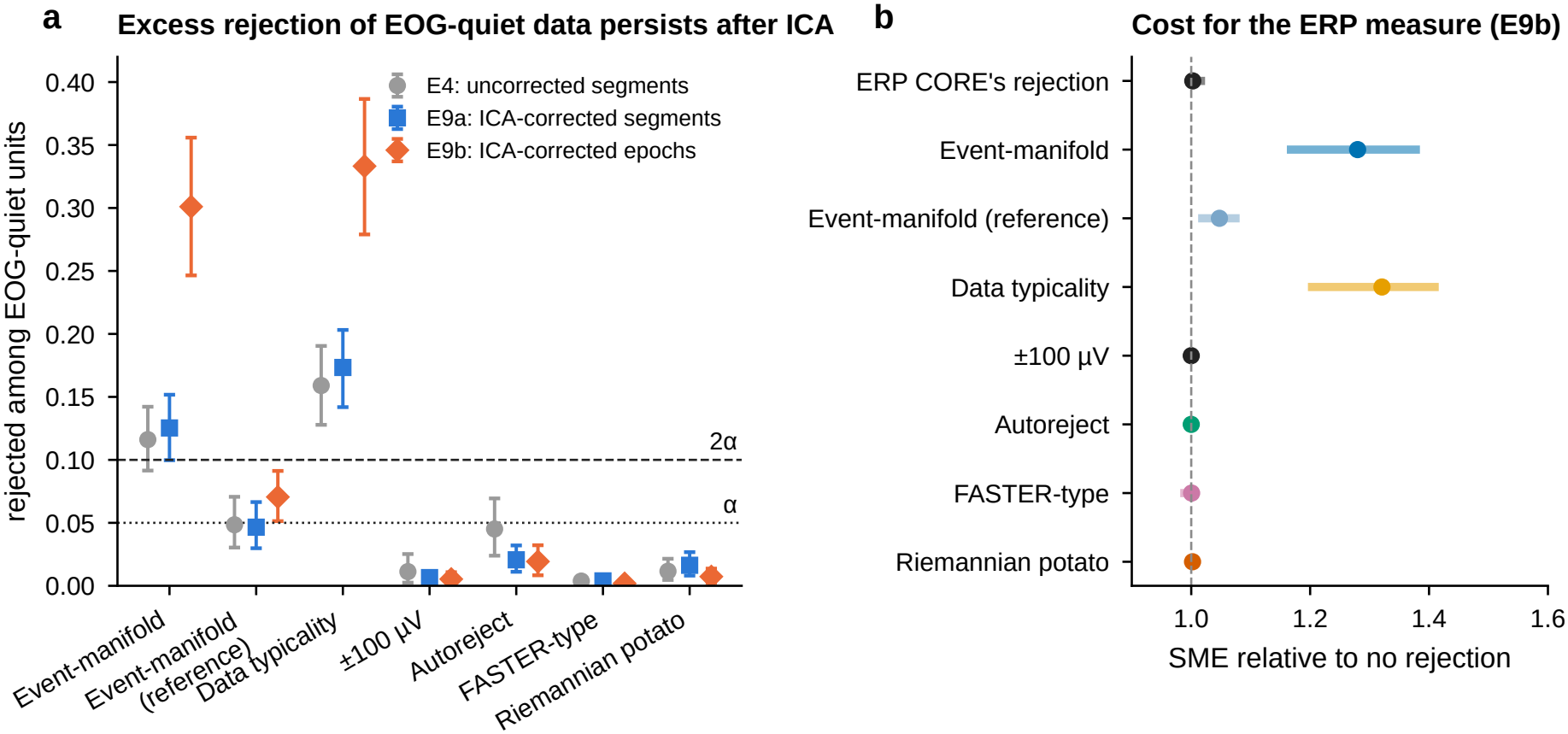
ICA correction does not bring the rejection of EOG-quiet data to the nominal rate (E9). (a) Share of EOG-quiet units rejected at each rule’s own cutoff, mean of the three paradigm means with 95% intervals from resampling participants: E4, 1-s segments of the uncorrected recordings (grey); E9a, 1-s segments after ERP CORE’s ICA correction (blue); E9b, ERP CORE’s stimulus-locked epochs after correction, counting only epochs that ERP CORE’s own pipeline kept (orange; the primary outcome for the event-manifold test). Dotted, *α* = 0.05; dashed, the pre-specified criterion 2*α*. (b) SME of ERP CORE’s component measure (P3 at Pz, N170 at PO8, MMN at FCz) with each rule’s rejections relative to no rejection, on ERP CORE’s epochs; median and interquartile range over the 120 recordings.

**Table 5:** ICA-corrected ERP CORE (E9; added after E4, specified before analysis). Data corrected by ERP CORE’s own ICA; rules and EOG labels as in E4 (Table 4), with the labels from ERP CORE’s uncorrected bipolar EOG. *Segments* (E9a): 1-s segments of the corrected continuous data. *Epochs* (E9b): ERP CORE’s own stimulus-locked epochs (−200 to 800 ms); *quiet, kept*: EOG-quiet epochs that ERP CORE’s pipeline also kept (the primary outcome is this column for the event-manifold test); *ERP CORE recall*: share of the epochs ERP CORE rejected that the rule also rejects; *SME ratio*: SME of ERP CORE’s component measure (P3 at Pz, N170 at PO8, MMN at FCz) with the rule’s rejections, relative to no rejection, median over the 120 recordings (ERP CORE’s own rejection: 1.003). All and recall: means over the 120 recordings; EOG-quiet columns: mean over participants within each paradigm, averaged over the three paradigms. **^†^**See Table 4.

|  | Segments (E9a) |  | Epochs (E9b) |  |  |  |
| Rule | all | EOG-quiet | all | quiet, kept | ERP CORE recall | SME ratio |
|---|---|---|---|---|---|---|
| Event-manifold | 0.273 | 0.125 | 0.450 | 0.301 | 0.888 | 1.280 |
| Event-manifold (adaptive) | 0.301 | 0.240 | 0.853 | 0.828 | 0.909 | 2.564 |
| Event-manifold (reference) | 0.134 | 0.047 | 0.152 | 0.071 | 0.709 | 1.047 |
| Data typicality | 0.350 | 0.173 | 0.499 | 0.333 | 0.918 | 1.321 |
| Physical typicality | 0.930 | 0.841 | 0.965 | 0.913 | 0.998 | 2.667 |
| ±100 µV | 0.035 | 0.007 | 0.027 | 0.005 | 0.195 | 1.000 |
| ±75 µV | 0.064 | 0.019 | 0.057 | 0.027 | 0.333 | 1.000 |
| 150 µV p-p | 0.044 | 0.009 | 0.029 | 0.005 | 0.187 | 1.000 |
| Autoreject<sup>†</sup> | 0.077 | 0.021 | 0.049 | 0.019 | 0.264 | 1.000 |
| FASTER-type | 0.029 | 0.004 | 0.025 | 0.002 | 0.291 | 1.001 |
| Riemannian potato | 0.060 | 0.016 | 0.034 | 0.007 | 0.415 | 1.002 |

The cost was visible in the ERP measures. The event-manifold test rejected a mean of 0.450 of all epochs: it caught 0.888 of the epochs ERP CORE rejected, but rejected about six times as many epochs in all, so the two rejected sets agreed poorly (Jaccard index 0.13); it raised the SME of ERP CORE’s component measures by a factor of 1.28 (median over recordings; 1.26–1.29 across paradigms) and typicality by 1.32, whereas ERP CORE’s own rejection (1.003), the fixed thresholds and the relative cutoffs left it essentially unchanged. The SME measures precision: the increase is an increase in estimated measurement error, not by itself evidence of a larger mean squared error or bias (Proposition 5). On the corrected epochs, ±100 µV rejected 0.027 of epochs and 0.005 of quiet, kept ones. The reference variant with a *χ_k_*_-1_^2^ threshold stayed within the criterion (0.071; upper limit 0.091), but rejected 0.152 of all epochs and only 0.20 of ocular ones: it traded lower rejection for lower ocular recall, an empirical sensitivity–specificity trade-off. This observation does not itself satisfy the premise of Proposition 1, which requires false-rejection control for every decomposition consistent with the data, and the reference variant is not a proven bound (Methods).

The failure was not carried by particular channels (E9C, Supplementary Table S24). Every recording’s full-montage run reproduced its E9 result exactly (120 of 120). Removing any single channel left the primary outcome between 0.273 and 0.307 (lowest 95% limit 0.225), and removing a pre-specified region left it between 0.234 and 0.323; by the pre-specified rule the failure is not channel-specific. Removing the frontopolar channels did not lower it (0.323 [0.273, 0.371]; paired reduction −0.021 [−0.041, −0.002], that is, a slight increase), and these channels carried 0.06 of the score of rejected EOG-quiet, ERP CORE-kept epochs, about their share of channels (0.07); removing the wider anterior region left 0.265 [0.222, 0.308] (paired reduction 0.036 [−0.002, 0.077], an interval that includes zero). Residual ocular activity at the front of the head that the EOG did not register therefore does not account for the excess. The only region whose removal lowered the outcome was the inferior-posterior one (by 0.067 [0.039, 0.100], to 0.234), which carried 0.21 of the score against an expected 0.18: a modest posterior contribution, consistent in location with occipital alpha or neck-muscle activity, which this analysis cannot distinguish, in a failure that is otherwise spread over the montage. Removing the three channels chosen from each recording’s own data, a choice biased towards reduction, still left 0.239 [0.199, 0.277]. Within a rejected epoch the misfit was nonetheless concentrated: the three largest channel terms held more than half of the score in 0.76 of the 788 rejected EOG-quiet, ERP CORE-kept epochs, yet across epochs no channel or region carried the failure.

### 4.5 Absolute cutoffs change meaning across recordings; relative cutoffs gave stable rates

Across recordings, the share discarded by fixed thresholds varied almost over the whole possible range on these uncorrected data without a bad-channel step: ±100 µV discarded 0.00–0.88 of segments in ERP CORE (interquartile range 0.10–0.54) and 0.03–1.00 of baseline segments in Siena (Figure 7). In ERP CORE much of this spread came from the frontal-pole channels: with the bad-channel step, which interpolated FP1 in 100 and FP2 in 98 of the 120 recordings, ±100 µV discarded a median of 0.02 (interquartile range 0.01–0.06, maximum 0.60), while the event-manifold test still discarded a median of 0.45 (Supplementary Table S20). Relative cutoffs did the opposite: the FASTER-type criterion discarded 0.008–0.048 in every ERP CORE recording and the potato a median of 0.041, regardless of how contaminated the recording was by its EOG channels. In ERP CORE the FASTER-type criterion caught 0.06 of ocular segments. After ICA correction the spread shrank: ±100 µV rejected a mean of 0.027 of ERP CORE’s epochs (Table 5). The first behaviour gives a threshold different meanings in different recordings. The second is an empirical property of these implementations on these recordings, not a guarantee: a relative cutoff’s rate depends on the shape of the score distribution, including the contamination share (Section 2). Neither is a derivation.

**Figure 7:**
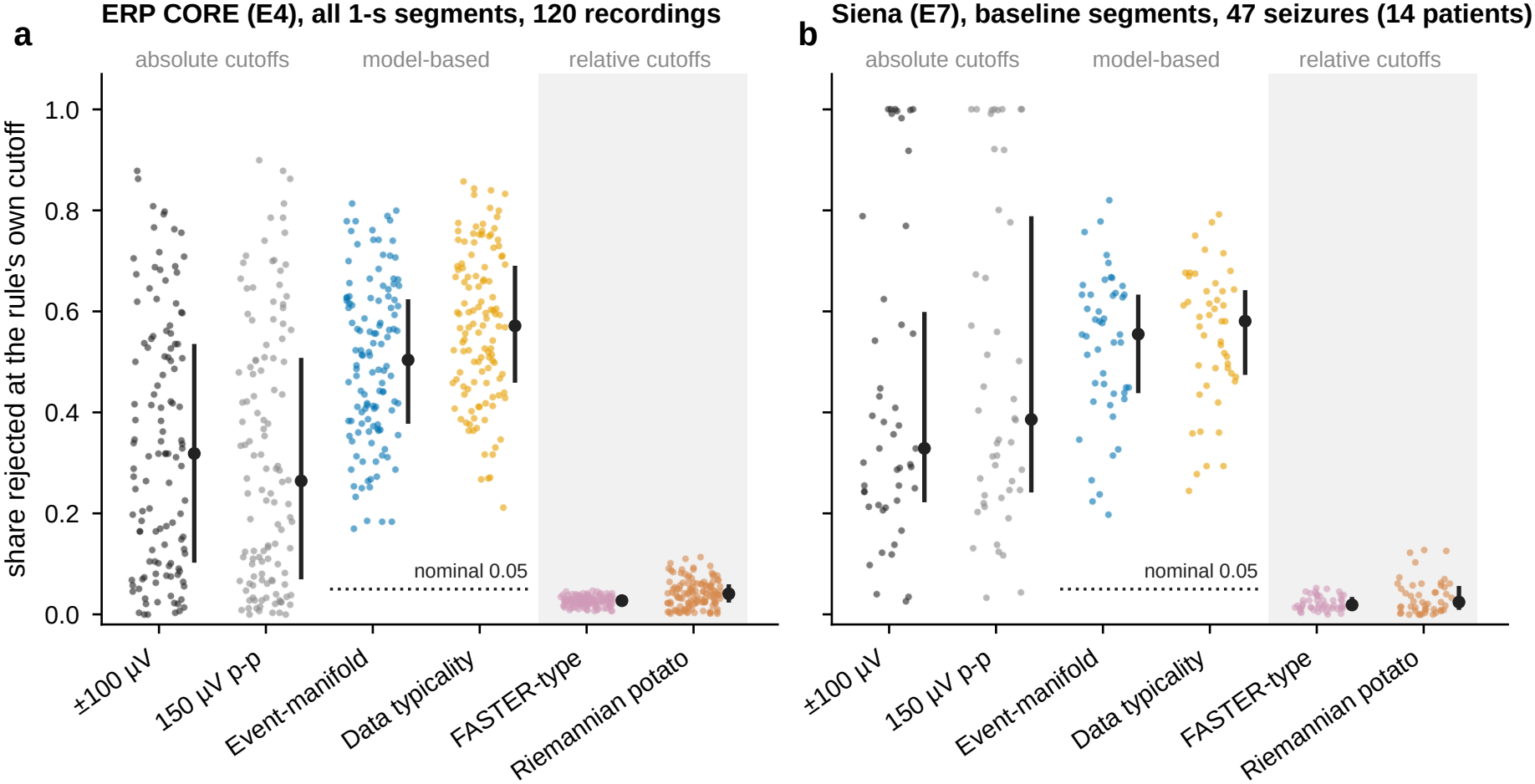
What a cutoff means in different recordings. Share of segments discarded per recording at each rule’s own cutoff in ERP CORE (a; all 1-s segments, 120 recordings) and Siena (b; baseline segments of 47 seizures from 14 patients). Bars: interquartile range and median; dotted line, the nominal 0.05 of the model-based rules. Autoreject is omitted (Methods).

### 4.6 At a matched rate, the forward model did not improve retention of seizure-onset segments

The pre-specified test of whether physics spares real large cortical events (E7) was negative (Figure 8, Table 6). With every rule tuned to discard 10% of each recording’s baseline, the event-manifold test discarded 0.255 of onset segments (patient mean), typicality 0.255, the maximum-amplitude ranking (the score behind ±100 µV, here cut at the matched rate rather than at 100 µV) 0.212 and the peak-to-peak ranking 0.222. The paired difference against typicality was +0.000 (95% CI −0.014 to +0.014; *p* = 0.93), and against the maximum-amplitude ranking +0.043 (−0.008 to +0.104; *p* = 0.19); the result did not change without PN10 (against typicality +0.003, *p* = 0.59) or when only segments with low high-frequency power were analysed (13 patients with such onset segments; against typicality −0.004, *p* = 0.50; Supplementary Table S5). All rules discarded slightly less than 10% of the pre-ictal minute (0.07–0.09), as expected for a control. After Holm adjustment over the three pre-specified comparisons, *p* = 0.93 (typicality) and 0.58 (maximum-amplitude and peak-to-peak rankings). The pre-specified superiority hypothesis was therefore not supported; nonsignificant superiority tests do not by themselves show that the rules perform equally. The conclusion is narrow: the event-manifold test did not preferentially retain clinician-marked onset segments at these electrode densities and this matched rate. Onset windows can contain movement, muscle and several simultaneous generators, so the result does not show that forward modelling is ineffective for genuine cortical events in general; and no equivalence margin was specified in advance.

**Figure 8:**
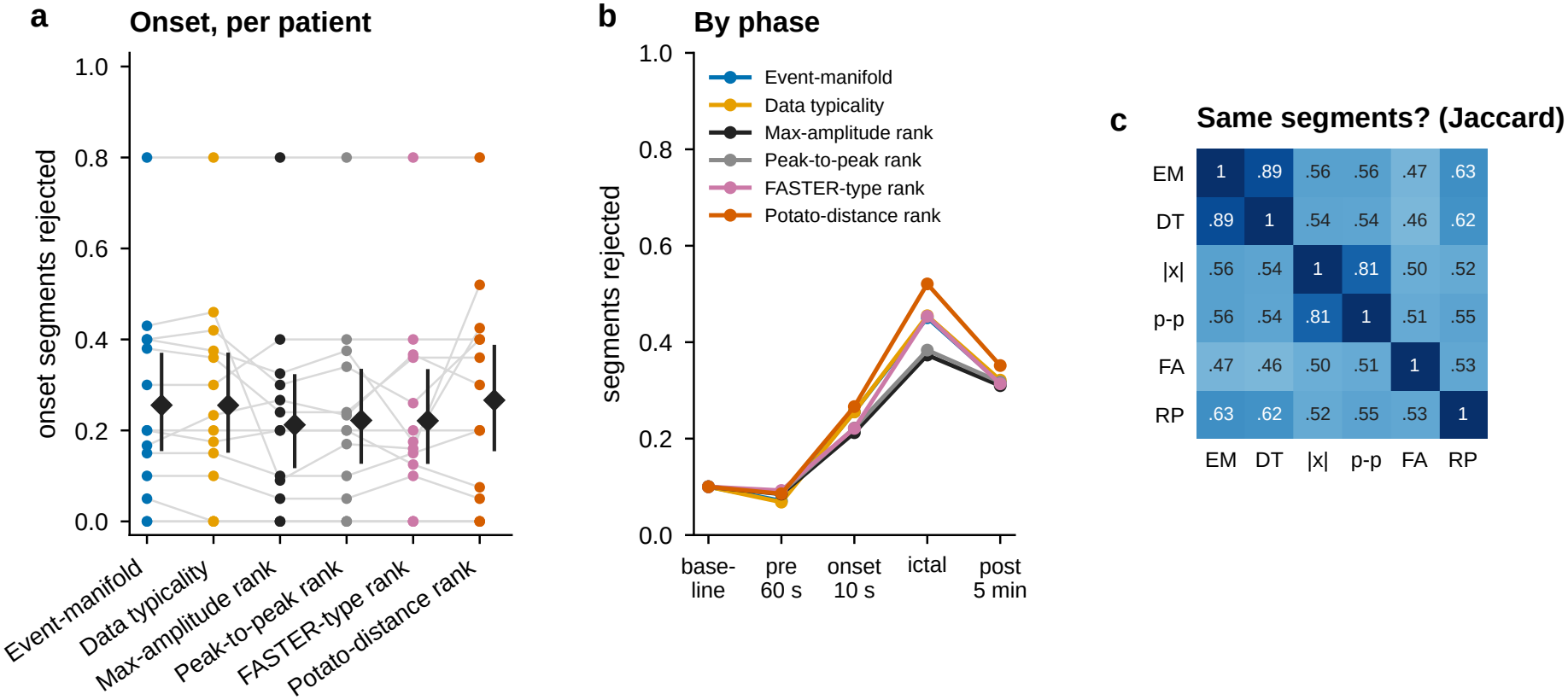
Seizures at a matched rate (E7). (a) Share of onset segments rejected per patient (14 patients, 47 seizures; unit of analysis, patient) when each rule discards 10% of the recording’s baseline; grey lines join patients; diamonds are means with bootstrap 95% CIs. (b) Share rejected by phase. (c) Overlap of the rejected sets between rules at the matched rate (Jaccard index; chance 0.05). EM, event-manifold; DT, data typicality; |*x*|, maximum-amplitude ranking; p-p, peak-to-peak ranking; FA, FASTER-type ranking; RP, Riemannian potato. At the matched rate all rules act as rankings, not fixed thresholds. Autoreject is omitted: at a matched rate it coincides with p-p.

**Table 6:** Seizure onsets at matched 10% baseline rejection (E7; 14 patients, 47 seizures; patient means, *n* = 14 per comparison). Holm p: adjusted over the three comparisons named in the pre-specified hypothesis (typicality, and the maximum-amplitude and peak-to-peak rankings, the latter standing in for autoreject); the other rows are descriptive. The event-manifold test rejected 0.255 of onset segments. Positive differences mean the event-manifold test rejected more onset (retained less). Every rule is cut at the matched rate, so amplitude-based comparators are rankings by their score, not the conventional fixed thresholds.

| Rule | onset rejected | event-manifold minus rule [95% CI] | Wilcoxon p | Holm p |
|---|---|---|---|---|
| Data typicality | 0.255 | +0.000 [−0.014, +0.014] | 0.93 | 0.93 |
| Max-amplitude rank | 0.212 | +0.043 [−0.008, +0.104] | 0.19 | 0.58 |
| Peak-to-peak rank | 0.222 | +0.033 [−0.008, +0.081] | 0.26 | 0.58 |
| FASTER-type rank | 0.221 | +0.034 [−0.026, +0.095] | 0.26 | – |
| Potato-distance rank | 0.266 | −0.011 [−0.045, +0.022] | 0.44 | – |

In an exploratory equivalence analysis with a margin of ±0.05 in onset share, the 90% interval of the difference from typicality (−0.011 to +0.012) lay within the margin, which supports approximate equivalence to typicality under a margin that was not specified in advance.

Equivalence to the maximum-amplitude and peak-to-peak rankings was not established: their 95% intervals extend beyond the margin (Table 6). The outcome did not depend on the matched rate: at baseline rates of 0.05, 0.15 and 0.20 (post hoc) the difference from typicality stayed between −0.015 and 0.000 (Supplementary Table S16); Supplementary Table S11 gives every seizure.

Lemma 1 offers an interpretation, not a proof, of this result. Within a recording, the event-manifold and typicality scores had a median rank correlation of 0.98 (lowest recording 0.89) over the segments for which the residual was computed, and at the matched rate the two rules disagreed on 1.6% of segments (Jaccard index 0.89; Figure 8c). Rules from different families overlapped with Jaccard indices of 0.46–0.63, against 0.05 expected by chance: they agree on much of *what* to reject, and disagree mainly about *how much*. In simulation, admissible events explained more of cortical events than of most artifacts, increasingly with electrode count; on real ERP CORE segments the explained share was nearly the same for ocular and EOG-quiet segments at matched energy (medians 0.41 and 0.31), and in the Siena recordings neither shape nor amplitude separated onset from baseline segments, which left little room for the physics to change rankings (Supplementary Section S2.1, Figure S5).

## 5 Discussion

### 5.1 What is and what is not arbitrary

We set out to replace a convention by a derivation, with real-data tests specified in advance. The rule’s real-data claim failed by the criterion fixed in advance, on uncorrected data and again on ICA-corrected epochs, and the theory presented here was developed afterwards to explain why. The false-rejection rate that statistical cutoffs with a nominal rate claim to control is not identified from an unlabelled recording (Theorem 1): claims about it can be refuted but, when contamination is not rare, not confirmed for any rule that cleans (Corollary 2, Proposition 1), and whether rare large segments are clean is decided by assumption (Proposition 2). These are identification limits within the unrestricted mixture class, not an impossibility of useful data-adaptive preprocessing; valid structural restrictions or informative external labels change the class. They are the EEG instance of established results on contaminated mixtures (Horowitz & Manski, 1995; Manski, 2003; Teicher, 1963); what is specific to artifact rejection is their use, through the per-recording diagnostic *π*_min_, the exact certification–recall frontier and the stratum bound.

The theory also says what can be done, and the experiments show how far each route reaches. A background model makes a cutoff non-arbitrary conditional on the model; in simulation this promise was kept only approximately (0.063 at nominal 0.05, an approximation error that a parametric bootstrap removed), the realised rate moved with contamination, and real backgrounds are not stationary Gaussian processes (Kaplan et al., 2005). Physics makes a cutoff model-conditional in a different sense: beyond the physical maximum *M*_phys_, rejection would need no assumption about the shape of the background. We could establish only lower bounds on *M*_phys_: they show that conventional thresholds can reject admissible cortical fields, but provide no exclusion threshold, and in real recordings at 29–31 electrodes neither the geometry of admissible fields nor the amplitude cap separated real large events from baseline. External information acts on the mixture itself, for the artifact classes it labels. It was the EOG channels that allowed E4 and E9 to evaluate any rule at all, and Proposition 4 states exactly what such an evaluation assumes: in E4, that fewer than 0.069 of EOG-quiet segments (recordings weighted equally; 0.084 pooled over segments) hide artifacts the EOG cannot see, and that the conclusion concerns the clean segments of that stratum. ERP CORE’s own rejections, made by experts on corrected data, gave E9 a second reference, not a ground-truth label of cleanliness, and the rule failed the specified criterion against both. The per-channel breakdown narrows what the EOG premise has to carry: the excess was not concentrated at the frontal pole, where ocular activity missed by the EOG would appear, and it survived the removal of every channel and region, so it reflects a misfit between real ICA-corrected EEG and the admissible set with a Gaussian background that is distributed across the montage rather than a few contaminated electrodes.

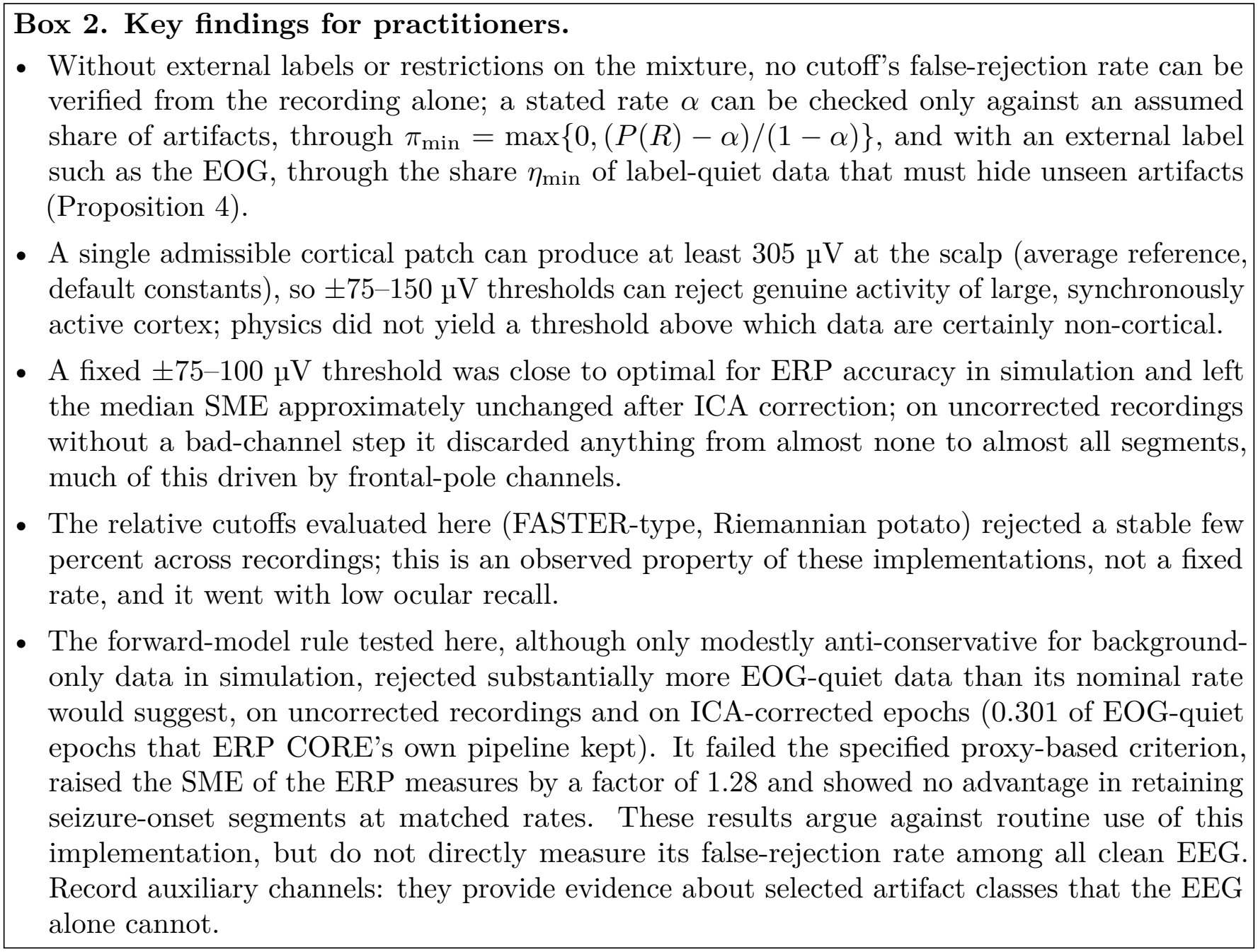

### 5.2 Relation to existing practice

Fixed thresholds have the virtue of transparency, and our results do not show that ±100 µV is a bad choice; they show that it is a choice. In simulation it was close to optimal for ERP accuracy in most regimes, after ICA correction it rejected a few percent of epochs and left the median SME approximately unchanged, and it lies below amplitudes that a single admissible cortical patch can produce. Its weakness is that it means different things in different recordings, at least in uncorrected data in which frontal-pole channels drive much of the rejection (Figure 7). Relative cutoffs of the FASTER and potato type (Barachant et al., 2013; Barthélemy et al., 2019; Junghöfer et al., 2000; Nolan et al., 2010) reduce that dependence by standardising location and scale; in our data this went with stable rejection shares and low recall of ocular segments, but it does not fix the rate. Artifact subspace reconstruction (Chang et al., 2020; Mullen et al., 2015) inherits the identification problem through what it treats as clean calibration data, and data-driven tuning (Jas et al., 2017) through what it treats as the reference. Correction by independent component analysis (Dimigen, 2020; Jung et al., 2000) faces the same problem one level up: classifying a component as artifact, by hand or with a classifier (Chaumon et al., 2015; Mognon et al., 2011; Pion-Tonachini et al., 2019; Winkler et al., 2011), is a cutoff on a component score. SME-based optimisation (Luck et al., 2021; Zhang et al., 2024) is the most principled current proposal for choosing among settings, and Proposition 5 makes explicit a limitation its authors acknowledge: SME measures variance, so an artifact that biases an average without inflating its variance must be detected by other means. Conversely, a rule that discards many epochs shows up in the SME: in E9 the event-manifold test raised it by a factor of 1.28, ERP CORE’s own rejection by 1.003.

Physics-based separation is established in MEG, where signal-space projection and signal-space separation remove fields that the sensor geometry attributes to sources outside the head (Taulu & Kajola, 2005; Taulu & Simola, 2006; Uusitalo & Ilmoniemi, 1997), and in EEG the SOUND algorithm uses the leadfield to detect and suppress channel-specific noise (Mutanen et al., 2018). These methods use physics to model where an interference comes from; our rule uses it to bound what the brain can produce. The two are complementary, and our results bear on the second use only: at 29–31 scalp electrodes the admissible set was too rich to separate real large events from baseline. The dipolarity criterion for independent components (Delorme et al., 2012) is a physical criterion of the kind analysed in Section 2.5; our geometric results (Supplementary Section S2.1) predict that its discriminating power depends on electrode count and on how artifact topographies relate to the admissible set, a prediction that public component databases could test. The identification argument itself does not depend on the modality and applies equally to MEG.

### 5.3 Recommendations

The analysis implies reporting practices that are cheap to adopt. They are operational consequences of the identification argument, not universal preprocessing rules, and they differ by the kind of cutoff in use.

#### For every study

1. State the route. A cutoff is justified by a background model, by physics, by external labels, by a downstream loss, or by convention; say which, and what it imports.
2. Report the per-recording share of data rejected (median, interquartile range and range), and show the main result at two or more other cutoffs (Clayson et al., 2021; Steegen et al., 2016).
3. Record auxiliary channels. EOG, EMG and motion sensors provide external evidence about selected artifact classes that the EEG alone cannot; they cost little at acquisition and cannot be added afterwards. Where they exist, report each rule’s rejection among label-quiet segments and the *η*_min_ it implies (9).

#### Fixed amplitude thresholds

Report the reference montage with the threshold, since the same value means different things under different references. Do not describe amplitudes up to a few hundred microvolts as physiologically impossible on physical grounds alone: a single admissible patch can produce at least 305 µV under average reference (Table 2). If a head model is used to argue for a threshold, report the largest amplitude found for an admissible event under stated constants (not a median over locations), whether it is an exact supremum for the source family or a lower bound, and its assumptions (one patch, the head, the reference, the discretisation); a lower bound shows what a threshold may wrongly reject, and only an established supremum supports rejection.

#### Statistical rules with an explicit nominal rate

(such as typicality, or a robust *z* or potato threshold derived from a stated background model and *α*). Report the nominal clean-data false-rejection rate together with the observed rejection share and *π*_min_ (4) for each recording, so that a reader can judge whether the implied contamination is plausible. Give the sampling uncertainty of the rejection share by a block bootstrap over contiguous segments that re-applies the whole rule, including its threshold estimation, to every resample; a binomial interval is too narrow (Supplementary Table S9). The archived function eegadmit.uncertainty.block_bootstrap does this and, given *α*, also returns the matching interval for *π*_min_. For rules without such a rate (a raw *z* setting, ASR’s cutoff, autoreject’s cross-validated threshold), do not assign one: report the setting, the per-recording rejection share and its sensitivity to the setting.

#### ICA-based pipelines

Component classification thresholds (for example, a classifier’s probability cutoff) are cutoffs too: report them, the number of components removed per recording, and the sensitivity of the main result to the cutoff.

### 5.4 Limitations

#### Theory

The identification results hold for the realised shares of a finite recording without a sampling model (Remark 1) and treat a rule as a fixed set, conditional on whatever it estimated from the recording. Contamination is graded in practice, and where the line between clean and contaminated is drawn is part of the definition of *B*; the results hold for any fixed line. Read as estimates for other recordings, *P* (*R*) and *π*_min_ carry sampling error; inference for partially identified quantities (Imbens & Manski, 2004) would sharpen these statements.

#### Simulation

The false-rejection figures depend on the simulated share of large cortical events and on the share of them that is admissible, both chosen by design. The admissible set used one patch with uniform normal current per sample (two in an ablation); richer physiological models would enlarge it, and whether that improves discrimination depends on whether it improves the fit of clean events more than that of artifacts, which we have not tested. A dictionary strictly inside S left the results unchanged (Supplementary Table S10). The parametric-bootstrap threshold was added after the results were known and was not run on the Siena recordings (Supplementary Table S15 bounds what it could change there). E8 analysed each simulation with its own head, a best case.

#### Real data

None of the real-data tests measures a false-rejection rate among all clean EEG: EOG-quiet segments and epochs kept by ERP CORE are proxies, and calibration over all clean segments would not imply calibration within these strata (Section 2.6). E9 was added after E4 and E7 were known, although its outcome and criterion were fixed before its data were downloaded, and it used one corrected dataset and one ICA pipeline; its primary estimate rests on 89 of 120 recordings, with few P3 epochs. The per-channel breakdown (E9C) was added after E9 was known, although it was specified before it was run; its attribution reads each epoch at the single sample that decides the score, and its regions are coarse. ERP CORE’s rejections are expert-tuned amplitude cutoffs on corrected data (Kappenman et al., 2021), not independent labels, and muscle and movement were not labelled in any test; recordings with expert artifact annotations (Hamid et al., 2020) are the natural next test. The EOG labels are thresholded amplitudes and only partly independent of the rules, because the vertical derivation includes FP2, which the rules also see; Proposition 4 states what they must be assumed to miss, and the EOG-quiet estimates are conditional on the recordings that contained any EOG-quiet segment. Of autoreject, only the global function was run, with default settings. Seizure onsets are an imperfect stand-in for large physiological cortical events: they are pathological, often accompanied by muscle activity, and need not be single patches within the admissible constants. We used template heads for real data, and our physical maxima use the average reference, whereas conventional thresholds usually refer to other references. MEG was not analysed.

### 5.5 Conclusion

Under an unrestricted mixture model, the false-rejection rate of an artifact-rejection cutoff cannot be identified from the EEG alone. It becomes identified only relative to something imported: a background model, which the data can refute but not confirm; physics, which shows how large admissible cortical fields can be but yields an exclusion bound only under a source model, and only as definite as physiology; or external labels, which provide evidence about selected artifact classes. The honest response is not to abandon cutoffs but to report them as what they are: a stated import, its refutation diagnostics (*π*_min_, and *η*_min_ where labels exist), and the sensitivity of the conclusions to the choice. The forward-model rule tested here rejected substantially more EOG-quiet data than its nominal background-only rate would suggest, on uncorrected recordings and on ICA-corrected epochs retained by ERP CORE’s pipeline alike; it failed the specified proxy-based criterion, increased the SME and showed no demonstrated advantage in retaining seizure-onset segments. These results argue against routine use of this implementation, but do not directly identify its false-rejection rate among all genuinely clean EEG segments.

## 6 Data and Code Availability

ERP CORE (Kappenman et al., 2021) is available from the Open Science Framework (https://doi.org/10.18115/D5JW4R, https://osf.io/thsqg/; CC BY-SA 4.0); the Siena Scalp EEG Database, version 1.0.0 (Detti, 2020), from PhysioNet (https://doi.org/10.13026/5d4a-j060; CC BY 4.0). ERP CORE’s ICA-corrected files used in E9 are the per-participant “All Data and Scripts” files of the same OSF project. The complete software, version 0.4.3 (simulation, rules, experiments E0– E9, the physical-amplitude search and the supplementary checks, analysis and figure scripts, unit tests; MIT licence), the design document, the tested environment and all result tables underlying the figures and numbers are deposited on Zenodo (https://doi.org/10.5281/zenodo.25208872) as two files (eegadmit_code_and_results.tar.gz, which reproduces every figure, table and number, and eegadmit_supplementary_tables.tar.gz, the result tables as they were before the two-event correction and the unit-level E9 table), with access restricted until publication; editors and reviewers can open the record through a share link supplied with the submission. The record will be made openly accessible when the article is accepted. Result tables derived from ERP CORE are shared under CC BY-SA 4.0 and those derived from the Siena database under CC BY 4.0, with attribution to the original datasets.

## 7 Author Contributions

**Andreas Savva:** Conceptualization, Methodology, Software, Formal analysis, Investigation, Data curation, Writing – original draft, Writing – review & editing, Visualization, Project administration. **George Spanoudis:** Conceptualization, Supervision, Writing – review & editing. **Andreas Demetriou:** Conceptualization, Supervision, Writing – review & editing.

## 8 Funding

This research received no specific grant from any funding agency.

## 9 Declaration of Competing Interests

The authors declare no competing interests.

## 10 Acknowledgements

Computational resources were provided by the High Performance Computing facility of the University of Cyprus (UCY HPC). We thank the creators of ERP CORE and of the Siena Scalp EEG Database for making their data openly available.

## 11 Use of AI Tools

The authors used Claude (Anthropic) to review the analysis code and to edit the language and grammar of the manuscript. It was not used for any other purpose. The authors reviewed all changes it suggested and take full responsibility for the content of the article.

## 12 Supplementary Material

Supplementary Material accompanies this article: Supplementary Methods (S1), Supplementary Results (S2), Tables S1–S24 and Figures S1–S6.

### A Proofs

#### Theorem 1

Fix *π* ∈ (0*, λ*]. A triple (*π, B, A*) is consistent with *P* if and only if *A* is a probability distribution with *πA* ≤ *P* (setwise), in which case *B* = (*P* − *πA*)*/*(1 − *π*). Hence *B*(*R*) = (*p*−*πA*(*R*))*/*(1−*π*), where *A*(*R*) can take any value in [max(0, 1−(1−*p*)*/π*), min(1*, p/π*)]: the upper limit puts as much of *A* in *R* as *P* (*R*) = *p* allows, the lower limit as much in *R^c^* as *P* (*R^c^*) = 1 − *p* allows. Both are attained by taking *A* proportional to *P* restricted to *R* or *R^c^* and filling the remainder proportionally, and every intermediate value by a mixture of the two (the admissible *A* form a convex set on which *A*(*R*) is affine). Therefore, for fixed *π*,

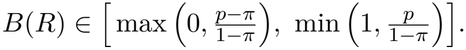

The lower limit is non-increasing and the upper limit non-decreasing in *π*, and both are continuous; the union over *π* ∈ (0*, λ*], together with *B* = *P* at *π* = 0, is therefore (3). For the recall, *ρ*(*R*) = *A*(*R*): for every *π* ≤ min(*p,* 1 − *p, λ*) the interval above is [0, 1], so the identified set is [0, 1].

##### Corollary 2

The claim is refuted if and only if the lower end of Φ*_λ_*(*R*) exceeds *α*, (*p* − *λ*)*/*(1 − *λ*) *> α*, which rearranges to *λ <* (*p* − *α*)*/*(1 − *α*). It is confirmed if and only if the upper end is at most *α*, *p/*(1 − *λ*) ≤ *α*.

##### Lemma 1

At a matched rejection rate *q*, rule *i* rejects the segments whose score exceeds its (1 − *q*)-quantile among the reference segments. A strictly increasing *g* preserves order and maps quantiles to quantiles, so the rejected sets coincide.

## Supplementary Material

### S1 Supplementary Methods

#### S1.1 Pre-specification

All experiments were run from a single software package whose design document (DESIGN.md, included in the code archive) states every claim, experiment, primary outcome, figure and the result that would count against the claim. The authors state that its parts were written before the corresponding data were analysed; the document was kept in the project and was not externally registered or time-stamped, so this is the author’s statement rather than a verifiable preregistration. The document opens with a record of a pilot run (v0.1) that preceded it. The cluster’s job and log records (4–5 November 2026) show what that run did: an earlier version of the rule, thresholded at the *χ_k_*_-1_^2^ bound and using a spherical head model, was run on simulated data and on the 40 ERP CORE

P3 recordings, where it rejected a mean of 40% of the stimulus-locked epochs (−200 to 800 ms; 44% for ±100 µV). The design document calls these 1-s segments; they were 1-s stimulus-locked epochs. The EOG channels were removed before analysis, so no EOG labels were used, and the N170 and MMN recordings were not analysed. The E4 criteria were therefore written with that result known. The document contains, in order: the original specification of the simulation and ERP CORE experiments, including the decision rule for the reported variant of the event-manifold test (before the E1–E6 campaign); the E7 design, hypothesis and secondary analyses (after E1–E6 and before any seizure data were analysed); an amendment dated 7 November 2026, written after a smoke test on a single seizure and before the full E7 run, adding the channel check and the PN10 sensitivity analysis; and dated additions of 8–9 November 2026, made while the manuscript was prepared, which concern reporting (estimands, sensitivity analyses, uncertainty) and changed no pre-specified outcome; and an amendment of 10 November 2026 that corrected the two-event (*K* = 2) pair fit and reran all *K* = 2 analyses, after which the decision-rule outcome was unchanged; and additions of 12–14 November 2026 (versions 0.2.7 to 0.3.1), which corrected reporting and added the post hoc robustness analyses of Sections S1.6 and S1.7 and Tables S14–S18 without changing any reported experiment; and an addition of 16 November 2026 (version 0.3.2), which added to the reported results three analyses that the document specifies but that had not yet been reported (the decision rule with both conditions, the bad-channel step and the EOG labels at other levels; Tables S19–S21) and one post hoc check (EOG-quiet rejection in recordings with few ocular segments). The decision rule has two conditions: false rejection of background-only epochs in E6 at most 2*α* under both the stationary and the drifting background for the main head pair, and EOG-quiet rejection in E4 at most 2*α* averaged over the three paradigms. None of the three variants met both (Table S19). The global-scale variant failed both (0.181 under drift; 0.116 on EOG-quiet segments); the epoch-adaptive variant met the first (0.089) and failed the second (0.249); the *K* = 2 variant failed the first (0.154) and missed the second narrowly (0.102 without the bad-channel step, 0.098 with it). The design’s fallback therefore applied: the nominal *α* is interpreted as the rate under a Gaussian background, and all variants are reported. E8 was added for this paper after the other simulation and real-data results were known; it is a demonstration of the geometry in Section 2.5 of the main text and Section S2.1, not a test of a pre-specified hypothesis. An addition of 19 November 2026 (version 0.4.0) records E9, which was specified after E4 and E7 were known and before its own data were downloaded (Section S1.9), and the stratum diagnostic of Proposition 4 of the main text, computed from the archived E4 tables. An addition of the same day (version 0.4.1), made after an independent pre-submission review, changed no pre-specified outcome and no reported number: it states the weighting behind every stratum diagnostic, adds the post hoc E9 count sensitivity (Table S23) and narrows the wording of several conclusions to what the proxy labels support. The per-channel breakdown E9C (22 November 2026, version 0.4.2; Section S1.9) was specified in its own file before it was run. The identification framing of the paper was likewise developed after the real-data results, to explain them; the pre-specified study was a validation of the event-manifold test, whose real-data calibration claim (C8 in the design document) failed by its own criterion.

#### S1.2 Seizure-list corrections (E7)

The seizure lists of the Siena database are free text with irregularities. The parser reads them line by line and applies the following rules, each of which is covered by a unit test built from the original text. (i) File names written with a letter O instead of a zero (“PNO6-1.edf”) are corrected. (ii) A listed file name that does not exist (“PN11-.edf”, “PN01.edf”) is mapped to the one existing file of that patient that no other entry claims, but only when that choice is unique, using the server’s checksum list; otherwise the entry is reported and skipped (none were). (iii) Times may use “.” or “:” as separators and may contain spaces (“1 6.49.25”); spaces are removed before parsing. (iv) Where several seizures share one file, registration times given once are carried over to the other entries for that file. (v) Where two onsets are given (clinical; electrical), the first written is used (one seizure, PN10 seizure 3, 6 s apart). (vi) Seizure ends after the end of the file are clipped to the file. With these rules, all 47 seizures of the 14 patients listed in the database’s subject table were found, with the documented number per patient.

#### S1.3 Grouping correction (E7)

In the first summary, segments were grouped by file rather than by seizure, so that the four files containing several seizures (PN01, PN10 4/5/6 and 7/8/9, PN12 1/2) were each treated as one recording. This was found before interpretation, from the number of onset segments per recording (up to 30 instead of 10), and corrected by identifying each seizure by its onset time within its file. All E7 results in the paper use the corrected grouping.

#### S1.4 Implementation of the event-manifold test

Segments are centred per condition (median over epochs), reduced to the *k* = *C* − 1 dimensional average-reference subspace, and whitened in two steps: an initial whitening with the Riemannian median of the per-epoch covariance matrices; then the scatter of the whitened data is re-estimated from the 75% of epochs with the smallest median whitened energy, rotated to its eigenbasis, and each component is rescaled by its median absolute deviation over all samples. The second step corrects the eigenvalue distortion of the median estimator; the share 0.75 controls the fraction of epochs used to re-estimate the scatter; it is a tuning parameter, which does not by itself establish the breakdown point of this multistage estimator, and it is not the decision threshold (0.5 and 0.9 in Table S3). The residual of the best single event at sample *t* is

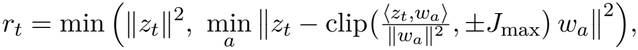

which is exact for each atom because the constrained one-dimensional least-squares problem is solved by clipping. The epoch score is max*_t_ r_t_*; it is evaluated exactly for every sample whose whitened energy exceeds the smallest threshold of interest, which is the only case in which it can change a decision. Segments that never exceed that threshold keep their largest whitened energy as their stored score, so stored scores below the threshold coincide with the typicality score by construction; decisions at the nominal and matched rates are unaffected (every matched-rate cut in E7 lay above the nominal threshold), and the rank correlation between the two scores is reported for evaluated segments. The *K* = 2 variant takes the best single atom, searches all atoms for the best partner, and refines the partner once; it is a pursuit, not an exhaustive pair search. Each candidate pair is fitted exactly under the cap: the two-variable box-constrained least-squares problem is solved by comparing the interior solution with the optimum on each of the four edges of the box (one coefficient at ±*J*_max_, the other re-optimised and clipped). Pairs of identical or nearly identical atoms (1-cos^2^ ≤10^−9^) are excluded, because their sum is the same patch at up to twice the current-density cap. Versions up to 0.2.5 instead clipped the unconstrained pair solution coefficient by coefficient, which is not the constrained optimum when a cap is active and the atoms are correlated (for *w*_1_ = (1, 0), *w*_2_ = (0.9, 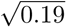), *z* = (2, 0) and cap 1 it gives a squared residual of 1 instead of 0.19); all *K* = 2 results reported here were recomputed with the exact pair fit (from version 0.2.6), and a unit test checks the fit against a dense grid for correlated atoms with an active cap. *K* = 1 results are unaffected. The Satterthwaite parameters (*c, ν*) are obtained from 3000 draws of *z* ∼ N(0*, I_k_*) through the same residual; the fitted null is a rescaled *χ*^2^ with *ν* close to *k*, not a *χ*^2^ with a few degrees of freedom removed: at the default constants and for the template head, (*c, ν*) was (0.76, 28.5) for *k* = 31, (0.86, 61.4) for *k* = 63 and (0.90, 129.9) for *k* = 127, and over all E0 settings *ν* ranged over 27.3–29.4, 60.7–62.9 and 128.4–130.7 for the three montages. The roughness *κ* is, per whitened component, the median over epochs of Var(Δ*z*)*/*Var(*z*), averaged over components; the Euler-characteristic threshold is the smaller of the EC and Bonferroni approximations. The EC expression is itself an approximation for the actual residual process, so taking the minimum does not inherit the Bonferroni guarantee. The ablation that replaces the fitted null by *χ_k_*_-1_^2^ is likewise not a proven bound: with capped coefficients the residual can exceed its unrestricted-projection value (for *z* ∼ N(0*, I*_3_) and the segment {*b e*_1_ : |*b*| ≤ 0.01} the *χ*_2_^2^ 95th percentile is exceeded about 11% of the time, and as the cap tends to zero the residual tends to *χ_k_*^2^). We therefore call it an empirically conservative reference variant, whose rates at or below nominal hold for the conditions evaluated here only. A valid conservative threshold would use the *k*-dimensional noise envelope (*d_W_* (*s* + *n, S*)≤ ‖*Wn*‖ for known whitening and an event exactly in *S*, hence a *χ_k_*^2^ quantile) with a union bound over time; estimated whitening, dictionary discretisation and source-model mismatch would remain outside that guarantee. Two unit tests serve as regression checks, not as evidence of a guarantee: the threshold’s false-rejection rate must lie within 0.025–0.075 at nominal 0.05 for *χ*^2^ processes with heterogeneous component smoothness, and the full rule’s rate on simulated clean data within the broad range 0.015–0.11. Calibration is assessed, for pure background under the Gaussian model, by E1 and Supplementary Figure S3, where the full pipeline was modestly anti-conservative (median 0.063 at nominal 0.05); Section S1.6 describes a bootstrap threshold that removes this excess.

#### S1.5 Cortical patches and the physical maximum

The dictionary uses patches of 2, 5, 10 and 20 cm^2^ (those not exceeding *a*_max_) centred on every source location. Patches are grown along the cortical mesh from each centre, adding sources in order of shortest-path distance over the surface graph until their summed area reaches the stated area; a unit test checks that median patch areas match the target within 10%. Because sources are added until the target is reached, every dictionary patch exceeds its target by at most one source. Over all 7928 centres of the individual head, the largest realised areas were 2.84, 5.80, 10.85 and 20.95 cm^2^ for targets of 2, 5, 10 and 20 cm^2^ (medians 2.11, 5.12, 10.12 and 20.12 cm^2^). The operational dictionary is therefore an approximate discretisation of the admissible set, not a subset of it. Atoms of 2, 5 and 10 cm^2^ remain within *a*_max_ = 20 cm^2^ and so inside *S*; only the 20 cm^2^ atoms can lie outside it, and on the spherical head they are exactly 20 cm^2^. A capped dictionary (event_dictionary(…, strict=True), i.e. grow_patches(…, cap_cm2=*a*_max_)) trims trailing sources only from atoms whose area exceeds *a*_max_ and leaves all others unchanged, so that every atom lies in *S*; Table S10 compares it with the operational dictionary on identical simulated datasets. The physical maximum reported in the paper was computed separately under a strict budget (summed area at most *a*_max_), as the maximum over all 7928 source locations of the individual head (2700 for the sphere) as disc centres and all disc sizes, using the same surface ordering (paper/physmax_supremum.py). Only geodesic-disc patches are searched, so this is a lower bound on the supremum over all contiguous patches. For the template head (fsaverage), the same strict-budget search over all 5124 locations gives 339 µV at 32 channels and 341 µV at 64 channels (*J* = 1, 20 cm^2^; Table 2 of the main text). Maxima over the locations sampled in E0 are not valid lower bounds, because those patches can exceed *a*_max_ by one source; only the strict-budget values are used.

#### S1.6 Parametric-bootstrap threshold (post hoc)

The analytic threshold of the event-manifold test rests on two approximations: the residual of pure background is treated as *cχ_ν_*^2^, and its maximum over a segment is bounded by the expected Euler characteristic with the roughness of the background. To measure their joint error we computed, for the clean simulated datasets of Figure S3, a threshold that uses neither (eegadmit.methods.physman_mc, version 0.3.0). For each dataset, surrogate recordings with as many epochs as the data are drawn in the whitened space: every component is an independent Gaussian series with unit variance and that component’s power spectrum, estimated as the median over epochs of a Hann-tapered periodogram; series of twice the epoch length are synthesised and cropped, so that surrogates are not periodic. Each surrogate recording then passes through the same centring, robust whitening and scaling as the data, the atoms are re-whitened accordingly, and the exact epoch score max*_t_ r_t_* is computed for every surrogate epoch. The threshold is the (1 − *α*) quantile of at least 2000 pooled surrogate scores. Because the whitening is re-estimated on every surrogate recording, its estimation error is part of the null. The largest whitened energy of the same surrogates gives a bootstrap threshold for typicality, which serves as a control: it should agree with the analytic typicality threshold, which is close to nominal. Table S14 gives the result. The bootstrap keeps the Gaussian background model, so it corrects the approximation and nothing else; it costs about 2000 exact epoch scores per recording. The experiments E1–E7 used the analytic threshold, as specified in the design document. Two unit tests cover the surrogates and the agreement of the two thresholds.

The bootstrap threshold was then run on the cluster (eegadmit/followup.py, version 0.3.1), also post hoc. On the clean datasets of E1 (the same cells and seeds, the first 10 of the 40 datasets per cell) it removed the excess at every montage and for every head pair and was slightly conservative, as was its typicality control (Table S17). On the ERP CORE segments it moved the threshold by about one percent and left the outcome unchanged (Table S18). It took a median of about a minute per simulated dataset on one core, against about two seconds for the analytic threshold.

#### Source of the excess and details

In the direct calibration check (Figure S3) the excess was largest for the sphere at 32 channels. Typicality shares the whitening, background scale and Euler-characteristic step and was close to nominal, so the excess comes from the event-manifold null: the moment-matched *χ*^2^ for the minimum residual, combined with an Euler-characteristic step that uses the roughness of the background rather than of the optimised residual process. A split-sample empirical threshold was not a reliable correction at this sample size: at nominal 0.05 it gave 0.066 [0.054, 0.076] for the sphere, still above nominal, and 0.037 [0.027, 0.049] for the individual head, below it (mean [95% CI]); pooling score-to-threshold ratios across datasets ignores that each dataset has its own whitening. On the datasets of Figure S3 the bootstrap gave 0.047 [0.042, 0.052] for the sphere and 0.047 [0.040, 0.054] for the individual head at nominal 0.05, against 0.062 [0.056, 0.069] and 0.056 [0.049, 0.064] for the analytic threshold, and its typicality control 0.051 [0.046, 0.057] and 0.053 [0.045, 0.060]; the bootstrap threshold was on average 1.7% above the analytic one for the sphere and less for the individual head.

#### S1.7 Global autoreject and the order of the segments (post hoc)

In ERP CORE the rejection shares of global autoreject clustered at multiples of 0.2. A natural explanation is cross-validation over consecutive segments. To test it, the function was rerun on every recording with the segments in random order, three times with different orders (eegadmit/followup.py). The clustering did not change (Table S18), and the threshold was identical to the one obtained in temporal order in most recordings (83% on average over the three orders). The cause is the threshold search of get_rejection_threshold (autoreject 0.5.2): candidate thresholds are the sorted peak-to-peak values of the segments, the search is initialised at the candidates with indices at 0, 1/5, 2/5, 3/5 and 4/5 of that list and at the largest, and at most ten further candidates are evaluated. When one of the starting values is returned, the share rejected is close to 0.8, 0.6, 0.4, 0.2 or 0. The same happens on independent synthetic epochs with heavy-tailed amplitudes. This is the default behaviour of the function, not an effect of how it was called here.

#### S1.8 E8

For each head (spherical; individual MRI head) and BioSemi layout of 16, 32, 64 and 128 electrodes, three independent datasets (seeds derived by CRC32 from head, electrode count, condition and replicate) of 150 one-second epochs (250 Hz) were simulated for each of: clean background; background with large cortical events in half of the epochs; and background with artifacts of each type (blink, saccade, muscle, electrode pop, drift; 100 µV, 30% of epochs). The event-manifold fit was applied with the analysis head equal to the simulation head (a best case), and the explained share at the sample of each epoch’s largest whitened deflection (1− the residual fraction) was recorded for clean epochs, epochs with events (*J* ≤ 1 and *J >* 1.5 separately) and epochs with artifacts.

#### S1.9 E9: ERP CORE after ICA correction (added after E4; specified before analysis)

E9 was added on 19 November 2026, after E4 and E7 were known, to test whether their outcome followed from analysing uncorrected data. Before any file was downloaded, its question, data, analyses, primary outcome, decision criterion and secondary outcomes were written down (e9/PRESPEC_E9.md in the code archive; the copy kept on the cluster, dated before the download began, is identical). A structure check of the downloaded files (e9/probe.txt), which computed no rule, led to changes in file handling only, recorded before the analysis in e9/PRESPEC_E9_changes.md:

- The ocular labels were taken from ERP CORE’s uncorrected bipolar EOG channels, present in the corrected files, rather than from the separately stored raw recording. The planned alignment check between the two files was not informative, because they differ in reference and ICA correction. Instead, the uncorrected bipolar VEOG was compared, at lag 0, with E4’s FP2 − VEOG_lower from the raw recording, after identical filtering: the absolute correlation was at least 0.9999 in all 120 recordings.
- ERP CORE’s corrected files contain 28 scalp channels: the mastoid electrodes P9 and P10, which served as the reference, are not in them. E4 used 30.
- The E9b epochs are ERP CORE’s epochs, cut from the E4-preprocessed corrected data at the time-locking events ERP CORE epoched. Each epoch’s event was found through ERP CORE’s event list and its event code was checked; every epoch of every recording matched. ERP CORE’s published epoch data (0.1 Hz high-pass, no low-pass filter, average reference applied by us) were analysed as a sensitivity set.
- ERP CORE’s rejection was read from the epoch file (EEG.reject.rejmanual); the counts equal ERP CORE’s own summary files.
- Only the template head was used, without the sphere and the two-event variants.

The 600 files (4.3 GB; SHA-256 values in e9/ERPCORE_ICA_MANIFEST.csv) were downloaded from ERP CORE’s OSF components (P3, N170, MMN; “All Data and Scripts”). All 120 recordings were analysed, in about 2 core-hours. Table S22 gives the outcome by paradigm. ERP CORE’s pipeline rejected a mean of 0.076 of epochs. The primary outcome rests on the 89 recordings, from 37 participants, with at least one epoch that was both EOG-quiet and kept by ERP CORE (2,437 epochs). In the P3 paradigm such epochs were rare, a median of one or two per recording, so its paradigm mean is the least precise. A post hoc restriction to recordings with at least 5, 10 or 20 such epochs, with the same weighting and participant bootstrap, left the outcome above the criterion (Table S23: 0.336, 0.336 and 0.319; every lower limit above 0.10), while removing most P3 recordings. These rows estimate different, increasingly selected conditional quantities. Pooled over epochs, the primary outcome was 0.323.

##### E9C, per-channel breakdown

E9C was added on 22 November 2026, after E9 was known, and specified in e9/PRESPEC_E9C.md before it was run. The pre-specification fixes the question, the four regions (frontopolar FP1, FP2; anterior FP1, FP2, F7, F3, Fz, F4, F8; temporal-lateral F7, F8, C5, C6, P7, P8, P9, P10; inferior-posterior P9, P10, PO7, PO8, O1, Oz, O2; P9 and P10 are in ERP CORE’s montage but not among the 28 scalp channels of its corrected files, where they served as the reference, so the temporal-lateral region had six channels and the inferior-posterior region five), the decision and its interpretation. Before any real recording was analysed, a rehearsal on synthetic data showed that the 0.10 rule alone would report a halving of the outcome as “not channel-specific”, so a paired reduction test per region was added; this is recorded in the file. Code, tested on synthetic recordings: the full montage is bit-identical to E9’s rule code; the sliced dictionary equals a rebuilt reduced-montage dictionary to 7×10^−16^ in the reference-free space; the channel terms sum to the score exactly. The residual is a misfit pattern, so an event fitted to a focal deflection leaves opposite-signed residuals on neighbouring channels; for an injected frontal-pole artifact the source channel was among the top three in 87% of epochs but not always first, which is why conclusions are drawn by region. On turing2 a pilot on the largest recording (MMN 28) reproduced its archived E9 result exactly before the array was submitted, and all 120 recordings passed the same check. The array’s time limit, set from the pilot alone, was too short for 55 tasks on slower nodes; they were rerun unchanged with a longer limit (jobs 67808 and 67929; e9/sacct_E9C.txt). Results are in Table S24 and e9/E9C_summary.md, which also lists every single-channel removal. Only one single-channel reduction had an interval above zero (C3); with 28 channels this is not tested. Typicality gave the same picture (0.333 with all channels, 0.282 without the inferior-posterior region).

#### S1.10 False-rejection estimands in simulation

In simulation, false rejection is reported as three estimands: over background-only epochs, over artifact-free epochs admitted by the model, and over all artifact-free epochs (Table S2). The archived E2 and E6 tables store the first; the other two were recovered exactly from the stored counts. The number of background-only epochs is a property of the simulated dataset, not of the rule. It follows from any rule’s counts whenever that rule rejected different shares of background and artifact epochs (all such rules agreed within every dataset). In datasets without artifacts, it equals the number of epochs without a large event. Every dataset was resolved in one of these two ways (paper/make_figures.py; checked by a unit test).

In E2, 15% of epochs carry a large cortical event. Over all artifact-free epochs, the event-manifold test rejected 0.105 (typicality 0.154), a figure that includes events above the selected model limit (*J >* 1) that the rule is meant to reject. Over model-admissible artifact-free epochs it rejected 0.029, against 0.053 for typicality.

The sensitivity analysis (E5; Table S3) uses one fixed design: 64 channels, 100 trials and mixed 75 µV artifacts, so its default values differ from the E2 averages over designs. It was run for the main and the fsaverage pair; the values quoted are those of the main pair. Retention of possible events changed little with the current-density limit (0.92 at *J*_max_ = 0.5, 0.90 at the default, 0.90 at *J*_max_ = 2), because a constant changes both the admissible set and, through the calibrated null, the threshold.

#### S1.11 Simulation and segment details

##### Simulation

Leadfields were computed for a four-shell spherical head, a sphere with different conductivities, the FreeSurfer fsaverage template (Fischl et al., 1999) and an individual MRI head (MNE “sample”), using MNE-Python (Gramfort et al., 2013). Six simulate→analyse pairs were used: sphere→sphere, sphere→altered sphere, fsaverage→fsaverage, individual→individual, individual→fsaverage (the realistic case of a template analysis of an individual head; the main pair), and fsaverage→sphere (gross mismatch, a negative control). Clean epochs contain spatially smooth cortical background (Gaussian kernel of 10 mm on the cortex, 1*/f* spectrum with an alpha peak, 10 µV RMS per channel) plus 2 µV sensor noise; artifacts are blinks and saccades (fields of ocular dipoles at the eye positions), muscle bursts (20–150 Hz noise under a temporal scalp bump), electrode pops (one channel, exponential decay) and drifts (a linear trend under a broad scalp bump), with the artifact amplitude defined as the peak absolute value over channels and samples after filtering; large cortical events are contiguous patches of 3–20 cm^2^ with current densities drawn log-uniformly between 0.1 and 4 nAm/mm^2^, so that events within (*J≤*1) and above (*J >* 1.5) the selected model limit are both present (the limit is a modelling choice: reported maxima are about 1–2 nAm/mm^2^, with some values higher; Murakami & Okada, 2015); only events with a scalp peak of at least 40 µV are simulated, so that every event is large enough to matter for rejection. Each dataset has its own seed, derived from the experiment, cell and replicate. Electrode positions were taken from the BioSemi layouts in simulation and from the standard 10–05 system for the ERP CORE and Siena montages, and placed on each head by its fiducials. Table S13 lists every simulation and analysis parameter.

##### Seizure windows (E7)

Each of the 47 seizures was analysed in a window from 30 min before onset to 15 min after its end (clipped to the file; windows of seizures sharing one of the 41 files can overlap, so some baseline segments enter two windows), resampled to 256 Hz, filtered, average-referenced (the flat reference electrode removed) and cut into 1-s segments. Segment phases were: baseline (*>*2 min before onset or *>*10 min after the end, excluding the surroundings of any other seizure in the same file), pre-ictal (60 s before onset), onset (first 10 s; one seizure shorter than 10 s contributed 5 segments), ictal (remainder) and post-ictal (5 min after the end); a phase with fewer than three segments in a seizure’s window was not scored for that seizure. The primary outcome, fixed before analysis, was the share of onset segments rejected when each rule is tuned, per recording, to reject exactly 10% of that recording’s baseline segments (cut at the 90th percentile of the score-to-threshold ratio), with patients as the unit; the pre-specified hypothesis was that the event-manifold test rejects fewer onset segments than typicality, ±100 µV and autoreject. Because every rule is cut at the matched rate, the “±100 µV” and “150 µV peak-to-peak” comparators in E7 are rankings by maximum absolute amplitude and by peak-to-peak amplitude, not the fixed thresholds; we name them accordingly (at a matched rate, autoreject coincides with the peak-to-peak ranking, which is reported in its place). Secondary analyses (also fixed in advance) restricted segments to those with 30–45 Hz power at or below the recording’s baseline 90th percentile, used the pre-ictal minute as a control, and excluded patient PN10, whose files carry more EEG labels than its documented montage. Three deviations from the plan are reported: the seizure lists contain typographical errors in file names and times, which were corrected by rule (Sections S1.2 and S1.3); in the first analysis seizures sharing a file were pooled, which was corrected before interpretation; and the clinical rather than the electrical onset was used where both are given (one seizure, 6 s apart).

### S2 Supplementary Results

#### S2.1 The geometry of admissibility

##### Remark S1 (chance level of the explained share)

If *z* is spherically symmetric in R*^k^* with *z* ≠0 almost surely (for example, *z∼N*(0*, I_k_*)), so that its direction *z/*||z|| is uniform on the sphere, and *w* is a fixed unit vector, then 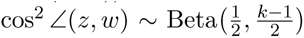. If a dictionary behaved like *m*_eff_ independent directions, the median of the best explained share without an amplitude cap would be the *q* that solves 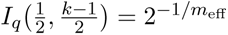, where *I* is the regularised incomplete beta function.

*Proof.* For such *z*, *z/* ||z|| is uniform on the sphere, and its squared projection on a fixed unit vector is 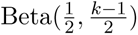. For *m*_eff_ independent directions, the maximum of the squared projections has distribution function 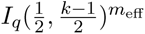, whose median solves the stated equation. Without an amplitude cap, the explained share of the best atom is this maximum; a cap can only lower it.

Real dictionaries are neither independent nor spherically distributed, and real backgrounds need not be spherically symmetric after whitening, so *m*_eff_ is a descriptive summary, not a parameter: it is the number of independent directions that would produce the explained share observed for background. In 29 dimensions, 40 independent directions would already explain a median of 19% of pure noise. The cortical dictionaries behave like 148 (spherical head, 16 electrodes) to 901 (individual head, 128 electrodes) such directions. A dense set of smooth cortical topographies therefore “explains” a substantial part of anything, including artifacts. Whether the gap between brain and non-brain grows with the number of electrodes depends on how fast the admissible topographies fill the sensor space, which is limited by the spatial smoothing of the head.

##### E8 and real data

Figure S5 measures the quantity on which Lemma 1 of the main text turns. In simulation with the individual head, analysed with the same head (a best case), one admissible event explained a median of 0.50 of clean background at 16 electrodes and 0.09 at 128. It explained 0.83 to 0.45 of admissible cortical events, but also 0.70 to 0.24 of blinks and 0.84 to 0.16 of muscle bursts. The gap between brain and non-brain topographies (events minus the mean of the five artifact types) rose from 0.06 at 16 electrodes to 0.20–0.23 at 64–128 for the individual head, and from 0.09 to 0.37–0.39 for the spherical head (Table S6). In simulation, geometry therefore separates brain from most artifacts, and more so with more electrodes. For the individual head, slow drifts are the exception: they are explained about as well as events at every electrode count.

On real ERP CORE segments, by contrast, the explained share was nearly the same for ocular and EOG-quiet segments at matched energy (Figure S5c; medians 0.41 and 0.31 overall), well below the share for simulated events. What separated ocular from quiet segments was amplitude: the fitted event reached the current-density cap in 33% of ocular and 7% of EOG-quiet segments.

For seizures, amplitude did not separate onset from baseline either. In the Siena recordings, the peak amplitude of onset segments (median 114 µV) was only modestly above that of baseline segments (89 µV). 10% of onset segments and 11% of baseline segments exceeded 339 µV, the largest amplitude found for the template head at a 32-channel layout and default constants. That value is a constructive lower bound on the template’s physical maximum, for a layout that only approximates the Siena montage. Segments above it were thus as common in baseline as at onset.

#### S2.2 Loss-based cutoffs

**E3** (60 cells × 60 datasets) measured the error of the averaged ERP for random and stimulus-locked blinks at 75 and 150 µV and 20–500 trials, for absolute thresholds of 50–400 µV and *α* from 10^−8^ to 0.5. A fixed ±100 µV threshold gave the most accurate ERP in most regimes, but 2.8 times the best attainable error with many stimulus-locked 75 µV blinks. ±150 µV was up to 3.0 times worse, and ±75 µV was within 4% of the best everywhere in this design (Figure S6a). Which fixed threshold is safe depends on the amplitude and timing of the artifacts, that is, on *A*. For the main pair, the calibrated rules were never far from the best: at most 1.08 times the best error for the event-manifold test and 1.09 for typicality, and up to 1.11 for the fsaverage pair.

**P3 epochs of the uncorrected recordings (E4)**

For the P3 paradigm, every rule was also applied to stimulus-locked epochs (−200 to 800 ms, baseline −200 to 0 ms). We computed three quantities:

- the P3 effect at Pz (target minus non-target mean amplitude, 300–600 ms);
- its SME;
- the deviation from the EOG-quiet reference: the RMS, over channels and time, of the difference between the average of retained trials and the average of EOG-quiet trials, per condition.

The variance-based criterion of Proposition 5 of the main text pointed one way and the EOG-referenced deviation the other (Figure S6b).

- No rejection, the FASTER-type criterion and the potato gave the smallest SME (0.97 relative to no rejection for the FASTER-type criterion). They also gave the largest deviation from the EOG-quiet reference average (3.46 µV without rejection).
- Rejecting more reduced the deviation, to 2.34 µV with ±100 µV and to 2.28 µV with the event-manifold test, which rejected 66% of P3 epochs. The cost was a larger SME: 1.44 times that of no rejection for the event-manifold test, 1.70 for typicality.

The deviation is defined only for the 17 participants with at least five EOG-quiet epochs per condition. The SME ratio is defined for the participants left with at least two trials per condition: 38 for the event-manifold test, 39 for typicality and 35 for ±100 µV. The event-manifold test left a median of 13 of 40 target trials. Restricted to the 17 participants with a reference, the pattern was the same: SME ratio 1.33 for the event-manifold test, 1.41 for typicality and 1.00 for the FASTER-type criterion. The deviation is measured against an EOG-selected reference average, which can also differ for reasons of trial selection. It is therefore an indicator of ocular contamination, not an estimate of its bias. E9 repeats the SME comparison on ICA-corrected epochs, with ERP CORE’s own rejection as reference (main text, Section 4.4).

## S3 Supplementary Tables

**Table S1:**
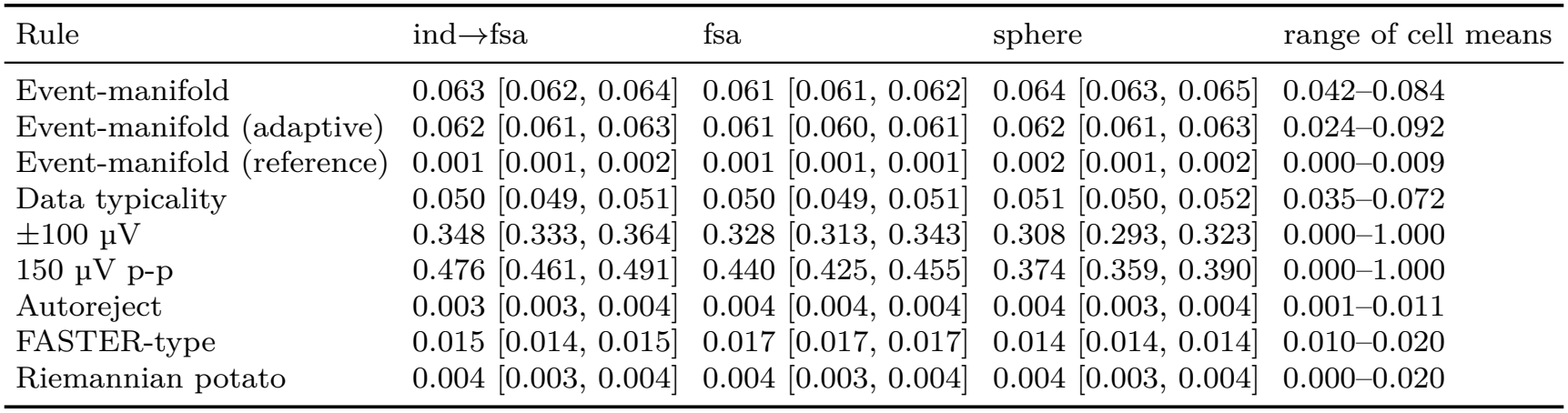
E1: clean false rejection, mean [95% CI] over datasets, by head pair (nominal 0.05 for derived rules), and the range of the 243 cell means.

| Rule | ind→fsa | fsa | sphere | range of cell means |
|---|---|---|---|---|
| Event-manifold | 0.063 [0.062, 0.064] | 0.061 [0.061, 0.062] | 0.064 [0.063, 0.065] | 0.042–0.084 |
| Event-manifold (adaptive) | 0.062 [0.061, 0.063] | 0.061 [0.060, 0.061] | 0.062 [0.061, 0.063] | 0.024–0.092 |
| Event-manifold (reference) | 0.001 [0.001, 0.002] | 0.001 [0.001, 0.001] | 0.002 [0.001, 0.002] | 0.000–0.009 |
| Data typicality | 0.050 [0.049, 0.051] | 0.050 [0.049, 0.051] | 0.051 [0.050, 0.052] | 0.035–0.072 |
| ±100 µV | 0.348 [0.333, 0.364] | 0.328 [0.313, 0.343] | 0.308 [0.293, 0.323] | 0.000–1.000 |
| 150 µV p-p | 0.476 [0.461, 0.491] | 0.440 [0.425, 0.455] | 0.374 [0.359, 0.390] | 0.000–1.000 |
| Autoreject | 0.003 [0.003, 0.004] | 0.004 [0.004, 0.004] | 0.004 [0.003, 0.004] | 0.001–0.011 |
| FASTER-type | 0.015 [0.014, 0.015] | 0.017 [0.017, 0.017] | 0.014 [0.014, 0.014] | 0.010–0.020 |
| Riemannian potato | 0.004 [0.003, 0.004] | 0.004 [0.003, 0.004] | 0.004 [0.003, 0.004] | 0.000–0.020 |

**Table S2:** E2: artifact recall, retention of large cortical events by current density, and false rejection, by head pair (means over datasets). Three false-rejection estimands are shown. “Bg-only” is the rejected share of epochs with neither an artifact nor a simulated large cortical event. “Admissible” adds the artifact-free epochs whose large event is model-admissible (J ≤1 nAm/mm^2^). “Artifact-free” is the rejected share of every epoch without an artifact, Σ_i_(1−*K_i_*)(1−*A_i_*)*/*Σ_i_(1−*A_i_*), and also counts artifact-free epochs whose event exceeds the admissible current density (15% of epochs carry a large event, *J* log-uniform on 0.1–4 nAm/mm^2^). The rejection of model-admissible events alone is one minus the “kept, *J ≤* 1” column. Columns “kept, *J≤*1” and “kept, *J >*1.5”: events within and above the selected model limit of current density (a modelling choice, not a biological impossibility). Ablations and variants: adaptive, epoch-adaptive background scale; reference, the empirically conservative reference variant with a *χ_k_*_-1_^2^ threshold (not a proven bound; Supplementary Section S1.4); physical extremeness, distance to the ellipsoid of physiologically extreme fields in sensor-noise units; physical typicality, typicality under a physically shaped covariance.

| Rule | pair | recall | kept, J≤1 | kept, J>1.5 | FR, bg-only | FR, admissible | FR, artifact-free |
|---|---|---|---|---|---|---|---|
| Event-manifold | ind_tpl | 0.953 | 0.812 | 0.200 | 0.021 | 0.029 | 0.105 |
| Event-manifold | fsa | 0.959 | 0.933 | 0.250 | 0.021 | 0.024 | 0.082 |
| Event-manifold | ind | 0.974 | 0.937 | 0.328 | 0.021 | 0.023 | 0.082 |
| Event-manifold | sph | 0.964 | 0.916 | 0.156 | 0.020 | 0.026 | 0.072 |
| Event-manifold | sph_mm | 0.975 | 0.842 | 0.075 | 0.019 | 0.032 | 0.088 |
| Event-manifold | fsa_sph | 0.976 | 0.684 | 0.087 | 0.023 | 0.040 | 0.120 |
| Event-manifold (adaptive) | ind_tpl | 0.828 | 0.714 | 0.160 | 0.084 | 0.093 | 0.168 |
| Event-manifold (adaptive) | fsa | 0.860 | 0.878 | 0.222 | 0.085 | 0.088 | 0.143 |
| Event-manifold (adaptive) | ind | 0.907 | 0.881 | 0.284 | 0.082 | 0.084 | 0.141 |
| Event-manifold (adaptive) | sph | 0.903 | 0.844 | 0.132 | 0.084 | 0.091 | 0.135 |
| Event-manifold (adaptive) | sph_mm | 0.917 | 0.755 | 0.055 | 0.089 | 0.103 | 0.156 |
| Event-manifold (adaptive) | fsa_sph | 0.913 | 0.601 | 0.065 | 0.091 | 0.109 | 0.185 |
| Event-manifold (reference) | ind_tpl | 0.862 | 0.940 | 0.303 | 0.000 | 0.003 | 0.068 |
| Event-manifold (reference) | fsa | 0.867 | 0.996 | 0.354 | 0.000 | 0.000 | 0.049 |
| Event-manifold (reference) | ind | 0.894 | 0.997 | 0.438 | 0.000 | 0.000 | 0.048 |
| Event-manifold (reference) | sph | 0.877 | 0.995 | 0.238 | 0.000 | 0.001 | 0.040 |
| Event-manifold (reference) | sph_mm | 0.898 | 0.952 | 0.138 | 0.000 | 0.005 | 0.056 |
| Event-manifold (reference) | fsa_sph | 0.895 | 0.842 | 0.154 | 0.000 | 0.009 | 0.082 |
| Physical extremeness | ind_tpl | 0.284 | 1.000 | 0.883 | 0.000 | 0.000 | 0.010 |
| Physical extremeness | fsa | 0.287 | 1.000 | 0.893 | 0.000 | 0.000 | 0.008 |
| Physical extremeness | ind | 0.297 | 1.000 | 0.949 | 0.000 | 0.000 | 0.004 |
| Physical extremeness | sph | 0.167 | 1.000 | 0.657 | 0.000 | 0.000 | 0.016 |
| Physical extremeness | sph_mm | 0.181 | 1.000 | 0.685 | 0.000 | 0.000 | 0.015 |
| Physical extremeness | fsa_sph | 0.149 | 1.000 | 0.995 | 0.000 | 0.000 | 0.000 |
| Physical typicality | ind_tpl | 0.999 | 0.166 | 0.033 | 0.181 | 0.211 | 0.294 |
| Physical typicality | fsa | 0.999 | 0.193 | 0.012 | 0.041 | 0.086 | 0.175 |
| Physical typicality | ind | 0.997 | 0.262 | 0.029 | 0.038 | 0.069 | 0.168 |
| Physical typicality | sph | 0.995 | 0.122 | 0.000 | 0.024 | 0.099 | 0.159 |
| Physical typicality | sph_mm | 1.000 | 0.068 | 0.000 | 0.053 | 0.130 | 0.190 |
| Physical typicality | fsa_sph | 1.000 | 0.093 | 0.003 | 0.207 | 0.247 | 0.320 |
| Data typicality | ind_tpl | 0.991 | 0.243 | 0.025 | 0.019 | 0.053 | 0.154 |
| Data typicality | fsa | 0.993 | 0.195 | 0.011 | 0.020 | 0.066 | 0.157 |
| Data typicality | ind | 0.994 | 0.253 | 0.027 | 0.021 | 0.053 | 0.154 |
| Data typicality | sph | 0.988 | 0.119 | 0.000 | 0.018 | 0.093 | 0.154 |
| Data typicality | sph_mm | 0.991 | 0.073 | 0.000 | 0.017 | 0.097 | 0.159 |
| Data typicality | fsa_sph | 0.991 | 0.198 | 0.014 | 0.019 | 0.064 | 0.153 |
| Data typicality (adaptive) | ind_tpl | 0.970 | 0.175 | 0.017 | 0.075 | 0.109 | 0.205 |
| Data typicality (adaptive) | fsa | 0.968 | 0.135 | 0.008 | 0.078 | 0.124 | 0.210 |
| Data typicality (adaptive) | ind | 0.972 | 0.182 | 0.016 | 0.076 | 0.109 | 0.205 |
| Data typicality (adaptive) | sph | 0.960 | 0.081 | 0.000 | 0.074 | 0.148 | 0.205 |
| Data typicality (adaptive) | sph_mm | 0.965 | 0.043 | 0.000 | 0.075 | 0.152 | 0.210 |
| Data typicality (adaptive) | fsa_sph | 0.967 | 0.138 | 0.011 | 0.077 | 0.122 | 0.206 |
| ±100 µV | ind_tpl | 0.641 | 0.889 | 0.271 | 0.000 | 0.005 | 0.076 |
| ±100 µV | fsa | 0.642 | 0.813 | 0.141 | 0.000 | 0.011 | 0.088 |
| ±100 µV | ind | 0.638 | 0.889 | 0.271 | 0.000 | 0.005 | 0.075 |
| ±100 µV | sph | 0.650 | 0.526 | 0.003 | 0.000 | 0.042 | 0.105 |
| ±100 µV | sph_mm | 0.647 | 0.537 | 0.002 | 0.000 | 0.041 | 0.106 |
| ±100 µV | fsa_sph | 0.646 | 0.812 | 0.148 | 0.000 | 0.011 | 0.084 |
| ±75 µV | ind_tpl | 0.744 | 0.684 | 0.133 | 0.000 | 0.014 | 0.102 |
| ±75 µV | fsa | 0.740 | 0.603 | 0.064 | 0.000 | 0.023 | 0.110 |
| ±75 µV | ind | 0.742 | 0.690 | 0.145 | 0.000 | 0.013 | 0.100 |
| ±75 µV | sph | 0.741 | 0.352 | 0.000 | 0.000 | 0.057 | 0.120 |
| ±75 µV | sph_mm | 0.739 | 0.369 | 0.001 | 0.000 | 0.056 | 0.120 |
| ±75 µV | fsa_sph | 0.740 | 0.604 | 0.065 | 0.000 | 0.023 | 0.107 |
| 150 µV p-p | ind_tpl | 0.628 | 0.889 | 0.274 | 0.000 | 0.005 | 0.075 |
| 150 µV p-p | fsa | 0.619 | 0.816 | 0.147 | 0.000 | 0.010 | 0.087 |
| 150 µV p-p | ind | 0.624 | 0.888 | 0.275 | 0.000 | 0.005 | 0.075 |
| 150 µV p-p | sph | 0.634 | 0.533 | 0.003 | 0.000 | 0.041 | 0.104 |
| 150 µV p-p | sph_mm | 0.626 | 0.542 | 0.002 | 0.000 | 0.041 | 0.105 |
| 150 µV p-p | fsa_sph | 0.617 | 0.815 | 0.150 | 0.000 | 0.011 | 0.084 |
| Autoreject | ind_tpl | 0.462 | 0.903 | 0.485 | 0.004 | 0.008 | 0.055 |
| Autoreject | fsa | 0.489 | 0.843 | 0.316 | 0.006 | 0.015 | 0.074 |
| Autoreject | ind | 0.459 | 0.906 | 0.473 | 0.004 | 0.008 | 0.058 |
| Autoreject | sph | 0.450 | 0.721 | 0.092 | 0.010 | 0.033 | 0.087 |
| Autoreject | sph_mm | 0.448 | 0.727 | 0.084 | 0.009 | 0.031 | 0.088 |
| Autoreject | fsa_sph | 0.493 | 0.846 | 0.314 | 0.006 | 0.014 | 0.071 |
| FASTER-type | ind_tpl | 0.147 | 0.993 | 0.707 | 0.003 | 0.003 | 0.025 |
| FASTER-type | fsa | 0.139 | 0.985 | 0.641 | 0.004 | 0.005 | 0.029 |
| FASTER-type | ind | 0.149 | 0.994 | 0.710 | 0.003 | 0.003 | 0.026 |
| FASTER-type | sph | 0.130 | 0.974 | 0.460 | 0.003 | 0.005 | 0.030 |
| FASTER-type | sph_mm | 0.133 | 0.979 | 0.460 | 0.003 | 0.004 | 0.031 |
| FASTER-type | fsa_sph | 0.138 | 0.988 | 0.620 | 0.004 | 0.004 | 0.029 |
| Riemannian potato | ind_tpl | 0.214 | 0.996 | 0.855 | 0.000 | 0.000 | 0.011 |
| Riemannian potato | fsa | 0.192 | 0.994 | 0.812 | 0.000 | 0.000 | 0.013 |
| Riemannian potato | ind | 0.206 | 0.996 | 0.872 | 0.000 | 0.000 | 0.010 |
| Riemannian potato | sph | 0.160 | 0.931 | 0.470 | 0.000 | 0.005 | 0.031 |
| Riemannian potato | sph_mm | 0.182 | 0.921 | 0.439 | 0.000 | 0.006 | 0.034 |
| Riemannian potato | fsa_sph | 0.183 | 0.995 | 0.822 | 0.000 | 0.000 | 0.012 |

**Table S3:** E5: one-at-a-time sensitivity of the event-manifold test (individual head, template analysis; 40 datasets per cell). “scale=epoch” estimates the background level per epoch from its quietest samples. FR, bg-only: false rejection of epochs with neither an artifact nor a large cortical event. Kept, *J≤*1 and *J >*1.5: large cortical events within and above the selected model limit of current density.

| Background: setting | FR, bg-only | recall | kept, J≤1 | kept, J>1.5 |
|---|---|---|---|---|
| drift: J_max=0.5 | 0.141 | 0.954 | 0.742 | 0.167 |
| drift: J_max=2 | 0.140 | 0.951 | 0.719 | 0.219 |
| drift: K=2 | 0.124 | 0.873 | 0.834 | 0.247 |
| drift: a_max=10 | 0.141 | 0.953 | 0.715 | 0.214 |
| drift: a_max=40 | 0.152 | 0.924 | 0.836 | 0.205 |
| drift: a_max=5 | 0.131 | 0.967 | 0.715 | 0.082 |
| drift: default | 0.148 | 0.935 | 0.740 | 0.176 |
| drift: keep_frac=0.5 | 0.160 | 0.946 | 0.678 | 0.176 |
| drift: keep_frac=0.9 | 0.174 | 0.944 | 0.812 | 0.181 |
| drift: scale=epoch q.10 | 0.107 | 0.806 | 0.691 | 0.112 |
| drift: scale=epoch q.25 | 0.094 | 0.753 | 0.753 | 0.130 |
| stationary: J_max=0.5 | 0.003 | 0.946 | 0.919 | 0.165 |
| stationary: J_max=2 | 0.002 | 0.937 | 0.902 | 0.325 |
| stationary: K=2 | 0.006 | 0.894 | 0.945 | 0.334 |
| stationary: a_max=10 | 0.002 | 0.961 | 0.912 | 0.192 |
| stationary: a_max=40 | 0.003 | 0.913 | 0.857 | 0.269 |
| stationary: a_max=5 | 0.000 | 0.977 | 0.888 | 0.182 |
| stationary: default | 0.002 | 0.937 | 0.899 | 0.269 |
| stationary: keep_frac=0.5 | 0.002 | 0.941 | 0.891 | 0.253 |
| stationary: keep_frac=0.9 | 0.007 | 0.957 | 0.878 | 0.251 |
| stationary: scale=epoch q.10 | 0.064 | 0.812 | 0.735 | 0.212 |
| stationary: scale=epoch q.25 | 0.058 | 0.748 | 0.771 | 0.166 |

**Table S4:** E6: realistic backgrounds (two head pairs, three montages, 50/200 trials; 30 datasets per cell). FR, bg-only: false rejection of epochs with neither an artifact nor a large cortical event; FR, artifact-free: of all epochs without an artifact (10% of epochs carry a large event; Supplementary Table S2 defines the estimands).

| Rule | background | FR, bg-only | FR, artifact-free | recall | kept, J≤1 |
|---|---|---|---|---|---|
| Event-manifold | stationary | 0.008 | 0.053 | 0.949 | 0.928 |
| Event-manifold | alpha | 0.044 | 0.088 | 0.967 | 0.891 |
| Event-manifold | drift | 0.174 | 0.212 | 0.942 | 0.731 |
| Event-manifold | drift+alpha | 0.183 | 0.225 | 0.957 | 0.725 |
| Event-manifold (adaptive) | stationary | 0.070 | 0.116 | 0.797 | 0.852 |
| Event-manifold (adaptive) | alpha | 0.111 | 0.156 | 0.819 | 0.803 |
| Event-manifold (adaptive) | drift | 0.091 | 0.136 | 0.796 | 0.815 |
| Event-manifold (adaptive) | drift+alpha | 0.138 | 0.185 | 0.818 | 0.747 |
| Event-manifold (K=2) | stationary | 0.011 | 0.045 | 0.868 | 0.937 |
| Event-manifold (K=2) | alpha | 0.035 | 0.068 | 0.890 | 0.923 |
| Event-manifold (K=2) | drift | 0.142 | 0.172 | 0.858 | 0.790 |
| Event-manifold (K=2) | drift+alpha | 0.143 | 0.175 | 0.888 | 0.816 |
| Data typicality | stationary | 0.006 | 0.097 | 1.000 | 0.229 |
| Data typicality | alpha | 0.067 | 0.154 | 1.000 | 0.154 |
| Data typicality | drift | 0.205 | 0.278 | 1.000 | 0.172 |
| Data typicality | drift+alpha | 0.236 | 0.312 | 1.000 | 0.085 |
| ±100 µV | stationary | 0.000 | 0.054 | 0.175 | 0.834 |
| ±100 µV | alpha | 0.024 | 0.076 | 0.132 | 0.829 |
| ±100 µV | drift | 0.000 | 0.055 | 0.162 | 0.816 |
| ±100 µV | drift+alpha | 0.026 | 0.080 | 0.145 | 0.840 |
| Autoreject | stationary | 0.001 | 0.051 | 0.442 | 0.808 |
| Autoreject | alpha | 0.035 | 0.090 | 0.567 | 0.760 |
| Autoreject | drift | 0.035 | 0.091 | 0.554 | 0.704 |
| Autoreject | drift+alpha | 0.073 | 0.132 | 0.634 | 0.664 |
| FASTER-type | stationary | 0.000 | 0.022 | 0.275 | 0.994 |
| FASTER-type | alpha | 0.013 | 0.023 | 0.223 | 0.977 |
| FASTER-type | drift | 0.001 | 0.016 | 0.252 | 0.995 |
| FASTER-type | drift+alpha | 0.012 | 0.021 | 0.219 | 0.989 |
| Riemannian potato | stationary | 0.000 | 0.003 | 0.135 | 0.996 |
| Riemannian potato | alpha | 0.008 | 0.012 | 0.106 | 0.980 |
| Riemannian potato | drift | 0.004 | 0.005 | 0.013 | 0.997 |
| Riemannian potato | drift+alpha | 0.007 | 0.008 | 0.019 | 0.992 |

**Table S5:** E7: paired comparisons over patients at matched 10% baseline rejection, for onset, ictal and pre-ictal segments, and for onset and ictal segments with high-frequency (30–45 Hz) power at or below the recording’s baseline 90th percentile. EM: event-manifold test. Positive differences: the event-manifold test rejected more.

| Phase | rule | rule rejected | EM rejected | EM − rule [95% CI] | p |
|---|---|---|---|---|---|
| onset | Data typicality | 0.255 | 0.255 | +0.000 [−0.014, +0.014] | 0.93 |
| onset | Max-amplitude rank | 0.212 | 0.255 | +0.043 [−0.008, +0.104] | 0.19 |
| onset | Peak-to-peak rank | 0.222 | 0.255 | +0.033 [−0.008, +0.081] | 0.26 |
| onset | FASTER-type rank | 0.221 | 0.255 | +0.034 [−0.026, +0.095] | 0.26 |
| onset | Potato-distance rank | 0.266 | 0.255 | −0.011 [−0.045, +0.022] | 0.44 |
| ictal | Data typicality | 0.455 | 0.451 | −0.004 [−0.018, +0.008] | 0.59 |
| ictal | Max-amplitude rank | 0.373 | 0.451 | +0.077 [−0.002, +0.173] | 0.17 |
| ictal | Peak-to-peak rank | 0.384 | 0.451 | +0.067 [−0.003, +0.153] | 0.28 |
| ictal | FASTER-type rank | 0.454 | 0.451 | −0.003 [−0.095, +0.089] | 0.94 |
| ictal | Potato-distance rank | 0.521 | 0.451 | −0.070 [−0.139, −0.014] | 0.04 |
| pre | Data typicality | 0.068 | 0.071 | +0.003 [−0.001, +0.007] | 0.31 |
| pre | Max-amplitude rank | 0.085 | 0.071 | −0.014 [−0.037, +0.004] | 0.16 |
| pre | Peak-to-peak rank | 0.088 | 0.071 | −0.017 [−0.046, +0.007] | 0.16 |
| pre | FASTER-type rank | 0.092 | 0.071 | −0.022 [−0.046, −0.000] | 0.11 |
| pre | Potato-distance rank | 0.086 | 0.071 | −0.015 [−0.038, +0.007] | 0.20 |
| onset, low 30–45 Hz | Data typicality | 0.163 | 0.159 | −0.004 [−0.021, +0.013] | 0.50 |
| onset, low 30–45 Hz | Max-amplitude rank | 0.130 | 0.159 | +0.029 [−0.021, +0.087] | 0.47 |
| onset, low 30–45 Hz | Peak-to-peak rank | 0.130 | 0.159 | +0.029 [−0.013, +0.080] | 0.58 |
| onset, low 30–45 Hz | FASTER-type rank | 0.140 | 0.159 | +0.019 [−0.034, +0.072] | 0.44 |
| onset, low 30–45 Hz | Potato-distance rank | 0.170 | 0.159 | −0.011 [−0.042, +0.017] | 0.44 |
| ictal, low 30–45 Hz | Data typicality | 0.213 | 0.206 | −0.007 [−0.022, +0.006] | 0.50 |
| ictal, low 30–45 Hz | Max-amplitude rank | 0.168 | 0.206 | +0.038 [−0.057, +0.158] | 0.79 |
| ictal, low 30–45 Hz | Peak-to-peak rank | 0.184 | 0.206 | +0.022 [−0.070, +0.135] | 0.88 |
| ictal, low 30–45 Hz | FASTER-type rank | 0.253 | 0.206 | −0.047 [−0.141, +0.064] | 0.09 |
| ictal, low 30–45 Hz | Potato-distance rank | 0.291 | 0.206 | −0.085 [−0.160, −0.021] | 0.05 |

**Table S6:** E8: median share of the whitened peak energy explained by the best single admissible event, by head, sample type and number of electrodes (three datasets per condition; artifacts at 100 µV).

| Head, sample type | 16 el. | 32 el. | 64 el. | 128 el. |
|---|---|---|---|---|
| individual, background | 0.50 | 0.30 | 0.16 | 0.09 |
| individual, blink | 0.70 | 0.47 | 0.25 | 0.24 |
| individual, drift | 0.85 | 0.73 | 0.56 | 0.44 |
| individual, event J≤1 | 0.83 | 0.74 | 0.58 | 0.45 |
| individual, event J>1.5 | 0.82 | 0.78 | 0.71 | 0.69 |
| individual, muscle | 0.84 | 0.65 | 0.28 | 0.16 |
| individual, pop | 0.83 | 0.68 | 0.41 | 0.18 |
| individual, saccade | 0.59 | 0.34 | 0.30 | 0.21 |
| sphere, background | 0.45 | 0.27 | 0.15 | 0.08 |
| sphere, blink | 0.86 | 0.67 | 0.30 | 0.17 |
| sphere, drift | 0.87 | 0.61 | 0.37 | 0.24 |
| sphere, event J≤1 | 0.89 | 0.86 | 0.74 | 0.61 |
| sphere, event J>1.5 | 0.91 | 0.93 | 0.88 | 0.86 |
| sphere, muscle | 0.85 | 0.76 | 0.41 | 0.21 |
| sphere, pop | 0.88 | 0.77 | 0.56 | 0.33 |
| sphere, saccade | 0.50 | 0.38 | 0.20 | 0.14 |

**Table S7:** E4: rejection by paradigm, mean [95% bootstrap percentile CI, 4000 resamples of participants] over 40 participants (no bad-channel step).

| Rule | task | all | ocular recall | EOG-quiet rejected |
|---|---|---|---|---|
| Event-manifold | P3 | 0.543 [0.497, 0.589] | 0.783 [0.747, 0.817] | 0.123 [0.076, 0.172] |
| Event-manifold | N170 | 0.548 [0.499, 0.597] | 0.770 [0.728, 0.810] | 0.118 [0.078, 0.166] |
| Event-manifold | MMN | 0.413 [0.371, 0.454] | 0.736 [0.694, 0.778] | 0.108 [0.081, 0.136] |
| Event-manifold (adaptive) | P3 | 0.578 [0.531, 0.623] | 0.781 [0.745, 0.817] | 0.249 [0.177, 0.329] |
| Event-manifold (adaptive) | N170 | 0.582 [0.533, 0.631] | 0.765 [0.724, 0.805] | 0.304 [0.232, 0.385] |
| Event-manifold (adaptive) | MMN | 0.419 [0.374, 0.465] | 0.691 [0.638, 0.741] | 0.193 [0.156, 0.229] |
| Event-manifold (K=2) | P3 | 0.490 [0.439, 0.541] | 0.720 [0.673, 0.762] | 0.109 [0.060, 0.169] |
| Event-manifold (K=2) | N170 | 0.500 [0.445, 0.553] | 0.703 [0.654, 0.751] | 0.103 [0.063, 0.151] |
| Event-manifold (K=2) | MMN | 0.367 [0.326, 0.409] | 0.661 [0.607, 0.712] | 0.095 [0.067, 0.127] |
| Event-manifold (reference) | P3 | 0.396 [0.340, 0.451] | 0.624 [0.565, 0.683] | 0.054 [0.021, 0.100] |
| Event-manifold (reference) | N170 | 0.387 [0.333, 0.439] | 0.581 [0.521, 0.642] | 0.059 [0.023, 0.105] |
| Event-manifold (reference) | MMN | 0.278 [0.235, 0.320] | 0.569 [0.504, 0.631] | 0.032 [0.015, 0.053] |
| Data typicality | P3 | 0.618 [0.578, 0.660] | 0.860 [0.839, 0.883] | 0.200 [0.142, 0.263] |
| Data typicality | N170 | 0.614 [0.570, 0.659] | 0.837 [0.805, 0.868] | 0.145 [0.104, 0.193] |
| Data typicality | MMN | 0.482 [0.440, 0.524] | 0.833 [0.797, 0.865] | 0.131 [0.101, 0.160] |
| ±100 µV | P3 | 0.368 [0.293, 0.444] | 0.572 [0.490, 0.650] | 0.020 [0.001, 0.052] |
| ±100 µV | N170 | 0.410 [0.332, 0.488] | 0.600 [0.516, 0.677] | 0.008 [0.000, 0.021] |
| ±100 µV | MMN | 0.228 [0.171, 0.287] | 0.452 [0.373, 0.531] | 0.006 [0.001, 0.015] |
| ±75 µV | P3 | 0.452 [0.383, 0.522] | 0.713 [0.658, 0.765] | 0.035 [0.001, 0.093] |
| ±75 µV | N170 | 0.491 [0.420, 0.561] | 0.734 [0.670, 0.789] | 0.031 [0.002, 0.073] |
| ±75 µV | MMN | 0.302 [0.242, 0.366] | 0.609 [0.534, 0.680] | 0.020 [0.002, 0.048] |
| 150 µV p-p | P3 | 0.348 [0.270, 0.429] | 0.524 [0.434, 0.608] | 0.027 [0.001, 0.074] |
| 150 µV p-p | N170 | 0.381 [0.298, 0.465] | 0.539 [0.444, 0.627] | 0.008 [0.000, 0.021] |
| 150 µV p-p | MMN | 0.208 [0.151, 0.270] | 0.397 [0.313, 0.479] | 0.009 [0.001, 0.022] |
| Autoreject | P3 | 0.445 [0.373, 0.519] | 0.684 [0.619, 0.748] | 0.048 [0.015, 0.091] |
| Autoreject | N170 | 0.530 [0.462, 0.600] | 0.765 [0.712, 0.817] | 0.073 [0.031, 0.122] |
| Autoreject | MMN | 0.314 [0.256, 0.373] | 0.630 [0.551, 0.703] | 0.014 [0.004, 0.029] |
| FASTER-type | P3 | 0.028 [0.025, 0.031] | 0.059 [0.044, 0.077] | 0.004 [0.000, 0.010] |
| FASTER-type | N170 | 0.025 [0.022, 0.028] | 0.048 [0.035, 0.065] | 0.004 [0.000, 0.010] |
| FASTER-type | MMN | 0.029 [0.026, 0.031] | 0.083 [0.064, 0.106] | 0.003 [0.000, 0.009] |
| Riemannian potato | P3 | 0.049 [0.041, 0.058] | 0.109 [0.078, 0.147] | 0.012 [0.001, 0.028] |
| Riemannian potato | N170 | 0.039 [0.031, 0.048] | 0.086 [0.057, 0.127] | 0.014 [0.001, 0.037] |
| Riemannian potato | MMN | 0.038 [0.031, 0.046] | 0.109 [0.074, 0.150] | 0.009 [0.002, 0.018] |

**Table S8:** E4: rejection of EOG-quiet segments, conditional on eligibility. Of 120 recordings, 97 contain at least one EOG-quiet segment and 23 contain none; 16 contain 1–4 (so 39 have fewer than five). Rows restrict to recordings with at least the stated number of EOG-quiet segments. Recordings come from fewer participants, because one participant can contribute up to three paradigms. Mean: unweighted mean over recordings, with a participant-clustered bootstrap percentile CI (4000 resamples of participants, each bringing all of their eligible recordings; bounded to [0, 1]). pooled: total rejected EOG-quiet segments over total EOG-quiet segments. Primary analysis (no bad-channel step).

| Rule | min. quiet segments | recordings (participants) | mean [95% CI] | pooled |
|---|---|---|---|---|
| Event-manifold | ≥1 | 97 (36) | 0.116 [0.092, 0.140] | 0.130 |
| Event-manifold | ≥5 | 81 (31) | 0.129 [0.104, 0.154] | 0.131 |
| Event-manifold | ≥10 | 66 (28) | 0.132 [0.105, 0.159] | 0.132 |
| Event-manifold | ≥20 | 45 (24) | 0.117 [0.092, 0.142] | 0.128 |
| Data typicality | ≥1 | 97 (36) | 0.158 [0.128, 0.189] | 0.172 |
| Data typicality | ≥5 | 81 (31) | 0.171 [0.141, 0.199] | 0.173 |
| Data typicality | ≥10 | 66 (28) | 0.170 [0.137, 0.201] | 0.173 |
| Data typicality | ≥20 | 45 (24) | 0.162 [0.130, 0.194] | 0.172 |
| ±100 µV | ≥1 | 97 (36) | 0.011 [0.002, 0.024] | 0.008 |
| ±100 µV | ≥5 | 81 (31) | 0.013 [0.003, 0.028] | 0.008 |
| ±100 µV | ≥10 | 66 (28) | 0.013 [0.001, 0.032] | 0.007 |
| ±100 µV | ≥20 | 45 (24) | 0.004 [0.001, 0.007] | 0.003 |
| 150 µV p-p | ≥1 | 97 (36) | 0.014 [0.003, 0.032] | 0.012 |
| 150 µV p-p | ≥5 | 81 (31) | 0.017 [0.004, 0.038] | 0.012 |
| 150 µV p-p | ≥10 | 66 (28) | 0.018 [0.002, 0.044] | 0.012 |
| 150 µV p-p | ≥20 | 45 (24) | 0.006 [0.001, 0.013] | 0.006 |
| FASTER-type | ≥1 | 97 (36) | 0.004 [0.001, 0.007] | 0.003 |
| FASTER-type | ≥5 | 81 (31) | 0.004 [0.002, 0.008] | 0.003 |
| FASTER-type | ≥10 | 66 (28) | 0.005 [0.002, 0.010] | 0.004 |
| FASTER-type | ≥20 | 45 (24) | 0.003 [0.001, 0.005] | 0.003 |
| Riemannian potato | ≥1 | 97 (36) | 0.012 [0.005, 0.020] | 0.007 |
| Riemannian potato | ≥5 | 81 (31) | 0.010 [0.004, 0.017] | 0.007 |
| Riemannian potato | ≥10 | 66 (28) | 0.006 [0.003, 0.009] | 0.006 |
| Riemannian potato | ≥20 | 45 (24) | 0.007 [0.003, 0.010] | 0.006 |

**Table S9:**
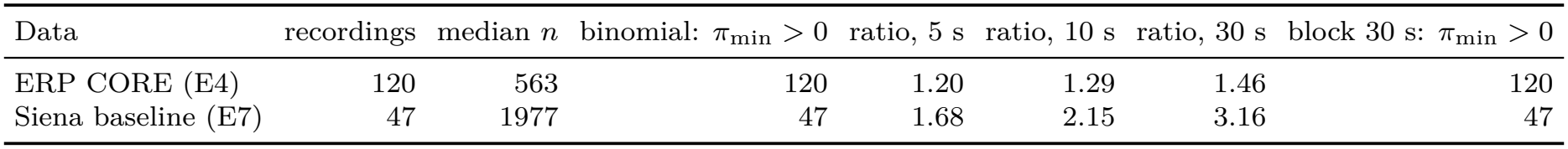
Sampling uncertainty of the observed rejection share *P* (*R*) of the event-manifold test (nominal 0.05), per recording. Binomial: Wilson 95% interval, which assumes independent segments and a fixed threshold. Block: moving-block bootstrap over 1-s segments in time order (blocks of 5, 10 and 30 segments, 1000 resamples, percentile intervals; the rule’s threshold held fixed; Siena baseline segments exclude the surroundings of seizures, so a block can span such a gap). Ratio: median over recordings of block-interval width over binomial width. *π*_min_ *>* 0: recordings whose lower limit for *P* (*R*) exceeds *α*, so that even at that limit the nominal claim requires a positive contaminated share (refutation corollary, Section 2; refuted under any bound *λ* below the corresponding *π*_min_). For a rule whose threshold is re-estimated inside every resample (a robust-*z* cut, median + 3.5 scaled MAD, on the stored E4 scores), the 10-s block interval was 1.34 times the binomial width (paper/block_uncertainty.py).

| Data | recordings | median *n* | binomial: *π*<sub>min</sub> > 0 | ratio, 5 s | ratio, 10 s | ratio, 30 s | block 30 s: *π*<sub>min</sub> > 0 |
|---|---|---|---|---|---|---|---|
| ERP CORE (E4) | 120 | 563 | 120 | 1.20 | 1.29 | 1.46 | 120 |
| Siena baseline (E7) | 47 | 1977 | 47 | 1.68 | 2.15 | 3.16 | 47 |

**Table S10:** Event dictionary with every atom inside the admissible set versus the operational dictionary. The operational dictionary (all reported results) grows each patch until it reaches its target area, so atoms exceed their target by at most one source; over all 7928 centres of the individual head the largest realised areas were 2.84, 5.80, 10.85 and 20.95 cm^2^ for targets of 2, 5, 10 and 20 cm^2^. Only the 20 cm^2^ atoms can exceed *a*_max_ = 20 cm^2^ and so lie outside *S*; the smaller atoms are within it. The capped dictionary trims trailing sources only from atoms whose area exceeds *a*_max_ (median realised area of the trimmed 20 cm^2^ atoms 19.88 cm^2^) and leaves all others unchanged, so every atom lies in *S*. On the spherical head the 20 cm^2^ atoms are exactly 20 cm^2^ and the two dictionaries are identical, so no comparison is needed there. Both dictionaries were applied to the same simulated datasets (every E2 cell of the individual→individual pair, two replicates; 120 datasets), with the null and threshold recomputed for each. Means over datasets; paired difference with bootstrap CI over datasets. The decision changed for 0.11% of epochs (in 8 of 120 datasets). For the main pair (individual head analysed with the template; the same cells, 120 datasets, run later on the cluster) the decision changed for 0.04% of epochs (in 3 datasets); the largest operational 20 cm^2^ atom of the template is 20.47 cm^2^. (paper/strict_dictionary_check.py).

| Head | outcome | operational | capped | capped − operational [95% CI] |
|---|---|---|---|---|
| individual | FR, bg-only | 0.022 | 0.022 | 0.000 [0.000, 0.000] |
| individual | FR, admissible | 0.023 | 0.023 | 0.000 [0.000, 0.000] |
| individual | FR, artifact-free | 0.080 | 0.080 | 0.000 [0.000, +0.002] |
| individual | artifact recall | 0.967 | 0.967 | 0.000 [0.000, +0.001] |
| individual | kept, J≤1 | 0.962 | 0.962 | 0.000 [0.000, 0.000] |
| individual | kept, J>1.5 | 0.313 | 0.309 | −0.004 [−0.011, 0.000] |
| individual → template | FR, bg-only | 0.023 | 0.023 | 0.000 [0.000, 0.000] |
| individual → template | FR, admissible | 0.030 | 0.030 | 0.000 [0.000, 0.000] |
| individual → template | FR, artifact-free | 0.106 | 0.106 | 0.000 [0.000, 0.000] |
| individual → template | artifact recall | 0.957 | 0.957 | 0.000 [−0.001, 0.000] |
| individual → template | kept, J≤1 | 0.831 | 0.842 | +0.011 [0.000, +0.033] |
| individual → template | kept, J>1.5 | 0.207 | 0.209 | +0.001 [0.000, +0.004] |

**Table S11:**
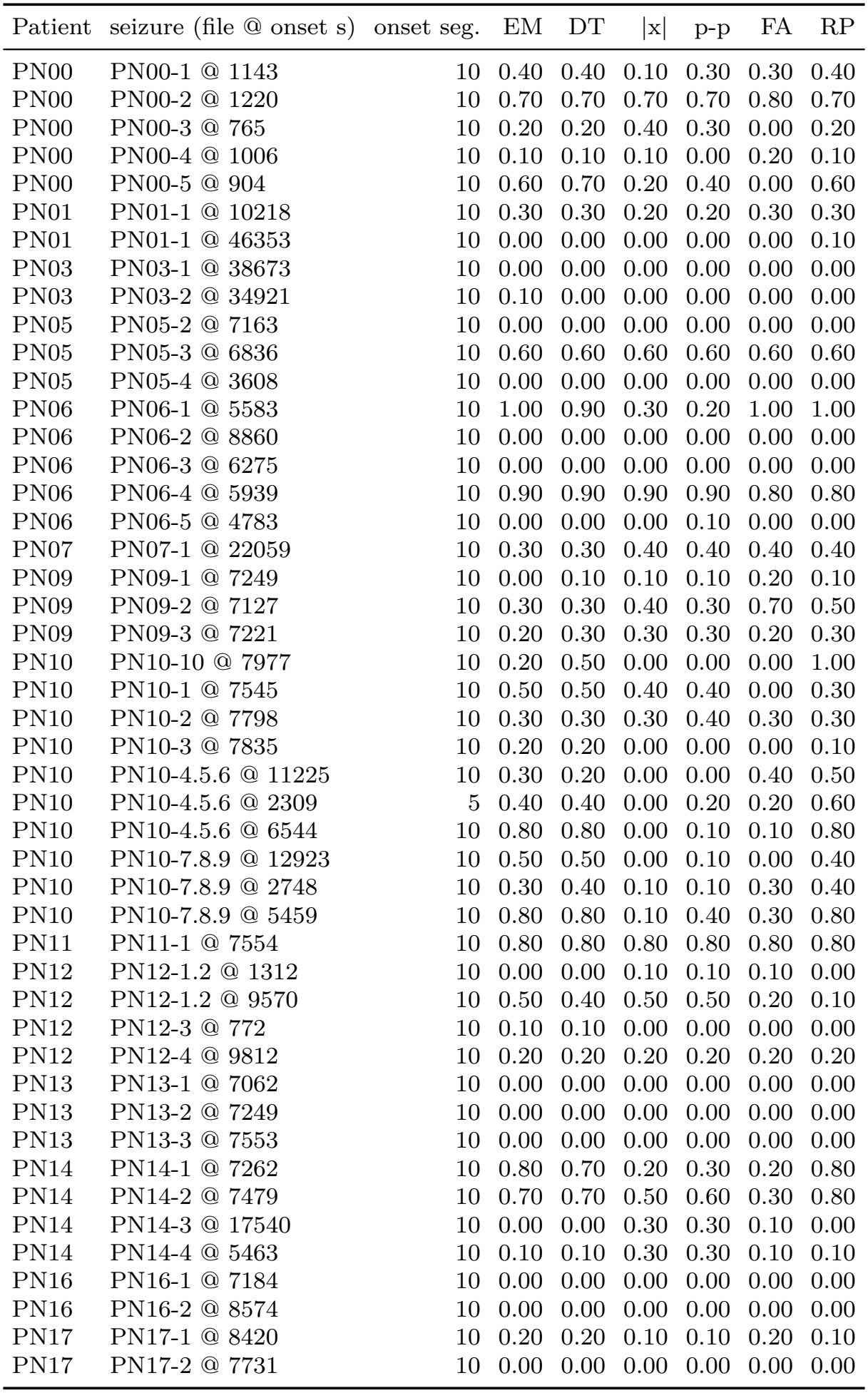
E7, per seizure: share of onset segments rejected when each rule discards 10% of that recording’s baseline (the per-seizure table specified as a secondary output in the design document). EM, event-manifold test; DT, data typicality; |x|, maximum-amplitude ranking; p-p, peak-to-peak ranking; FA, FASTER-type ranking; RP, Riemannian-potato ranking. Patient means of these values are the unit of analysis in Table 6 of the main text.

| Patient | seizure (file @ onset s) | onset seg. | EM | DT | \|x\| | p-p | FA | RP |
|---|---|---|---|---|---|---|---|---|
| PN00 | PN00-1 @ 1143 | 10 | 0.40 | 0.40 | 0.10 | 0.30 | 0.30 | 0.40 |
| PN00 | PN00-2 @ 1220 | 10 | 0.70 | 0.70 | 0.70 | 0.70 | 0.80 | 0.70 |
| PN00 | PN00-3 @ 765 | 10 | 0.20 | 0.20 | 0.40 | 0.30 | 0.00 | 0.20 |
| PN00 | PN00-4 @ 1006 | 10 | 0.10 | 0.10 | 0.10 | 0.00 | 0.20 | 0.10 |
| PN00 | PN00-5 @ 904 | 10 | 0.60 | 0.70 | 0.20 | 0.40 | 0.00 | 0.60 |
| PN01 | PN01-1 @ 10218 | 10 | 0.30 | 0.30 | 0.20 | 0.20 | 0.30 | 0.30 |
| PN01 | PN01-1 @ 46353 | 10 | 0.00 | 0.00 | 0.00 | 0.00 | 0.00 | 0.10 |
| PN03 | PN03-1 @ 38673 | 10 | 0.00 | 0.00 | 0.00 | 0.00 | 0.00 | 0.00 |
| PN03 | PN03-2 @ 34921 | 10 | 0.10 | 0.00 | 0.00 | 0.00 | 0.00 | 0.00 |
| PN05 | PN05-2 @ 7163 | 10 | 0.00 | 0.00 | 0.00 | 0.00 | 0.00 | 0.00 |
| PN05 | PN05-3 @ 6836 | 10 | 0.60 | 0.60 | 0.60 | 0.60 | 0.60 | 0.60 |
| PN05 | PN05-4 @ 3608 | 10 | 0.00 | 0.00 | 0.00 | 0.00 | 0.00 | 0.00 |
| PN06 | PN06-1 @ 5583 | 10 | 1.00 | 0.90 | 0.30 | 0.20 | 1.00 | 1.00 |
| PN06 | PN06-2 @ 8860 | 10 | 0.00 | 0.00 | 0.00 | 0.00 | 0.00 | 0.00 |
| PN06 | PN06-3 @ 6275 | 10 | 0.00 | 0.00 | 0.00 | 0.00 | 0.00 | 0.00 |
| PN06 | PN06-4 @ 5939 | 10 | 0.90 | 0.90 | 0.90 | 0.90 | 0.80 | 0.80 |
| PN06 | PN06-5 @ 4783 | 10 | 0.00 | 0.00 | 0.00 | 0.10 | 0.00 | 0.00 |
| PN07 | PN07-1 @ 22059 | 10 | 0.30 | 0.30 | 0.40 | 0.40 | 0.40 | 0.40 |
| PN09 | PN09-1 @ 7249 | 10 | 0.00 | 0.10 | 0.10 | 0.10 | 0.20 | 0.10 |
| PN09 | PN09-2 @ 7127 | 10 | 0.30 | 0.30 | 0.40 | 0.30 | 0.70 | 0.50 |
| PN09 | PN09-3 @ 7221 | 10 | 0.20 | 0.30 | 0.30 | 0.30 | 0.20 | 0.30 |
| PN10 | PN10-10 @ 7977 | 10 | 0.20 | 0.50 | 0.00 | 0.00 | 0.00 | 1.00 |
| PN10 | PN10-1 @ 7545 | 10 | 0.50 | 0.50 | 0.40 | 0.40 | 0.00 | 0.30 |
| PN10 | PN10-2 @ 7798 | 10 | 0.30 | 0.30 | 0.30 | 0.40 | 0.30 | 0.30 |
| PN10 | PN10-3 @ 7835 | 10 | 0.20 | 0.20 | 0.00 | 0.00 | 0.00 | 0.10 |
| PN10 | PN10-4.5.6 @ 11225 | 10 | 0.30 | 0.20 | 0.00 | 0.00 | 0.40 | 0.50 |
| PN10 | PN10-4.5.6 @ 2309 | 5 | 0.40 | 0.40 | 0.00 | 0.20 | 0.20 | 0.60 |
| PN10 | PN10-4.5.6 @ 6544 | 10 | 0.80 | 0.80 | 0.00 | 0.10 | 0.10 | 0.80 |
| PN10 | PN10-7.8.9 @ 12923 | 10 | 0.50 | 0.50 | 0.00 | 0.10 | 0.00 | 0.40 |
| PN10 | PN10-7.8.9 @ 2748 | 10 | 0.30 | 0.40 | 0.10 | 0.10 | 0.30 | 0.40 |
| PN10 | PN10-7.8.9 @ 5459 | 10 | 0.80 | 0.80 | 0.10 | 0.40 | 0.30 | 0.80 |
| PN11 | PN11-1 @ 7554 | 10 | 0.80 | 0.80 | 0.80 | 0.80 | 0.80 | 0.80 |
| PN12 | PN12-1.2 @ 1312 | 10 | 0.00 | 0.00 | 0.10 | 0.10 | 0.10 | 0.00 |
| PN12 | PN12-1.2 @ 9570 | 10 | 0.50 | 0.40 | 0.50 | 0.50 | 0.20 | 0.10 |
| PN12 | PN12-3 @ 772 | 10 | 0.10 | 0.10 | 0.00 | 0.00 | 0.00 | 0.00 |
| PN12 | PN12-4 @ 9812 | 10 | 0.20 | 0.20 | 0.20 | 0.20 | 0.20 | 0.20 |
| PN13 | PN13-1 @ 7062 | 10 | 0.00 | 0.00 | 0.00 | 0.00 | 0.00 | 0.00 |
| PN13 | PN13-2 @ 7249 | 10 | 0.00 | 0.00 | 0.00 | 0.00 | 0.00 | 0.00 |
| PN13 | PN13-3 @ 7553 | 10 | 0.00 | 0.00 | 0.00 | 0.00 | 0.00 | 0.00 |
| PN14 | PN14-1 @ 7262 | 10 | 0.80 | 0.70 | 0.20 | 0.30 | 0.20 | 0.80 |
| PN14 | PN14-2 @ 7479 | 10 | 0.70 | 0.70 | 0.50 | 0.60 | 0.30 | 0.80 |
| PN14 | PN14-3 @ 17540 | 10 | 0.00 | 0.00 | 0.30 | 0.30 | 0.10 | 0.00 |
| PN14 | PN14-4 @ 5463 | 10 | 0.10 | 0.10 | 0.30 | 0.30 | 0.10 | 0.10 |
| PN16 | PN16-1 @ 7184 | 10 | 0.00 | 0.00 | 0.00 | 0.00 | 0.00 | 0.00 |
| PN16 | PN16-2 @ 8574 | 10 | 0.00 | 0.00 | 0.00 | 0.00 | 0.00 | 0.00 |
| PN17 | PN17-1 @ 8420 | 10 | 0.20 | 0.20 | 0.10 | 0.10 | 0.20 | 0.10 |
| PN17 | PN17-2 @ 7731 | 10 | 0.00 | 0.00 | 0.00 | 0.00 | 0.00 | 0.00 |

**Table S12:** Notation.

| Symbol | Meaning | EEG interpretation |
|---|---|---|
| *x*, segment | unit a rule accepts or rejects | a 1-s piece of continuous EEG or a stimulus-locked epoch |
| *x<sub>t</sub>*, sample | one time point of a segment | the *C*-channel scalp potential at time *t* |
| *P* | distribution of segments in a recording | what the recording shows |
| *B*, *A* | distributions of clean and contaminated seg-ments | artifact-free EEG; segments containing an artifact |
| *π* | share of contaminated segments | contamination of the recording (unknown) |
| *λ* | assumed upper bound on *π*, 0 < *λ* < 1 | an imported assumption |
| *R* | rejection rule (set of rejected segments) | a cutoff applied to a score |
| *P*(*R*) | share of the recording rejected | observed |
| *ϕ*(*R*) = *B*(*R*) | false-rejection rate | share of clean segments discarded |
| *ρ*(*R*) = *A*(*R*) | recall | share of contaminated segments discarded |
| *α* | claimed (nominal) false-rejection rate, 0 ≤ *α* < 1 | e.g. 0.05 |
| *π*<sub>min</sub> | max{0, (*P*(*R*) − *α*)/(1 − *α*)} | least contamination a claim *ϕ* ≤ *α* requires |
| *S*, *η<sub>S</sub>* | stratum chosen by external information; its share of contaminated segments | e.g. EOG-quiet segments; artifacts the label cannot see |
| *p<sub>S</sub>*, *B<sub>S</sub>*(*R*) | share of *S* rejected; false-rejection rate among clean segments of *S* | observed; not in general equal to *ϕ*(*R*) |
| *η*<sub>min</sub> | max{0, (*p<sub>S</sub>* − *α*)/(1 − *α*)} | least hidden contamination of *S* a claim *B<sub>S</sub>*(*R*) ≤ *α* requires, under a stated weight-ing of recordings |
| *L* | leadfield (forward model) | scalp field per unit source |
| 𝒮 | admissible set | scalp fields of one patch with area ≤ *a*<sub>max</sub>, current density ≤ *J*<sub>max</sub> |
| *a*<sub>max</sub>, *J*<sub>max</sub> | physiological constants | 20 cm<sup>2</sup> and 1 nAm/mm<sup>2</sup> by default |
| *W* | whitening matrix | robust inverse square root of the background covariance |
| *f* | explained share | fraction of a sample's whitened energy re-moved by the best admissible event |
| *c*, *ν*, *κ* | null scale, degrees of freedom, roughness | parameters of the calibrated threshold |
| *k* | *C* − 1 | dimension after average reference |
| *θ<sub>B</sub>*, *δ<sub>R</sub>*, Δ<sub>*R*</sub> | 𝔼<sub>*B*</sub>[*Y*]; 𝔼<sub>*B*</sub>[*Y* \| *R<sup>c</sup>*] − *θ<sub>B</sub>*; 𝔼<sub>*A*</sub>[*Y* \| *R<sup>c</sup>*] − *θ<sub>B</sub>* | estimand; selection bias of clean retained segments; bias of retained artifacts (main text, Section 2.7) |

**Table S13:** Simulation and analysis parameters (all defined in eegadmit/config.py, simulate.py and experiments.py).

| Item | Value |
|---|---|
| Heads | 4-shell sphere (conductivities 0.33, 1.0, 0.004, 0.33 S/m; 2700 sources on a shell, near-radial orientation); altered sphere (skull 0.0083 S/m, deeper sources); fsaverage (3-layer BEM 5120 triangles per surface, ico-4 source space, 5124 sources, cortical-normal orientation); individual MNE “sample” head (3-layer BEM, oct-6 source space, 7928 sources) |
| Electrodes | BioSemi layouts of 16–128 channels in simulation; standard 10–05 positions for real data; placed by fiducials; average reference |
| Background | cortical sources smoothed by a 10 mm Gaussian kernel on the cortex, 1/*f* spectrum (exponent 1) with an alpha peak at 10 Hz (twice the 1/*f* power), 10 µV RMS per channel (E1: 10, 20, 30 µV); sensor noise 2 µV RMS |
| Realistic backgrounds (E6) | epoch-to-epoch scale drift (log-SD 0.3, AR(1) 0.9); bursty bilateral posterior alpha (envelope log-SD 0.7, RMS 0.6 of background) |
| Evoked response | Gaussian waveform (SD 60 ms) peaking 300 ms after the stimulus, peak 0.5 of background RMS |
| Artifacts | blink (raised cosine, 300 ms; ocular dipoles), saccade (step of 400 ms; horizontal ocular dipoles), muscle (20–150 Hz noise, 0.2–0.5 s; scalp bump of 25 mm), pop (one channel, exponential decay 250 ms), drift (linear trend; scalp bump of 50 mm); amplitude = peak absolute value after filtering; random or stimulus-locked timing |
| Large cortical events | one patch of 3–20 cm<sup>2</sup> (uniform), *J* log-uniform on 0.1–4 nAm/mm<sup>2</sup>, scalp peak ≥ 40 µV |
| E1 | 32/64/128 channels; 250/500/1000 Hz; 0.5/1/2 s epochs; 100 epochs; 3 head pairs; 40 datasets per cell |
| E2 | 64 channels, 500 Hz, 1-s epochs; five artifact types; amplitude 50/100/200 µV; artifact rate 0.1/0.3; 20/100 epochs; large events in 15% of epochs; six head pairs; 40 datasets per cell |
| E6 | mixed artifacts of 75 µV at rate 0.2; large events in 10% of epochs; 32/64/128 channels; 50/200 epochs; two head pairs; 30 datasets per cell |
| Preprocessing | 0.5–45 Hz fourth-order Butterworth, zero phase, 1 s padding |
| Event-manifold test | dictionary areas 2, 5, 10, 20 cm<sup>2</sup>; *J*<sub>max</sub> = 1 nAm/mm<sup>2</sup>; robust scatter from the 75% of segments with the smallest median whitened energy; null from 3000 Monte Carlo draws; *α* = 0.05 |
| Comparators | ±75, ±100 µV (max \|*x*\|); 150 µV peak-to-peak; FASTER-type \|*z*\| > 3 on range, variance and deviation; Riemannian potato *z* > 3 (pyRiemann); global autoreject (default settings) |
| Real data | 256 Hz; 1-s segments; ERP CORE: 30 EEG channels, EOG labels as in Methods; Siena: flat reference removed, average reference |

**Table S14:** Parametric-bootstrap calibration of the epoch threshold (post hoc; clean simulated data, the datasets of Figure S3, 100 epochs each). Empirical false rejection, mean [95% bootstrap CI over datasets], for the analytic threshold used in E1–E7 (moment-matched *χ*^2^ null with the Euler-characteristic step) and for a per-dataset parametric-bootstrap threshold: the (1−*α*) quantile of the exact epoch score over 2000 Gaussian surrogate epochs that have the temporal spectrum of the whitened recording and are re-whitened like the data (Section S1.6). EM, event-manifold test; DT, data typicality (the same surrogates, as a control). *n*, datasets; *α*, nominal rate; ratio: mean bootstrap over analytic threshold of the event-manifold test (paper/calibration_mc_check.py).

| Head | *n* | *α* | EM analytic | EM bootstrap | DT analytic | DT bootstrap | ratio |
|---|---|---|---|---|---|---|---|
| sphere, 32 ch. | 60 | 0.01 | 0.014 [0.011, 0.017] | 0.009 [0.007, 0.011] | 0.009 [0.007, 0.011] | 0.010 [0.008, 0.012] | 1.019 |
| sphere, 32 ch. | 60 | 0.05 | 0.062 [0.056, 0.069] | 0.047 [0.042, 0.052] | 0.049 [0.044, 0.054] | 0.051 [0.046, 0.057] | 1.017 |
| sphere, 32 ch. | 60 | 0.1 | 0.114 [0.107, 0.122] | 0.094 [0.087, 0.101] | 0.091 [0.085, 0.098] | 0.096 [0.089, 0.103] | 1.015 |
| individual head, 64 ch. | 40 | 0.01 | 0.011 [0.008, 0.014] | 0.007 [0.005, 0.010] | 0.011 [0.008, 0.014] | 0.010 [0.007, 0.014] | 1.010 |
| individual head, 64 ch. | 40 | 0.05 | 0.056 [0.049, 0.064] | 0.047 [0.040, 0.054] | 0.050 [0.043, 0.057] | 0.053 [0.045, 0.060] | 1.008 |
| individual head, 64 ch. | 40 | 0.1 | 0.100 [0.090, 0.110] | 0.094 [0.085, 0.104] | 0.091 [0.081, 0.101] | 0.098 [0.087, 0.109] | 1.004 |

**Table S15:** Sensitivity of the real-data rejection shares to the threshold (post hoc). Each rule’s nominal threshold (*α* = 0.05) is multiplied by the stated factor and the stored scores are re-thresholded; this is exact, because the event-manifold score is exact above the nominal threshold. ERP CORE: median share of all 1-s segments rejected (all; 120 recordings), mean share of EOG-quiet segments rejected (quiet; 97 recordings) and mean ocular recall (ocular). Siena: median share of baseline segments rejected (47 seizures). EM, event-manifold test; DT, data typicality. In simulation the analytic-approximation error of the event-manifold threshold corresponds to a factor of 1.01–1.02 (Table S14).

| Threshold × | EM all | EM quiet | EM ocular | EM Siena | DT all | DT quiet | DT ocular | DT Siena |
|---|---|---|---|---|---|---|---|---|
| 1 | 0.504 | 0.116 | 0.763 | 0.555 | 0.571 | 0.158 | 0.844 | 0.581 |
| 1.02 | 0.491 | 0.106 | 0.749 | 0.542 | 0.555 | 0.139 | 0.835 | 0.571 |
| 1.05 | 0.473 | 0.095 | 0.730 | 0.529 | 0.535 | 0.121 | 0.822 | 0.555 |
| 1.1 | 0.443 | 0.077 | 0.702 | 0.506 | 0.509 | 0.108 | 0.802 | 0.537 |
| 1.25 | 0.369 | 0.052 | 0.622 | 0.461 | 0.456 | 0.075 | 0.742 | 0.467 |
| 1.5 | 0.261 | 0.038 | 0.503 | 0.403 | 0.352 | 0.050 | 0.650 | 0.411 |
| 2 | 0.143 | 0.020 | 0.306 | 0.321 | 0.228 | 0.033 | 0.495 | 0.337 |
| 3 | 0.060 | 0.013 | 0.130 | 0.248 | 0.123 | 0.018 | 0.300 | 0.271 |

**Table S16:**
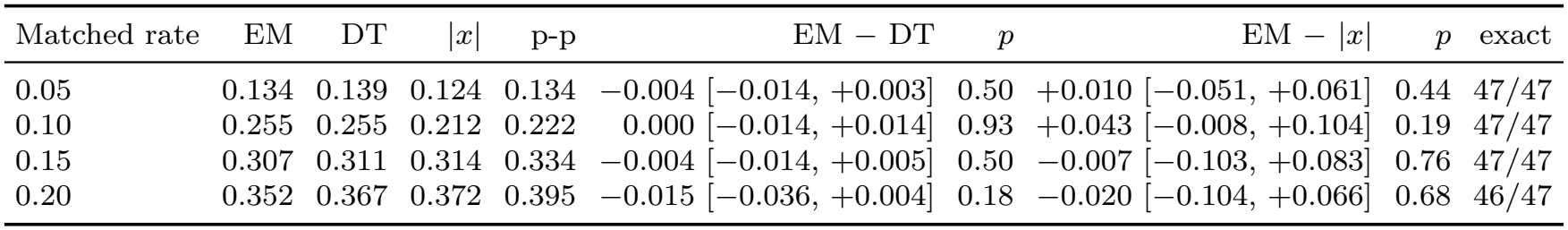
E7 at other matched rates (post hoc; the pre-specified rate is 0.10). Share of onset segments rejected (patient means, 14 patients) when each rule discards the stated share of each recording’s baseline, with the paired difference of the event-manifold test (EM) from typicality (DT) and from the maximum-amplitude ranking (|*x*|; p-p, peak-to-peak ranking), each as mean [95% bootstrap CI over patients] followed by its Wilcoxon signed-rank *p* (unadjusted). Exact: seizures whose event-manifold cut lies at or above the nominal threshold, where the stored score is exact; at 0.20 one cut falls marginally below it.

| Matched rate | EM | DT | \|*x*\| | p-p | EM − DT | *p* | EM − \|*x*\| | *p* | exact |
|---|---|---|---|---|---|---|---|---|---|
| 0.05 | 0.134 | 0.139 | 0.124 | 0.134 | −0.004 [−0.014, +0.003] | 0.50 | +0.010 [−0.051, +0.061] | 0.44 | 47/47 |
| 0.10 | 0.255 | 0.255 | 0.212 | 0.222 | 0.000 [−0.014, +0.014] | 0.93 | +0.043 [−0.008, +0.104] | 0.19 | 47/47 |
| 0.15 | 0.307 | 0.311 | 0.314 | 0.334 | −0.004 [−0.014, +0.005] | 0.50 | −0.007 [−0.103, +0.083] | 0.76 | 47/47 |
| 0.20 | 0.352 | 0.367 | 0.372 | 0.395 | −0.015 [−0.036, +0.004] | 0.18 | −0.020 [−0.104, +0.066] | 0.68 | 46/47 |

**Table S17:** The parametric-bootstrap threshold on the clean datasets of E1 (post hoc; the same cells and seeds as E1, the first 10 of the 40 datasets per cell, 2430 datasets). False rejection of clean epochs at nominal 0.05: median over cells of the cell mean [range over cells], by head pair and montage (27 cells each: three sampling rates, three epoch lengths, three background levels). EM, event-manifold test; DT, data typicality; analytic, the thresholds used in E1–E7; bootstrap, Section S1.6; ch., channels; ind. → template, individual head analysed with the template. Ratio: mean bootstrap over analytic event-manifold threshold.

| Head pair | ch. | cells | EM analytic | EM bootstrap | DT analytic | DT bootstrap | ratio |
|---|---|---|---|---|---|---|---|
| sphere | 32 | 27 | 0.068 [0.050, 0.084] | 0.045 [0.033, 0.064] | 0.050 [0.030, 0.064] | 0.044 [0.034, 0.066] | 1.025 |
| sphere | 64 | 27 | 0.063 [0.052, 0.084] | 0.046 [0.033, 0.063] | 0.049 [0.032, 0.062] | 0.048 [0.029, 0.054] | 1.015 |
| sphere | 128 | 27 | 0.060 [0.043, 0.090] | 0.042 [0.029, 0.065] | 0.052 [0.031, 0.088] | 0.044 [0.030, 0.058] | 1.012 |
| template | 32 | 27 | 0.061 [0.046, 0.082] | 0.043 [0.035, 0.059] | 0.050 [0.035, 0.062] | 0.047 [0.033, 0.062] | 1.023 |
| template | 64 | 27 | 0.060 [0.049, 0.076] | 0.045 [0.035, 0.059] | 0.050 [0.039, 0.068] | 0.046 [0.034, 0.062] | 1.013 |
| template | 128 | 27 | 0.056 [0.037, 0.081] | 0.040 [0.026, 0.056] | 0.053 [0.033, 0.067] | 0.042 [0.026, 0.056] | 1.010 |
| ind. → template | 32 | 27 | 0.068 [0.048, 0.088] | 0.047 [0.030, 0.067] | 0.049 [0.039, 0.060] | 0.046 [0.038, 0.057] | 1.024 |
| ind. → template | 64 | 27 | 0.064 [0.041, 0.077] | 0.044 [0.024, 0.058] | 0.048 [0.040, 0.062] | 0.045 [0.034, 0.058] | 1.013 |
| ind. → template | 128 | 27 | 0.058 [0.040, 0.089] | 0.043 [0.028, 0.067] | 0.050 [0.035, 0.087] | 0.043 [0.028, 0.071] | 1.010 |
| all |  | 243 | 0.062 [0.037, 0.090] | 0.044 [0.024, 0.067] | 0.050 [0.030, 0.088] | 0.045 [0.026, 0.071] | 1.016 |

**Table S18:** ERP CORE with the parametric-bootstrap threshold, and global autoreject with the segments in random order (post hoc; 120 recordings, 1-s segments, no bad-channel step; nominal *α* = 0.05). All segments: share rejected, median [interquartile range] over recordings. EOG-quiet: share of EOG-quiet segments rejected, mean [95% CI over participants] over the 97 recordings with such segments. Ocular recall: mean over recordings. On the 0.2 grid: share of recordings whose rejection share lies within 0.004 of 0.2, 0.4, 0.6 or 0.8. EM, event-manifold test; DT, data typicality. The first, third and fifth rows repeat the reported analysis (Table 4 of the main text).

| Rule | all segments | EOG-quiet | ocular recall | on the 0.2 grid |
|---|---|---|---|---|
| EM, analytic threshold | 0.504 [0.377, 0.624] | 0.116 [0.092, 0.140] | 0.763 | 0.02 |
| EM, bootstrap threshold | 0.499 [0.359, 0.614] | 0.109 [0.086, 0.133] | 0.755 | 0.03 |
| DT, analytic threshold | 0.571 [0.459, 0.690] | 0.158 [0.128, 0.189] | 0.844 | 0.07 |
| DT, bootstrap threshold | 0.583 [0.465, 0.692] | 0.163 [0.133, 0.194] | 0.846 | 0.09 |
| Autoreject (global), temporal order | 0.400 [0.200, 0.599] | 0.045 [0.023, 0.069] | 0.693 | 0.68 |
| Autoreject (global), random order 1 | 0.400 [0.200, 0.599] | 0.042 [0.023, 0.063] | 0.692 | 0.71 |
| Autoreject (global), random order 2 | 0.400 [0.200, 0.599] | 0.048 [0.027, 0.070] | 0.697 | 0.72 |
| Autoreject (global), random order 3 | 0.400 [0.200, 0.599] | 0.043 [0.023, 0.065] | 0.697 | 0.69 |

**Table S19:**
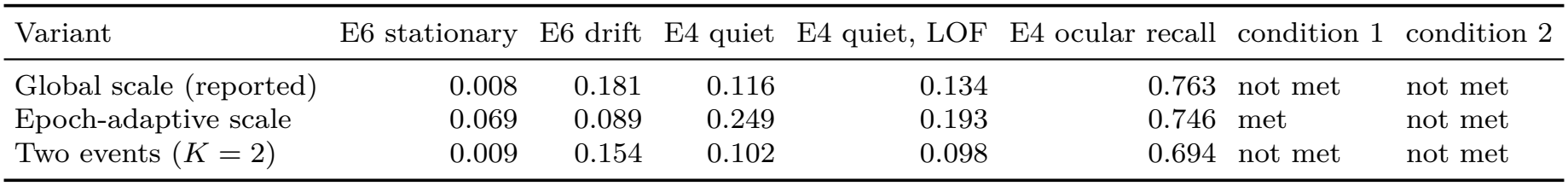
The pre-specified decision rule (DESIGN.md), applied to the three variants of the event-manifold test. Condition 1: false rejection of background-only epochs in E6 at most 2*α* = 0.10 under both the stationary and the drifting background, for the main head pair (individual head analysed with the template). Condition 2: rejection of EOG-quiet segments in E4 at most 0.10, averaged over the three paradigms (mean of the three paradigm means), in the primary analysis without a bad-channel step; the column with the LOF bad-channel step is shown for comparison. A variant is reported as calibrated only if it meets both; none does, so the fallback of the design applied. Ocular recall: mean over the 120 recordings, the tie-break of the rule.

**Table S20:** E4 with and without the bad-channel step. none: the primary analysis (no bad-channel step); LOF: channels flagged by the local-outlier-factor detector are interpolated before every rule. The design document fixed that the analysis without a bad-channel step would become primary if LOF flagged a frontal-pole or frontal-lateral channel in more than 20% of recordings; it flagged FP1 in 100 and FP2 in 98 of 120 recordings. all: share of all 1-s segments rejected, median [interquartile range] over 120 recordings; ocular: ocular recall, mean over recordings; quiet: share of EOG-quiet segments rejected, mean over the 97 recordings with such segments. The EOG labels do not depend on the bad-channel step.

| Rule | all: none | all: LOF | ocular: none | ocular: LOF | quiet: none | quiet: LOF |
|---|---|---|---|---|---|---|
| Event-manifold | 0.50 [0.38, 0.62] | 0.45 [0.36, 0.59] | 0.763 | 0.723 | 0.116 | 0.133 |
| Event-manifold (adaptive) | 0.53 [0.40, 0.66] | 0.46 [0.34, 0.57] | 0.746 | 0.685 | 0.249 | 0.193 |
| Event-manifold (K=2) | 0.45 [0.32, 0.57] | 0.41 [0.31, 0.53] | 0.694 | 0.655 | 0.102 | 0.098 |
| Event-manifold (reference) | 0.34 [0.22, 0.46] | 0.28 [0.19, 0.44] | 0.592 | 0.524 | 0.048 | 0.046 |
| Data typicality | 0.57 [0.46, 0.69] | 0.52 [0.41, 0.63] | 0.844 | 0.774 | 0.158 | 0.163 |
| ±100 µV | 0.32 [0.10, 0.54] | 0.02 [0.01, 0.06] | 0.541 | 0.116 | 0.011 | 0.003 |
| ±75 µV | 0.40 [0.22, 0.61] | 0.11 [0.04, 0.24] | 0.685 | 0.306 | 0.029 | 0.009 |
| 150 µV p-p | 0.26 [0.07, 0.51] | 0.02 [0.01, 0.05] | 0.487 | 0.089 | 0.014 | 0.003 |
| Autoreject | 0.40 [0.20, 0.60] | 0.40 [0.20, 0.60] | 0.693 | 0.609 | 0.045 | 0.059 |
| FASTER-type | 0.03 [0.02, 0.03] | 0.03 [0.02, 0.04] | 0.063 | 0.068 | 0.004 | 0.004 |
| Riemannian potato | 0.04 [0.02, 0.06] | 0.05 [0.03, 0.06] | 0.101 | 0.107 | 0.012 | 0.012 |

**Table S21:** E4 at other EOG labelling levels (specified as a sensitivity analysis in the design document). At each level *L* of the vertical derivation, a segment is ocular if VEOG *> L* or HEOG *> L/*2 (peak-to-peak), and EOG-quiet if VEOG *< L/*2 and HEOG *< L/*4; *L* = 100 is the primary definition. Ocular share: median over the 120 recordings; ocular recall and quiet rejected: means over recordings with such segments. Only rules whose per-segment decisions are archived are shown (±75 µV is recomputed from the stored maximal amplitude); ocular recall at the three levels for every rule is in paper/data/summary.md. No bad-channel step.

| Rule | VEOG level | ocular share | ocular recall | quiet rejected | quiet recordings (segments) |
|---|---|---|---|---|---|
| Event-manifold | 75 | 0.717 | 0.637 | 0.149 | 25 (63) |
| Event-manifold (adaptive) | 75 | 0.717 | 0.636 | 0.248 | 25 (63) |
| Event-manifold (K=2) | 75 | 0.717 | 0.578 | 0.135 | 25 (63) |
| Data typicality | 75 | 0.717 | 0.716 | 0.172 | 25 (63) |
| ±100 µV | 75 | 0.717 | 0.432 | 0.000 | 25 (63) |
| ±75 µV | 75 | 0.717 | 0.546 | 0.013 | 25 (63) |
| Event-manifold | 100 | 0.573 | 0.763 | 0.116 | 97 (2605) |
| Event-manifold (adaptive) | 100 | 0.573 | 0.746 | 0.249 | 97 (2605) |
| Event-manifold (K=2) | 100 | 0.573 | 0.694 | 0.102 | 97 (2605) |
| Data typicality | 100 | 0.573 | 0.844 | 0.158 | 97 (2605) |
| ±100 µV | 100 | 0.573 | 0.541 | 0.011 | 97 (2605) |
| ±75 µV | 100 | 0.573 | 0.685 | 0.029 | 97 (2605) |
| Event-manifold | 150 | 0.438 | 0.864 | 0.157 | 120 (19364) |
| Event-manifold (adaptive) | 150 | 0.438 | 0.835 | 0.243 | 120 (19364) |
| Event-manifold (K=2) | 150 | 0.438 | 0.793 | 0.122 | 120 (19364) |
| Data typicality | 150 | 0.438 | 0.929 | 0.231 | 120 (19364) |
| ±100 µV | 150 | 0.438 | 0.647 | 0.017 | 120 (19364) |
| ±75 µV | 150 | 0.438 | 0.814 | 0.032 | 120 (19364) |

**Table S22:** E9 by paradigm: rejection of EOG-quiet units (epochs: EOG-quiet and kept by ERP CORE), mean over participants; the mean of the three paradigm means with a 95% interval from resampling participants. *ERP CORE’s epoch data*: the rules applied to ERP CORE’s published epochs (their 0.1 Hz high-pass, no low-pass, average reference) rather than to epochs cut from the E4-preprocessed corrected data. Recordings: number with at least one qualifying unit.

| Set | Rule | P3 | N170 | MMN | mean [95% CI] | recordings |
|---|---|---|---|---|---|---|
| E9b | Event-manifold | 0.274 | 0.324 | 0.305 | 0.301 [0.249, 0.356] | 89 |
| E9b | Event-manifold (reference) | 0.073 | 0.058 | 0.080 | 0.071 [0.051, 0.091] | 89 |
| E9b | Data typicality | 0.371 | 0.312 | 0.317 | 0.333 [0.278, 0.388] | 89 |
| E9b | ±100 µV | 0.001 | 0.005 | 0.010 | 0.005 [0.001, 0.011] | 89 |
| E9b | Autoreject | 0.041 | 0.010 | 0.007 | 0.019 [0.008, 0.032] | 89 |
| E9b | FASTER-type | 0.000 | 0.004 | 0.001 | 0.002 [0.001, 0.003] | 89 |
| E9b | Riemannian potato | 0.009 | 0.009 | 0.004 | 0.007 [0.002, 0.014] | 89 |
| E9b, ERP CORE's epoch data | Event-manifold | 0.500 | 0.469 | 0.461 | 0.477 [0.243, 0.719] | 19 |
| E9b, ERP CORE's epoch data | Event-manifold (reference) | 0.250 | 0.208 | 0.230 | 0.229 [0.035, 0.461] | 19 |
| E9b, ERP CORE's epoch data | Data typicality | 1.000 | 0.703 | 0.436 | 0.713 [0.551, 0.841] | 19 |
| E9b, ERP CORE's epoch data | ±100 µV | 0.000 | 0.000 | 0.000 | 0.000 [0.000, 0.000] | 19 |
| E9b, ERP CORE's epoch data | Autoreject | 0.000 | 0.000 | 0.013 | 0.004 [0.000, 0.013] | 19 |
| E9b, ERP CORE's epoch data | FASTER-type | 0.000 | 0.000 | 0.010 | 0.003 [0.000, 0.011] | 19 |
| E9b, ERP CORE's epoch data | Riemannian potato | 0.000 | 0.017 | 0.010 | 0.009 [0.000, 0.021] | 19 |
| E9a | Event-manifold | 0.134 | 0.125 | 0.116 | 0.125 [0.100, 0.151] | 97 |
| E9a | Event-manifold (reference) | 0.052 | 0.049 | 0.039 | 0.047 [0.030, 0.067] | 97 |
| E9a | Data typicality | 0.212 | 0.159 | 0.148 | 0.173 [0.141, 0.204] | 97 |
| E9a | ±100 µV | 0.008 | 0.006 | 0.007 | 0.007 [0.002, 0.012] | 97 |
| E9a | Autoreject | 0.024 | 0.027 | 0.010 | 0.021 [0.011, 0.032] | 97 |
| E9a | FASTER-type | 0.001 | 0.003 | 0.008 | 0.004 [0.001, 0.007] | 97 |
| E9a | Riemannian potato | 0.017 | 0.015 | 0.017 | 0.016 [0.008, 0.027] | 97 |

**Table S23:** E9 primary outcome by the minimum number of eligible epochs per recording (post hoc, version 0.4.1). Rejection of epochs that were EOG-quiet and kept by ERP CORE’s pipeline, restricted to recordings with at least the stated number of such epochs; weighting as pre-specified (mean over participants within each paradigm, then the mean of the paradigm means), with a 95% interval from 4000 participant resamples. The first row of each rule is the pre-specified analysis. Restriction selects recordings with more quiet, kept epochs and removes most P3 recordings, so the rows estimate different conditional quantities; none is a clean-data false-rejection rate. Min. epochs: minimum number of eligible epochs per recording; rec., part.: recordings and participants included; P3/N170/MMN: recordings per paradigm.

| Rule | min. epochs | rec. | part. | P3/N170/MMN | mean [95% CI] |
|---|---|---|---|---|---|
| Event-manifold | ≥1 | 89 | 37 | 26/28/35 | 0.301 [0.246, 0.356] |
| Event-manifold | ≥5 | 70 | 31 | 18/21/31 | 0.336 [0.288, 0.385] |
| Event-manifold | ≥10 | 50 | 27 | 9/14/27 | 0.336 [0.288, 0.379] |
| Event-manifold | ≥20 | 35 | 23 | 5/8/22 | 0.319 [0.274, 0.366] |
| Data typicality | ≥1 | 89 | 37 | 26/28/35 | 0.333 [0.279, 0.387] |
| Data typicality | ≥5 | 70 | 31 | 18/21/31 | 0.371 [0.324, 0.419] |
| Data typicality | ≥10 | 50 | 27 | 9/14/27 | 0.359 [0.308, 0.410] |
| Data typicality | ≥20 | 35 | 23 | 5/8/22 | 0.367 [0.305, 0.436] |
| Event-manifold (reference) | ≥1 | 89 | 37 | 26/28/35 | 0.071 [0.051, 0.091] |
| Event-manifold (reference) | ≥5 | 70 | 31 | 18/21/31 | 0.083 [0.063, 0.106] |
| Event-manifold (reference) | ≥10 | 50 | 27 | 9/14/27 | 0.077 [0.057, 0.098] |
| Event-manifold (reference) | ≥20 | 35 | 23 | 5/8/22 | 0.075 [0.056, 0.098] |

**Table S24:** Per-channel breakdown of the E9 primary outcome (E9C; post hoc, pre-specified in e9/PRESPEC_E9C.md). The event-manifold test, fitted on all epochs of each recording, was re-run without the listed channels; the outcome is its rejection among EOG-quiet, ERP CORE-kept epochs, weighted as the E9 primary outcome (participants within paradigm, then paradigms), with 95% intervals from 4000 participant resamples. Reduction: paired difference, all channels minus the reduced montage. Residual share: share of the test score (residual energy at the peak sample, split exactly over channels) carried by the region in rejected EOG-quiet, ERP CORE-kept epochs; expected: the region’s share of the 28 channels. Data-chosen sets use the channels with the largest mean share in each recording and are biased towards reduction; they are computed only for the recordings with such rejections. Removed: number of channels removed. Regions: frontopolar FP1, FP2; anterior FP1, FP2, F7, F3, Fz, F4, F8; temporal-lateral F7, F8, C5, C6, P7, P8; inferior-posterior PO7, PO8, O1, Oz, O2 (P9 and P10, also pre-specified, are not among the scalp channels of the corrected files).

| Montage | removed | rec. | rejection [95% CI] | reduction [95% CI] | residual share [95% CI] | expected |
|---|---|---|---|---|---|---|
| All channels | 0 | 89 | 0.301 [0.246, 0.356] | – | – | – |
| Frontopolar | 2 | 89 | 0.323 [0.273, 0.371] | −0.021 [−0.041, −0.002] | 0.06 [0.05, 0.08] | 0.07 |
| Anterior | 7 | 89 | 0.265 [0.222, 0.308] | 0.036 [−0.002, 0.077] | 0.23 [0.20, 0.25] | 0.25 |
| Temporal-lateral | 6 | 89 | 0.274 [0.229, 0.318] | 0.027 [−0.003, 0.061] | 0.19 [0.17, 0.21] | 0.21 |
| Inferior-posterior | 5 | 89 | 0.234 [0.189, 0.280] | 0.067 [0.039, 0.100] | 0.21 [0.18, 0.24] | 0.18 |
| Top 1 (data-chosen) | 1 | 73 | 0.301 [0.255, 0.351] | 0.070 [0.042, 0.107] | – | – |
| Top 3 (data-chosen) | 3 | 73 | 0.239 [0.199, 0.277] | 0.132 [0.091, 0.182] | – | – |

## S4 Supplementary Figures

**Figure S1:**
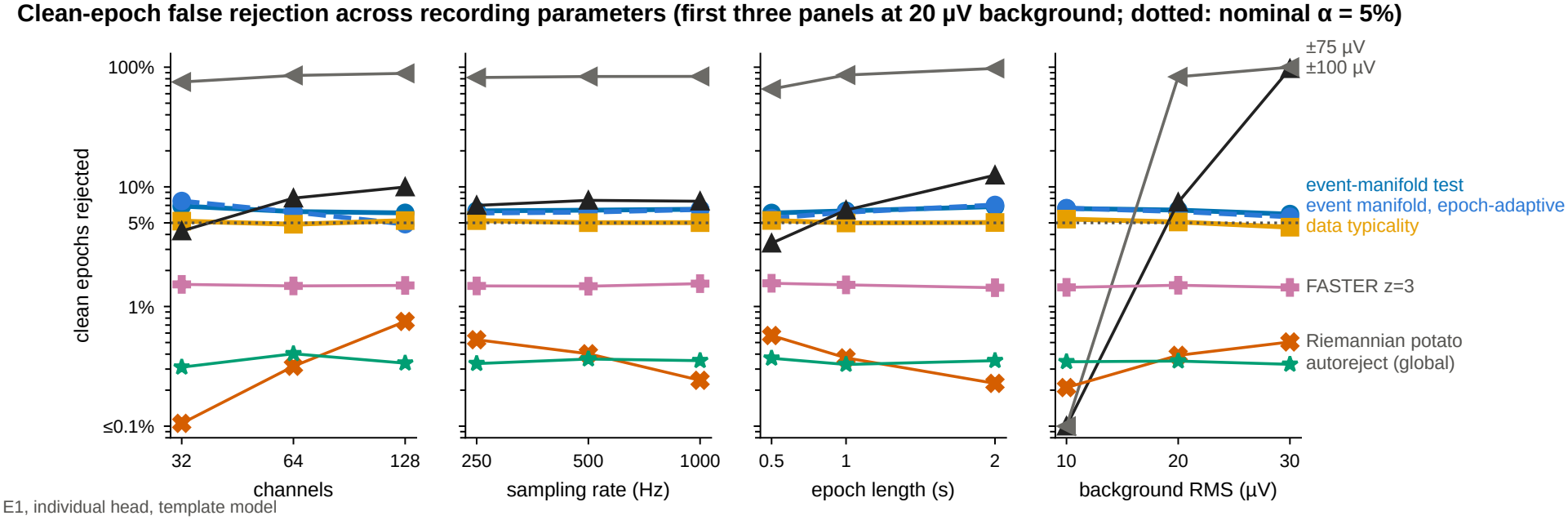
E1: clean false rejection of each rule against channel count, sampling rate, epoch length and background level (means over datasets).

**Figure S2:**
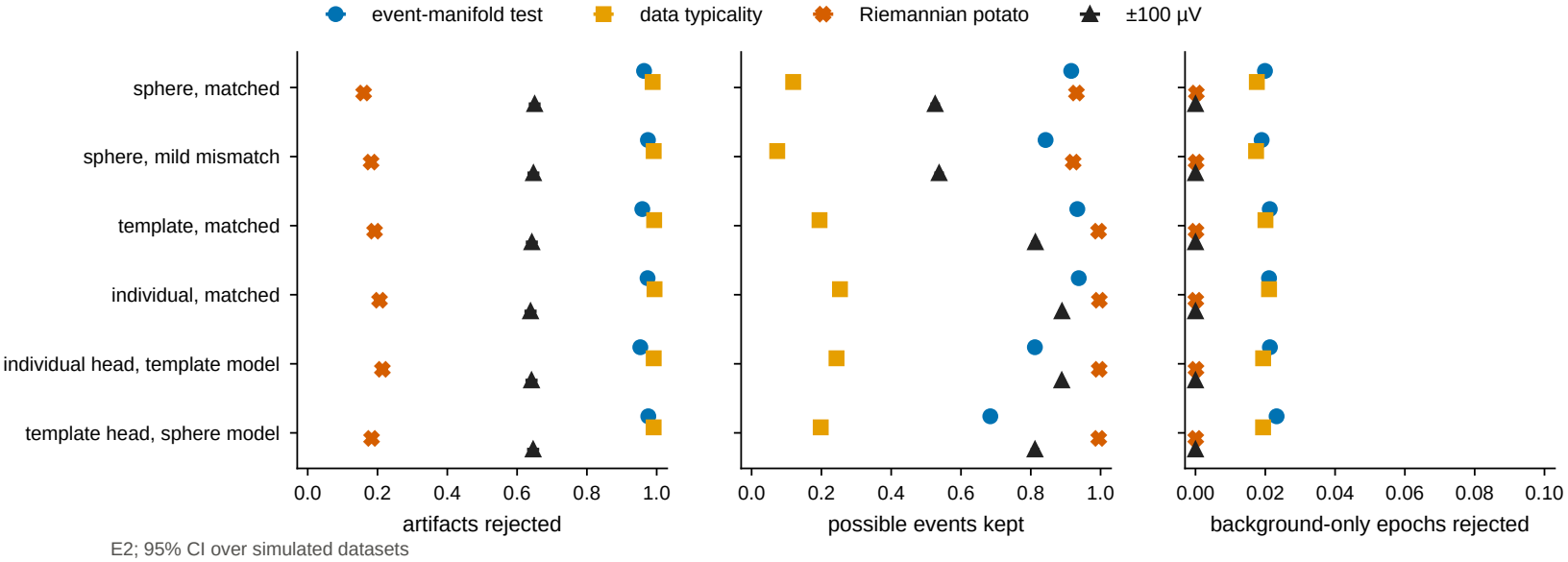
E2: artifact recall, retention of cortical events within the selected model limit and false rejection of background-only epochs (no artifact and no large event; Table S2 gives the other estimands) by head pair, from matched head models to gross mismatch (template analysed with a sphere).

**Figure S3:**
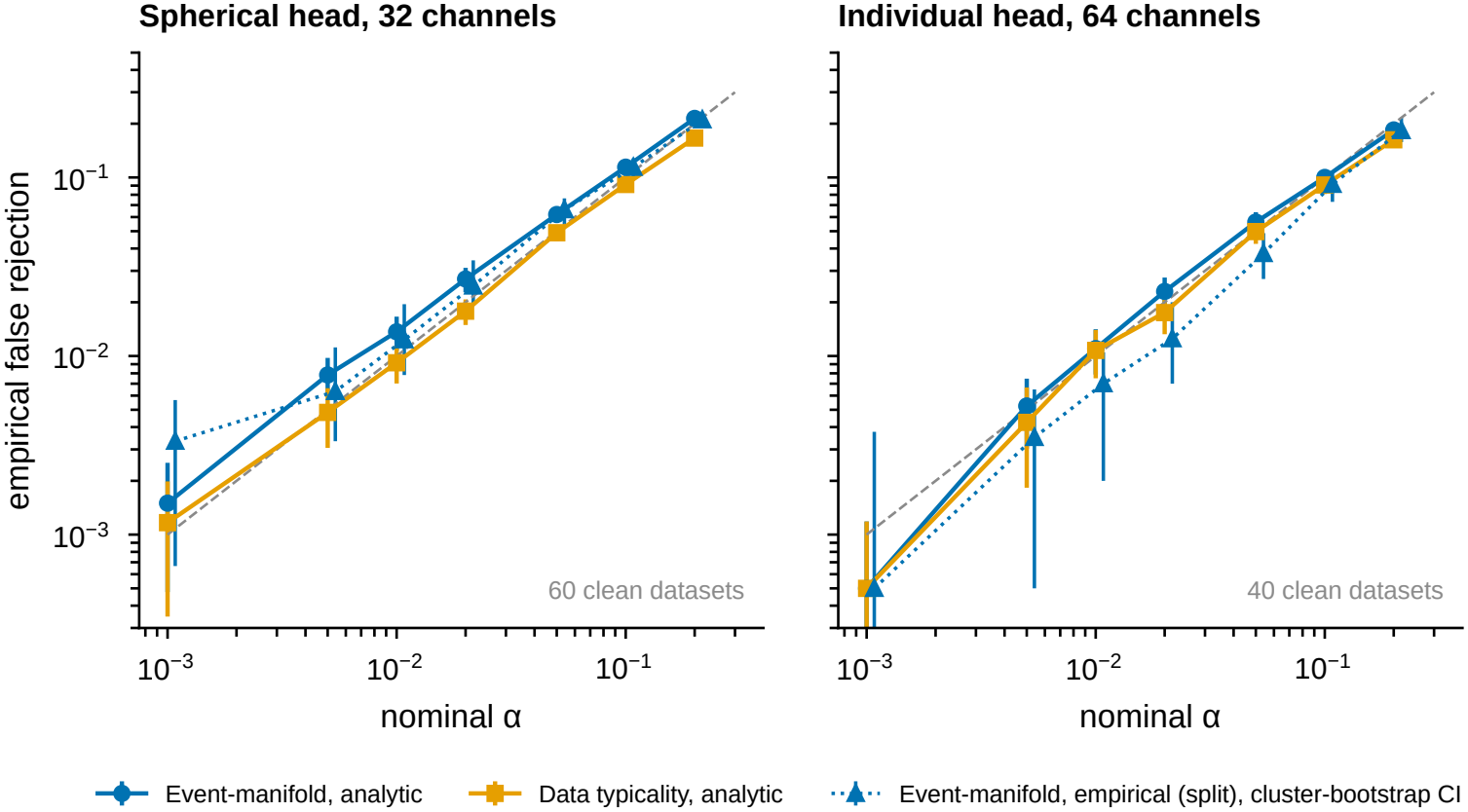
Direct calibration check (clean data only; full pipeline including robust covariance estimation, whitening, patch fit, calibrated null and Euler-characteristic threshold). Mean empirical epoch false rejection with 95% CI over datasets against nominal *α* for the analytic thresholds of the event-manifold test and data typicality; and, for the event-manifold test, the false rejection on evaluation datasets of an empirical threshold learned from the pooled score-to-threshold ratios of separate calibration datasets (even versus odd datasets). Dashed: identity. Seeds are derived from head, channel count and dataset index (paper/calibration_check.py).

**Figure S4:**
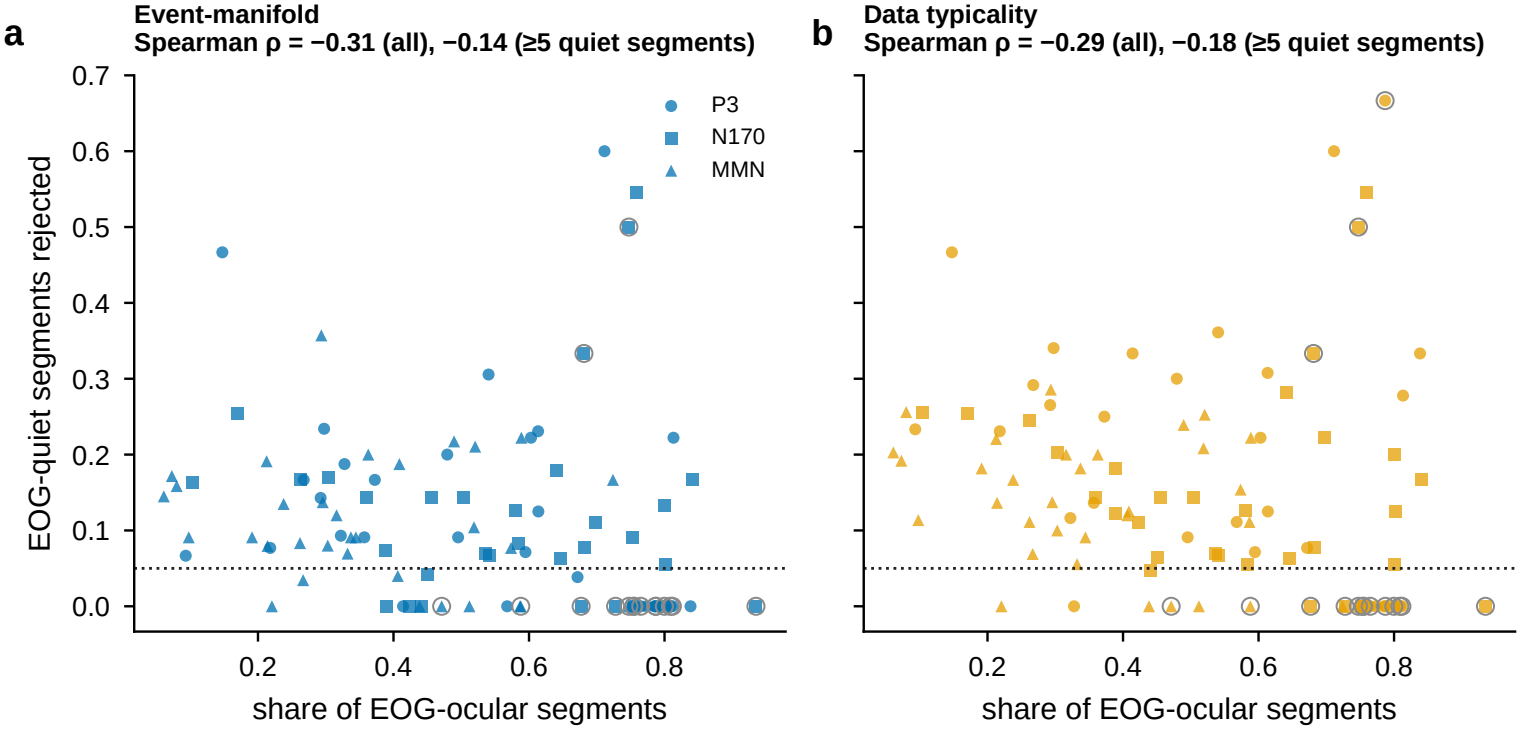
E4: share of EOG-quiet segments rejected per recording against the recording’s share of EOG-ocular segments, for the event-manifold test (a) and data typicality (b), in the 97 recordings with at least one EOG-quiet segment (markers by paradigm; dotted, nominal 0.05). Open circles mark recordings with fewer than five EOG-quiet segments, whose shares are coarse. The negative rank correlation over all recordings (titles) weakens to non-significance when these are excluded; excess rejection of EOG-quiet segments does not increase with contamination.

**Figure S5:**
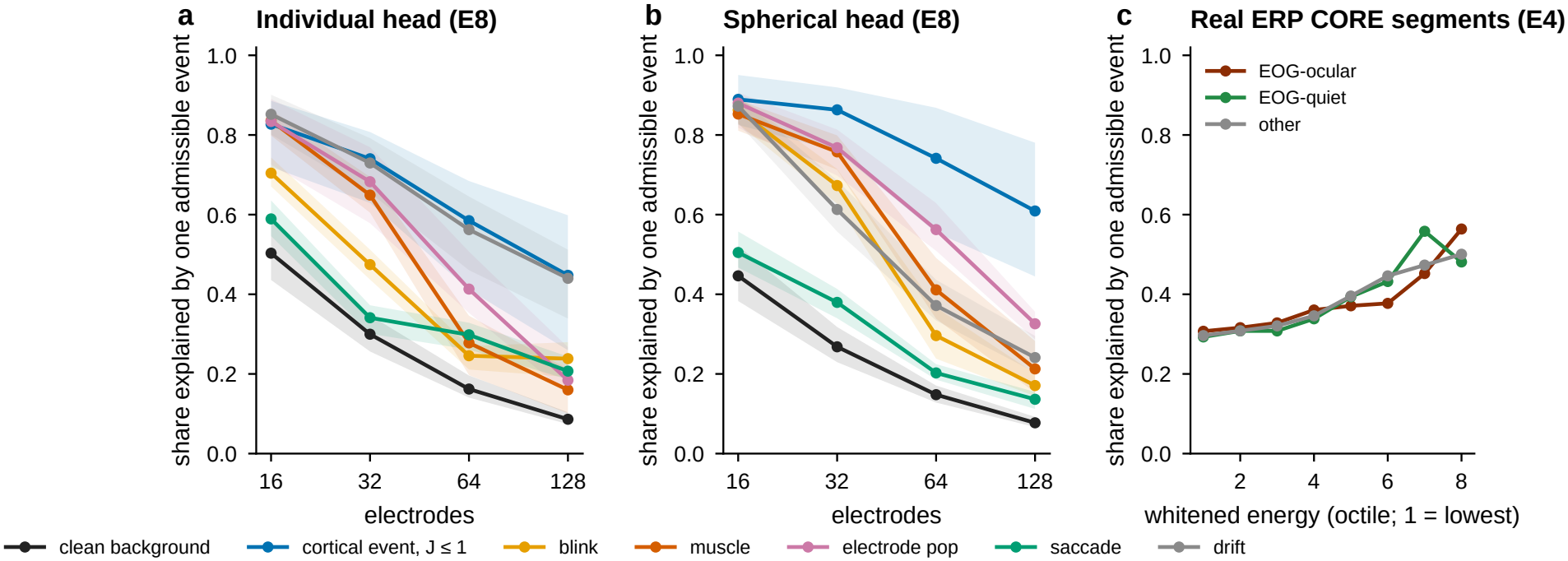
The geometry of admissibility (Section S2.1). Share of a sample’s whitened energy explained by the best single admissible event (median and interquartile range), for clean background, admissible cortical events (*J* ≤ 1) and five artifact types, against the number of electrodes, analysed with the generating head, for the individual MRI head (a) and the spherical head (b) (E8). (c) The same quantity in real ERP CORE segments, by octile of whitened energy (1 = lowest), for EOG-ocular (red), EOG-quiet (green) and other segments (grey) (E4); colours in (c) do not correspond to those in (a, b).

**Figure S6:**
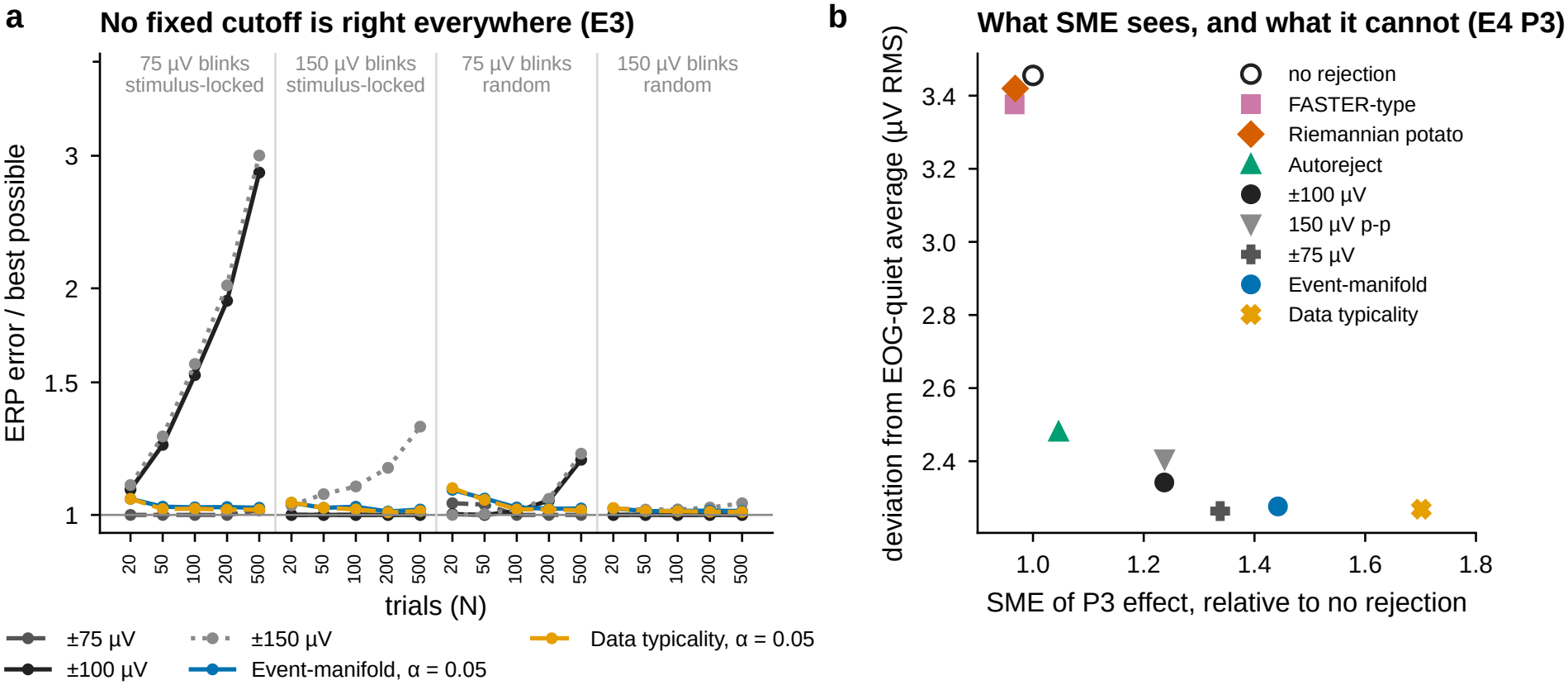
Loss-based cutoffs (Section S2.2). (a) Error of the averaged ERP relative to the best of all rules and thresholds (E3; individual head, template analysis), across blink amplitude, timing and number of trials. Lines join regimes within each panel facet only. (b) ERP CORE P3, uncorrected recordings: SME of the P3 effect at Pz relative to no rejection (mean over the participants with at least two retained trials per condition, 35–40 of 40 depending on the rule), against the deviation of the average from the EOG-quiet reference average (RMS over channels and time; mean over the 17 participants with at least five EOG-quiet epochs per condition); open circle, no rejection.

## Notes

### Competing Interest Statement

The authors have declared no competing interest.

